# Catl-GLM: A Constraint-Aware Transfer Learning Framework for Compositional Data under Generalized Linear Models with Applications to Microbiome Studies

**DOI:** 10.64898/2026.12.08.772259

**Authors:** Peiyao Wang, Yanan Zhao, Weixi Chen, Yeji Kim, Ann Marie Schmidt, Huilin Li, Jiyuan Hu

**Affiliations:** Department of Mathematics & Statistics, University of North Florida, Jacksonville, FL, United States; Division of Biostatistics, Department of Population Health, NYU Grossman School of Medicine, New York, NY, United States; Department of Biomedical Systems Informatics, Yonsei University College of Medicine, Seoul, Republic of Korea; Department of Medicine, NYU Grossman School of Medicine, New York, NY, United States

**Keywords:** Transfer learning, Compositional data, Microbiome, Generalized Linear model

## Abstract

**Background:** Recent microbiome studies increasingly focus on disease subtypes, rare diseases, and underrepresented populations, where limited sample sizes hinder reliable prediction and inference. Growing public microbiome datasets provide opportunities to borrow information, but substantial between-study heterogeneity requires methods that can leverage informative external data while avoiding negative transfer.

**Methods:** We developed Catl-GLM, a constraint-aware transfer learning framework under generalized linear models for compositional data. Catl-GLM incorporates a zero-sum constraint for compositional covariates, adaptively borrows information from relevant external datasets, and accounts for between-study heterogeneity. A data-driven source detection procedure identifies transferable datasets and mitigates negative transfer. Confidence intervals are constructed to support statistical inference.

**Results:** Simulations demonstrated improved estimation, inference, and prediction compared with competing methods, while source detection effectively mitigated negative transfer from heterogeneous or invalid sources. Applications to the American Gut Project and Environmental Determinants of Diabetes in the Young (TEDDY) Study showed improved BMI prediction in an underrepresented Asian population and improved prediction of glutamic acid decarboxylase autoantibody (GADA) onset, respectively.

**Conclusions:** Catl-GLM provides an interpretable framework for prediction and inference in compositional microbiome studies by integrating information across heterogeneous datasets while respecting structural constraints. An R package, *CatlGLM*, implementing the proposed methods is available at https://github.com/peiyao2017/Catl-GLM.

## 1 Background

The human microbiome plays a fundamental role in human health and disease, influencing a wide range of physiological processes including metabolism, immunity, and host–microbe interactions [1, 2]. Advances in high-throughput sequencing technologies have led to an unprecedented expansion of microbiome data, with large-scale studies such as the Integrative Human Microbiome Project [3] and the Environmental Determinants of Diabetes in the Young (TEDDY) study generating extensive microbial profiles across diverse populations and disease contexts[4]. These data have enabled microbiome-based predictive modeling, where microbial relative abundances are used to predict disease risk, progression, and clinical outcomes [5, 6]. Such models hold substantial promise for improving disease diagnosis, risk stratification, and the identification of microbial biomarkers that may inform targeted therapeutic interventions and personalized medicine [7, 8, 9].

As microbiome and multi-omics research increasingly moves toward precision medicine [10], there is growing interest in understanding disease heterogeneity across disease subtypes and diverse populations [11]. In particular, identifying population-specific microbial signatures and disease mechanisms in underrepresented populations has become an important goal in microbiome research. [12, 13] However, studies involving minority populations, rare diseases, or disease subtypes are often data-disadvantaged due to limited sample sizes, leading to reduced statistical power, unstable estimation, and challenges in reliable prediction and inference [14, 15, 5, 16, 17]. These limitations substantially hinder the development of robust and generalizable microbiome-based predictive models.

At the same time, the increasing availability of public microbiome sequencing datasets provides an important opportunity to address these limitations through integrative analysis[18]. Although microbial communities differ across populations and environments, related studies may still share biologically meaningful microbial patterns and disease-associated signals [19]. Consequently, external datasets can potentially be leveraged to improve prediction and inference in target populations with limited sample sizes. However, substantial heterogeneity and distributional shifts often exist across studies due to differences in population characteristics, environmental exposures, sequencing platforms, and study designs [18]. Naively pooling datasets may therefore introduce bias and lead to negative transfer, where borrowing information from incompatible datasets degrades model performance. These challenges emphasize the necessity of transfer learning methods that can adaptively identify and leverage informative external datasets while accounting for cross-study heterogeneity. [20, 17] Recent theoretical advances in transfer learning under generalized linear models have demonstrated strong statistical guarantees and robustness to certain forms of data heterogeneity[20, 21, 22]. However, these methods are primarily developed for settings with unstructured covariates and do not account for the unique characteristics of microbiome data. A defining feature of microbiome data is compositionality: microbial abundances are relative and constrained to sum to one, inducing strong dependencies among taxa. Ignoring this structure can lead to biased estimation and spurious associations[6, 23, 24].

On the other hand, existing transfer learning approaches in microbiome research have largely relied on machine learning and deep neural network models[25, 26, 27, 28, 29]. While these methods can capture complex nonlinear relationships, they often operate as black boxes and lack interpretability, making it difficult to understand the contribution of individual microbial features to model predictions. In microbiome studies, interpretability is essential because identifying significant microbial taxa and clarifying their biological and clinical relevance are critical for understanding disease mechanisms, characterizing disease subtypes, and advancing precision medicine. The lack of explainability therefore poses a substantial barrier to clinical translation and biological discovery[30, 31].

To date, no existing framework simultaneously addresses the key challenges of microbiome-based prediction by (i) accounting for the compositional structure of microbial data, (ii) adaptively leveraging heterogeneous external datasets through transfer learning, (iii) selecting informative microbial taxa, and (iv) providing interpretable statistical inference on microbial effects. Addressing these challenges requires methodological development that integrates statistical rigor with the biological structure of microbiome data.

In this work, we propose a novel **c**onstraint-**a**ware **t**ransfer **l**earning framework for compositional data under **g**eneralized **l**inear **m**odels (Catl-GLM) to bridge this critical gap. Specifically, Catl-GLM adopts a two-step transfer learning strategy: an initial estimator is obtained by pooling target and selected source datasets, followed by a debiasing step using target data to correct for distributional discrepancies[20]. To account for compositionality, we impose a zero-sum constraint on regression coefficients, ensuring invariance to scaling and subcomposition consistency[6]. To mitigate negative transfer from heterogeneous sources and identify transferable sources, we develop a data-driven transferable source detection procedure that identifies informative source datasets based on their predictive utility on the target data, extending previous approaches in which source selection thresholds were determined subjectively. We further develop an inference framework for microbial effects. By leveraging source data, the proposed method constructs confidence intervals with nominal coverage, enabling valid statistical inference alongside improved predictive performance.

The proposed approach provides an interpretable and statistically principled solution for integrative microbiome analysis. By borrowing strength from external datasets while explicitly accounting for compositional constraints and cross-study heterogeneity, our method improves estimation accuracy, predictive performance and statistical inference. Importantly, the interpretability of the model facilitates biological insight into microbial contributions to disease, making it particularly valuable for applications in clinical and epidemiological studies[32]. This framework is especially well suited for settings with limited target sample sizes, such as studies of underrepresented populations, rare diseases, and disease subtypes, where leveraging external data can substantially enhance statistical efficiency and scientific discovery.

## 2 Method

### 2.1 Workflow of the constraint-aware transfer learning method under the generalized linear framework

The workflow of Catl-GLM for compositional data is illustrated in Figure 1 and consists of three main steps. First, data harmonization is performed, including missing value imputation and feature alignment to ensure consistency of features across datasets (Figure 1 A). Second, the transferability of each source dataset is evaluated (Figure 1 B). The target data are partitioned into training and test sets, and each source dataset is combined with the target training data to obtain a corresponding estimate. The predictive performance of each estimate is then evaluated on the target test data using a loss function, and source datasets with loss below a data-driven threshold are selected as informative sources. Third, a two-step transfer learning procedure is applied (Figure 1 C). In the transfer step, the selected source datasets are integrated with the target data to obtain an initial estimate. In the debiasing step, only the target data are used to refine this estimate, yielding the final estimate. In both steps, *L*_1_ penalty is used for variable selection. The resulting model supports both accurate prediction and statistical inference, enabling the identification of microbial taxa associated with the outcome of interest through effect estimation and confidence interval construction.

**Figure 1:**
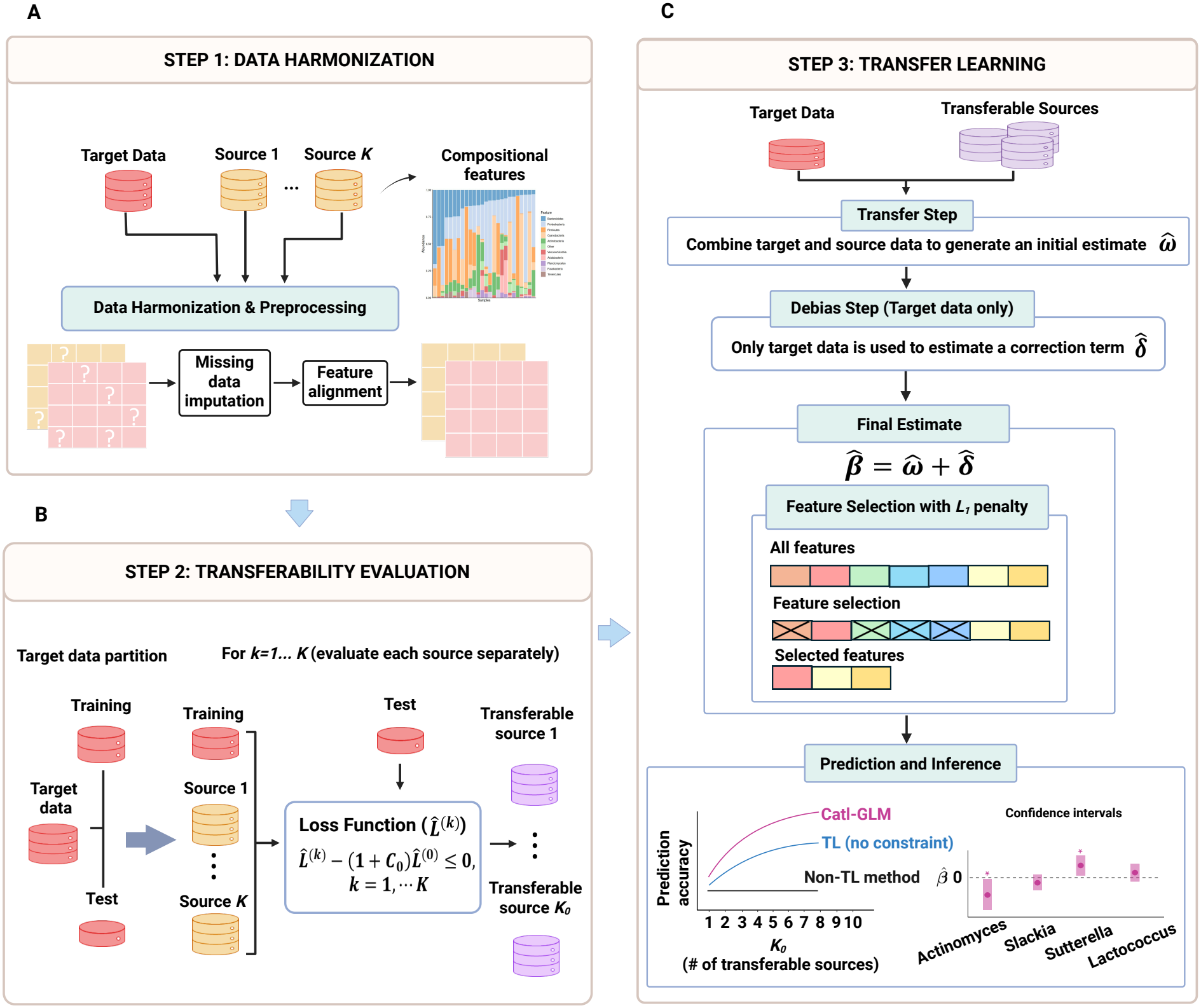
Workflow of the novel constraint-aware transfer learning method under the generalized linear framework (Catl-GLM). (A) Data harmonization is performed for target and source datasets. (B) Transferability evaluation. The target data is split into training and test sets, and each source dataset is combined with the target training data to obtain corresponding estimates. Each estimate is then evaluated on the target test data using a loss function, and source datasets with loss below a data-driven threshold are selected as informative sources. (C) Transfer learning and inference. Selected source datasets are integrated with the target data to obtain an initial estimate, which is then refined using only the target data. The resulting model improves prediction and supports statistical inference.

#### 2.1.1 Data harmonization

Data harmonization was performed to ensure comparability across target and source datasets. First, within each dataset, low-quality samples were removed, including those with excessive missing values, extremely low sequencing depth, or potential outliers. Features with excessive missingness, near-zero variance, or low prevalence across samples were also excluded.

Missing values within each dataset, including both compositional features and non-compositional covariates, were subsequently imputed. In practice, Random Forest [33] can be used, where a feature-specific model is fitted for each variable with missing values using the remaining observed variables as predictors. This approach accommodates nonlinear relationships, handles both continuous and categorical features, and avoids strong distributional assumptions.

Feature alignment was then performed to ensure that source and target datasets were represented in a common feature space prior to transfer learning. All features were first transformed to comparable scales, and microbiome features were harmonized to a common taxonomic level. For features not observed in all datasets, feature construction was performed to harmonize the feature space. Following the latent-variable feature reconstruction framework proposed for transfer learning in [34], each feature that is not observed in all datasets is treated as a latent variable. For variables subject to support constraints, appropriate transformations were applied before imputation and feature construction. For example, strictly positive variables may be transformed to the log scale, with imputation and reconstruction performed on the transformed scale before converting the reconstructed values back to the original scale. For compositional features, zero counts or zero relative abundances were first replaced by a small positive constant (e.g., 10^−6^). The compositions were then renormalized to satisfy the unit-sum constraint and transformed to the log-relative abundance scale, on which imputation and feature construction were performed. After reconstruction, the features were transformed back to the relative abundance scale and renormalized to obtain valid compositions. The resulting compositions were finally transformed to log-relative abundances and used in downstream analyses.

### 2.2 Generalized linear model for compositional data

We consider a prediction problem with outcome *y*_*i*_ and a *p*-dimensional vector of microbiome features ***x***_*i*_ = (*x*_*i*1_, … , *x*_*ip*_), *i* = 1 …*n. y*_*i*_ may be continuous or binary. The predictors ***x***_*i*_ represent log-transformed relative abundances of microbial taxa derived from compositional data with unit sum. In practice, ***x***_*i*_ may include non-compositional covariates to adjust for potential confounders. Our estimation and inference framework naturally accommodates these covariates and yields unconstrained effect estimates for their corresponding regression coefficients.

To account for the compositional structure, we transform the design matrix as

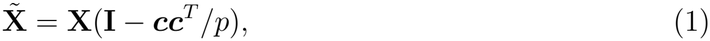

where ***c*** = (1, … , 1)^*T*^. Notice that for non-compositional covariates, the corresponding elements in vector ***c*** are zero. The transformation centers each sample by subtracting the mean log-relative abundance across taxa, thereby removing the common scale component and retaining only relative differences among taxa. In the remainder of the paper, all models and estimators are defined based on the transformed design matrix 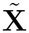 , and we omit explicit reference to the transformation for notational simplicity.

Let 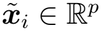 denote the *i*-th row of the transformed design matrix. We model the relationship between the outcome and microbiome composition using a generalized linear model (GLM):

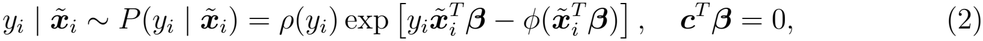

where ***β*** ∈ ℝ^*p*^ is the regression coefficient vector. For non-compositional features, we set the corresponding elements in ***c*** to zero to obtain the unconstrained effect estimates. This formulation accommodates both continuous and binary outcomes, corresponding to linear and logistic regression models, respectively. For linear regression, *ϕ*(*u*) = *u*^2^*/*2, corresponding to the Gaussian likelihood, whereas for logistic regression, *ϕ*(*u*) = log(1 + *e*^*u*^), corresponding to the Bernoulli likelihood. In the linear regression case, a dispersion parameter *σ* is typically included; however, since *σ* can be estimated separately from ***β***, it is omitted here for simplicity. The full development of the model is provided in Section 1 of Supplementary Material.

In high-dimensional settings, we assume that ***β*** is sparse, meaning that only a subset of taxa contributes to the outcome. We estimate ***β*** by minimizing the penalized log-likelihood under the zero-sum constraint:

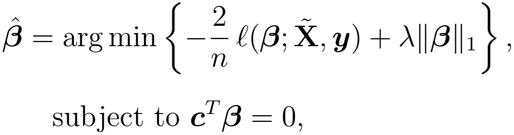

where

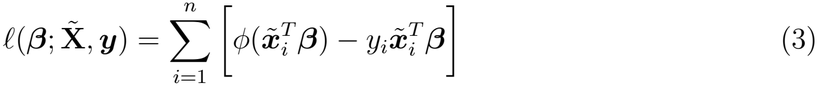

denotes the log-likelihood induced by the GLM in (2). This formulation enables simultaneous estimation and feature selection while respecting the compositional structure of microbiome data.

### 2.3 Two-step constrained transfer learning for compositional data with feature selection

We consider a multi-source transfer learning setting with one target dataset (**X**^(0)^, ***y***^(0)^) and *K* source datasets 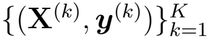. For each dataset *k* = 0, 1, … , *K*, the matrix 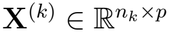 contains log-transformed relative abundances, and 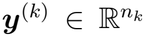 denotes the corresponding outcomes. Let 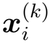 and 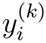 denote the *i*-th observation in dataset *k*.

Following equation (1), we work with the transformed design matrices 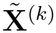. We assume that each dataset follows the GLM defined in (2), with dataset-specific regression coefficients ***β***^(*k*)^. Let ***β*** = ***β***^(0)^ denote the target parameter of interest.

The goal is to improve estimation of ***β*** by borrowing information from relevant source datasets. Intuitively, a source dataset is useful if its underlying parameter ***β***^(*k*)^ is close to ***β***. Let *A* ⊆ *{*1 …*K}* denote the set of transferable sources, define the *k*th contrast ***δ***^(*k*)^ = ***β*** − ***β***^(*k*)^. Given some *A* ⊆ *{*1 …*K}*, we denote the transferring level of *A* as *h* = max_*k*∈*A*_*{*||***δ***^(*k*)^||_1_*}. h* shall be reasonably small to guarantee that transferring sources in *A* is beneficial. Let *N* = ∑_*k*∈*{*0*}*∪*A*_ *n*_*k*_ denote the total sample size of target and source.

When *A* is known, we propose a two-step constrained transfer learning procedure. The first step aggregates information across datasets to obtain an initial estimate, while the second step refines this estimate using target data only.

In the transferring step, we compute a pooled estimator by solving

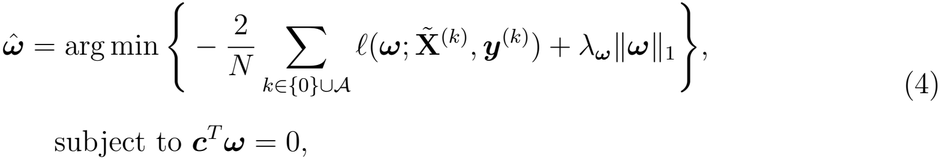

where ℓ(·) denotes the log-likelihood defined in (3).

In the debias step, we refine the pooled estimator using target data only:

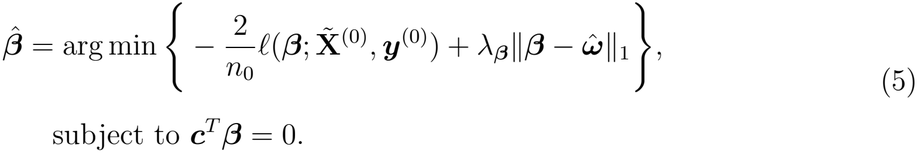

This two-step procedure leverages shared structure across datasets while correcting for potential heterogeneity between source and target populations. The optimization problems in (4) and (5) are solved using a generalized accelerated proximal gradient algorithm. The detailed implementation is summarized in Algorithm 1, with further computational details provided in Section 1 of Supplementary Material.

#### Algorithm 1

kCatl-GLM: Constraint-aware transfer learning under the generalized linear model framework when *A* is known

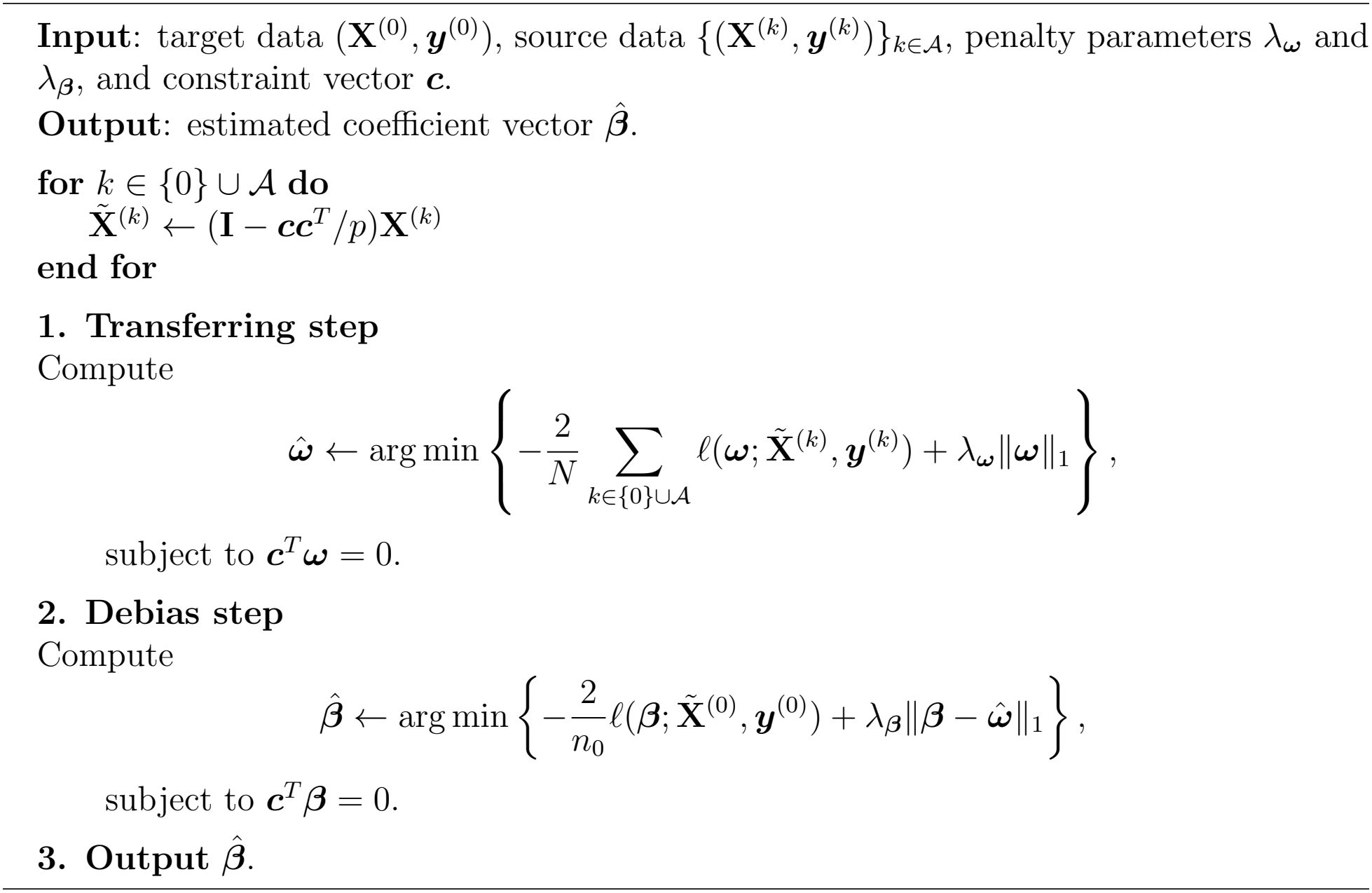

### 2.4 Transferable source detection

In practice, the set of transferable sources *A* is unknown. We therefore estimate a subset 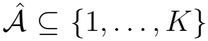 such that the corresponding source datasets 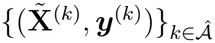 improve the approximation of the target parameter ***β*** compared to using target data alone [20]. The kCatl-GLM procedure is then applied to the combined data 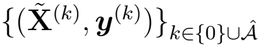 to obtain the final estimate 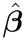. To evaluate the usefulness of each source dataset, we adopt a three-fold cross-validation strategy based on the target data. Specifically, we partition the target dataset into three disjoint folds: 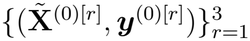. In practice, the number of folds used for cross-validation can be chosen flexibly and is not restricted to three. For each fold *r*, we use the remaining two folds as training data. For each source *k* = 1, … , *K*, we combine the source data 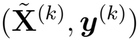 with the training folds of the target data and apply the transferring step in kCatl-GLM to obtain an estimator 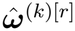. As a baseline, we also compute 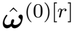 by fitting the constrained-GLM using only the two training folds of the target data [6, 23]. For a given coefficient vector ***β***, the loss on the *r*-th validation fold is defined as the scaled negative log-likelihood:

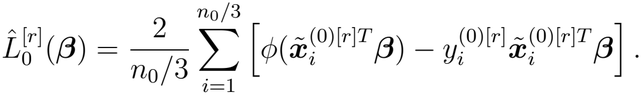

We then compute the average validation loss for each source: 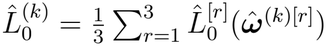, and similarly for the target-only estimator: 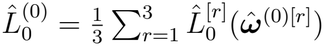

To determine an appropriate tolerance level for source inclusion, we construct a data-driven threshold *C*_0_ [35]. For any vector ***β***, we define the empirical Fisher information matrix based on the target data evaluated at ***β*** as

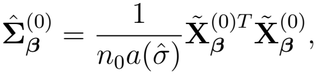

where

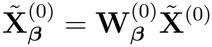

and

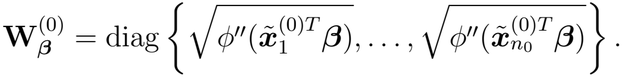

In linear regression, 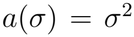 and 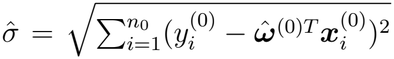, where 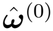 is obtained by constrained-Lasso [6] on full target data. In logistic regression, *a*(*σ*) = 1. For each fold *r*, we measure the discrepancy between the source-assisted estimator and the target-only estimator by

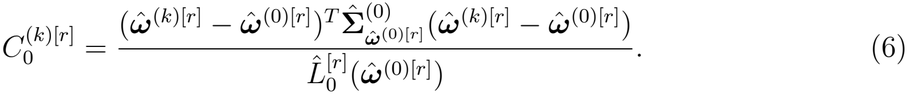

We then average across folds,

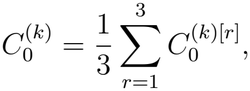

and define

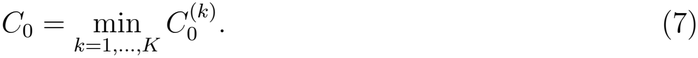

The quantity in (6) can be viewed as a Fisher-information-weighted distance between the source-assisted estimator and the target-only estimator. Sources producing estimators that are close to the target estimator therefore yield smaller values of 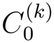. The normalization by the target validation loss makes the discrepancy scale-free and comparable across datasets. We select transferable sources by comparing their validation loss to that of the target-only model. Specifically, a source *k* is included in 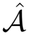 if

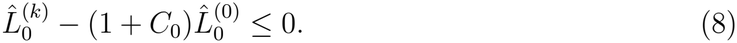

Based on this procedure, we obtain the estimated transferable set 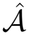, which is then used in the kCatl-GLM algorithm to compute the final estimator 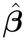. The full procedure is summarized in Algorithm 2.

#### Algorithm 2

Catl-GLM: Constraint-aware transfer learning under the generalized linear model framework with transferable source detection

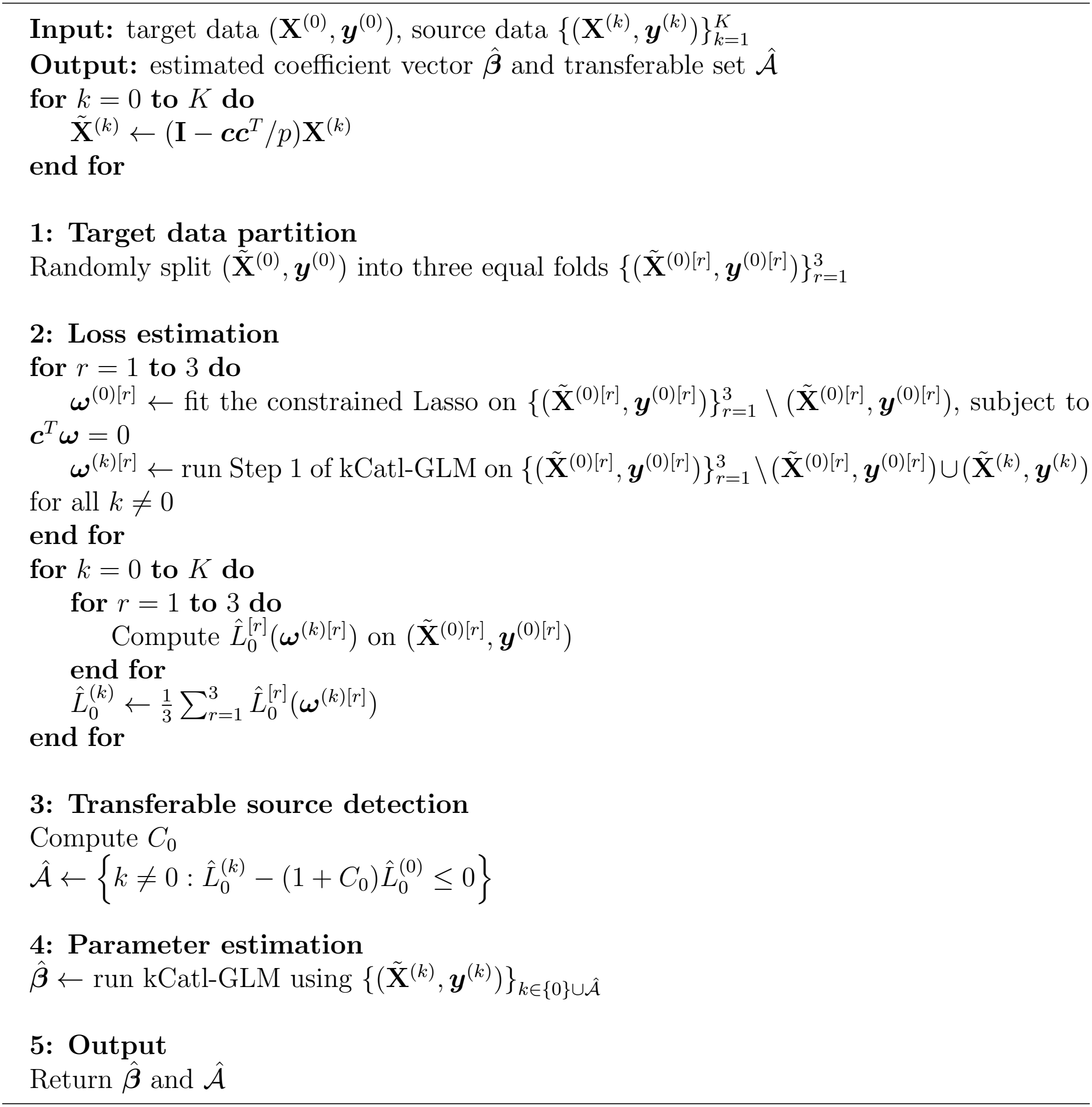

### 2.5 Construction of confidence intervals

In previous sections, we obtained a point estimator 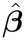 using the proposed transfer learning procedure. We now construct asymptotic confidence intervals (CIs) for each component of ***β***. Our approach is based on modifications of existing methods [20, 36]. Specifically, we construct a debiased estimator using target data:

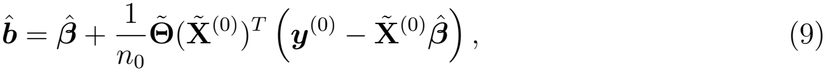

where 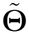 is an estimate of the inverse Fisher information matrix under the compositional constraint, constructed via a nodewise regression procedure [20, 36]. For clarity, we defer the detailed construction of 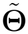 in Section 2 of the Supplementary Material.

Based on the debiased estimator 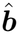, confidence intervals are constructed as

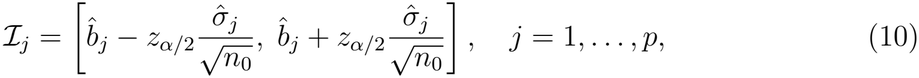

where *z*_*α/*2_ is the standard normal quantile and 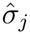 is an estimate of the standard error. The full procedure for estimating 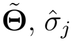, and constructing confidence intervals is summarized in Algorithm 3, with additional details provided in the Section 2 in Supplementary Material.

#### Algorithm 3

Confidence interval construction via nodewise regression

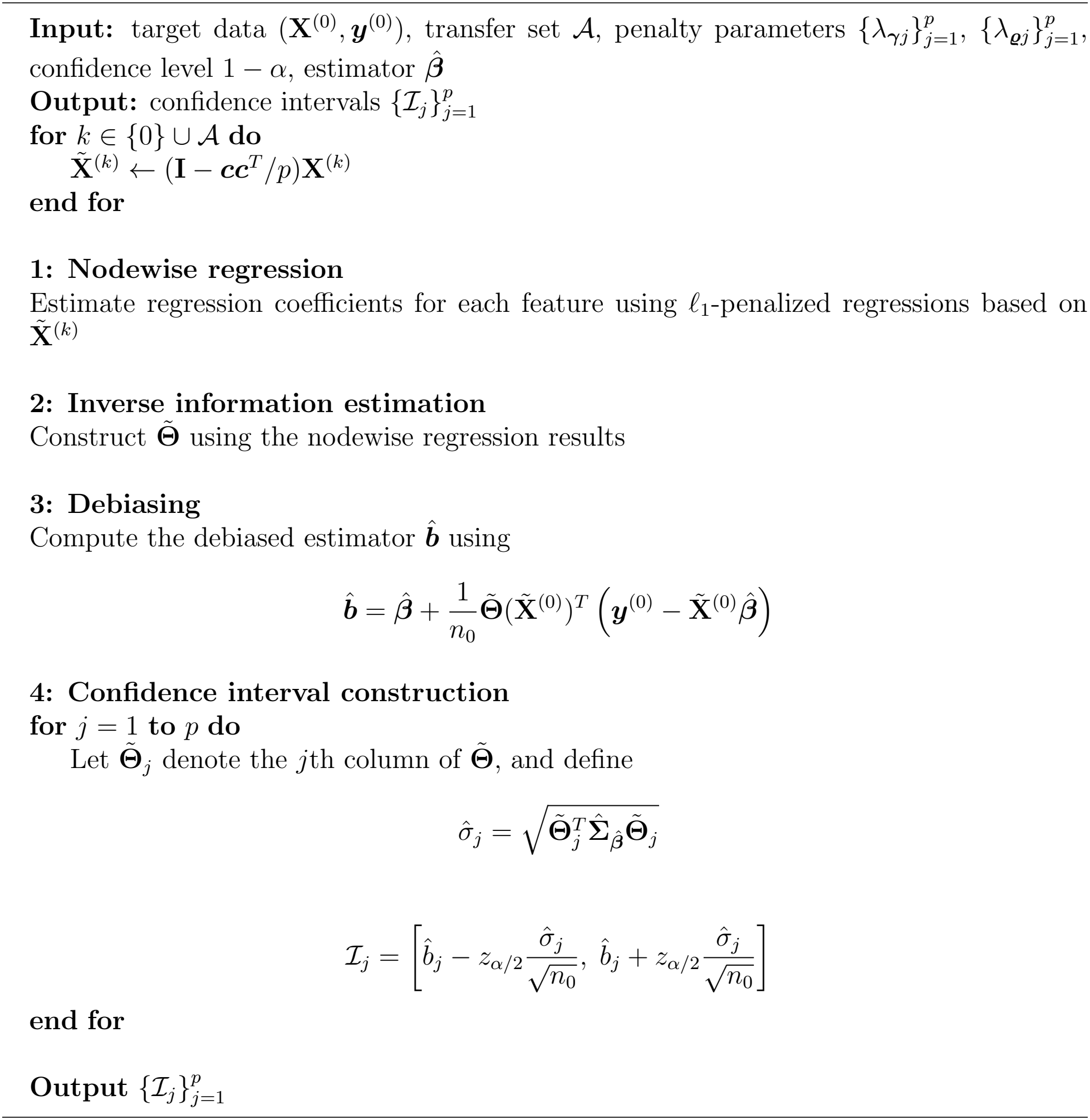

## 3 Results

In this section, we present simulation studies and real-data analyses based on two landmark microbiome datasets: the American Gut Project (AGP) [37] and The Environmental Determinants of Diabetes in the Young (TEDDY) Study [4]. The simulation studies consider two settings: (i) transferable source datasets are known a priori, and (ii) transferable source datasets are unknown and must be identified from the available source datasets. We then apply the proposed methods to the AGP and TEDDY datasets to evaluate their performance in practical microbiome applications.

### 3.1 Simulation Results

We conducted extensive simulation studies to evaluate both the statistical inference and predictive performance of the proposed method Catl-GLM. We compared Catl-GLM with several classes of competing methods: (i) transfer learning methods, including *A*-Trans-GLM (which assumes all source datasets *A* are transferrable) and Trans-GLM (when transferable datasets *A* is unknown)[20]; (ii) compositional-data based GLM methods, including Constrained Lasso for the linear model [6] and log-contrast GLM for the binomial model [23](collectively referred to as Constrained-GLM); and iii) the classic Lasso (referred to as Naive Lasso) [38].

We considered two simulation scenarios. In Scenario 1, we evaluated performance when the set of transferable source datasets *A* is **k**nown; in this case, we denote our proposed method as kCatl-GLM. In Scenario 2, we considered a more realistic setting in which *A* is unknown and may include non-transferable sources with heterogeneous data structures relative to the target data. Across all simulations, we set the number of microbiome taxa to *p* = 200, the target sample size to *n*_0_ = 100, and the source sample sizes to *n*_*k*_ = 100 for *k* = 1, …, *K*, with the maximum number of source datasets *K* = 10, representing a high-dimensional regime. An independent test set of 100 target samples was generated to evaluate predictive performance. The simulation setup follows prior studies [6, 20]. A detailed description of competing method is available in Section 3 in Supplementary Material.

#### 3.1.1 Transfer learning with known transferable sources (Scenario 1): simulation setup

##### Compostional covariate generation

To generate compositional covariates, we first simulated an *n*_*k*_ *× p* count matrix **W**^(*k*)^ for each target and source dataset. Each row 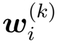 was independently generated from a log-normal distribution: 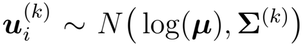, and 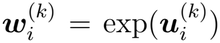, for *i* = 1 …*n*_*k*_. For the target dataset, the covariance matrix **Σ**^(0)^ was specified as *σ*_*ij*_ = *ρ*^|*i*−*j*|^ with *ρ* = 0.5 to reflect different levels of correlation among taxa. For source datasets, we set **Σ**^(*k*)^ = **Σ**^(0)^ + ***ϵϵ***^*T*^ , where ***ϵ*** ∼ *N* (**0**, 0.3 *×* **I**) introduces heterogeneity across studies. The mean vector ***µ*** was specified such that *µ*_*j*_ = *p/*2 for *j* = 1 …*p/*10 (abundant taxa) and *µ*_*j*_ = 2 otherwise (rare taxa) to reflect empirical microbiome data characteristics[6]. Compositional covariates **X**^(*k*)^ were obtained via the log-ratio transformation 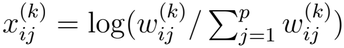, where *i* = 1 …*n*_*k*_, *j* = 1 …*p, k* ∈ *{*0*}* ∪ *A*.

##### Effective taxa generation

For the target dataset, we assumed *s* = *p/*10 true signals. To enforce the zero-sum constraint, nonzero regression coefficients were constructed as ***b*** = (***a***, −***a***)^*T*^ , where ***a*** is a vector of length *s/*2. The elements of ***a*** were generated from Uniform(0, 3) in the linear case and Uniform(0.4, 0.5) in the binomial case. The entries of ***b*** were then randomly assigned to *s* taxa, with half selected from abundant taxa and half from rare taxa; the remaining coefficients were set to zero to form the target effect vector ***β***^(0)^.

Source effects were generated as 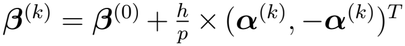, where ***α***^(*k*)^ contains sparse perturbations: *p/*10 elements were randomly selected to take values *±*1 with equal probability, while the remaining elements were set to 0. We set the transfer-level parameter *h* = 40 for the linear model and *h* = 10 for the binomial model to control the degree of heterogeneity while ensuring that all source datasets remain transferable.

##### Outcome generation

Outcomes were generated under the following GLM formulations. For the linear model, The outcome variables 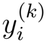 were generated such that 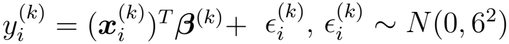. For the binomial model, 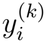 were generated from a Bernoulli distribution with probability 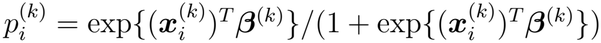.

##### Evaluation metrics

We evaluated estimation accuracy using the *L*_2_ error of the regression coefficients and assessed inference via the empirical coverage probability and the CI length of 95% confidence intervals. Predictive performance was measured using root mean squared prediction errors (RMSE), the square root of the mean squared prediction error, for continuous outcomes and area under the Receiver Operating Characteristic curve (AUC) for binary outcomes.

#### 3.1.2 Transfer learning substantially improves statistical inference and prediction

Simulation results for both linear and binomial settings with known transferable sources *A* are presented in Figure 2. The two transfer learning(TL) methods, kCatl-GLM and *A*-Trans-GLM, consistently outperform non-TL methods (Constrained-GLM and Naive Lasso) across *K* = 1, …, 10 transferable source datasets. Estimation error decreases as the number of informative source datasets increases, demonstrating the benefit of leveraging external data. Importantly, by incorporating the compositional constraint, kCatl-GLM achieves substantially lower *L*_2_ estimation error than *A*-Trans-GLM (Figure 2 A-B). These results highlight that jointly leveraging transferable information and enforcing structural constraints leads to improved estimation accuracy.

**Figure 2:**
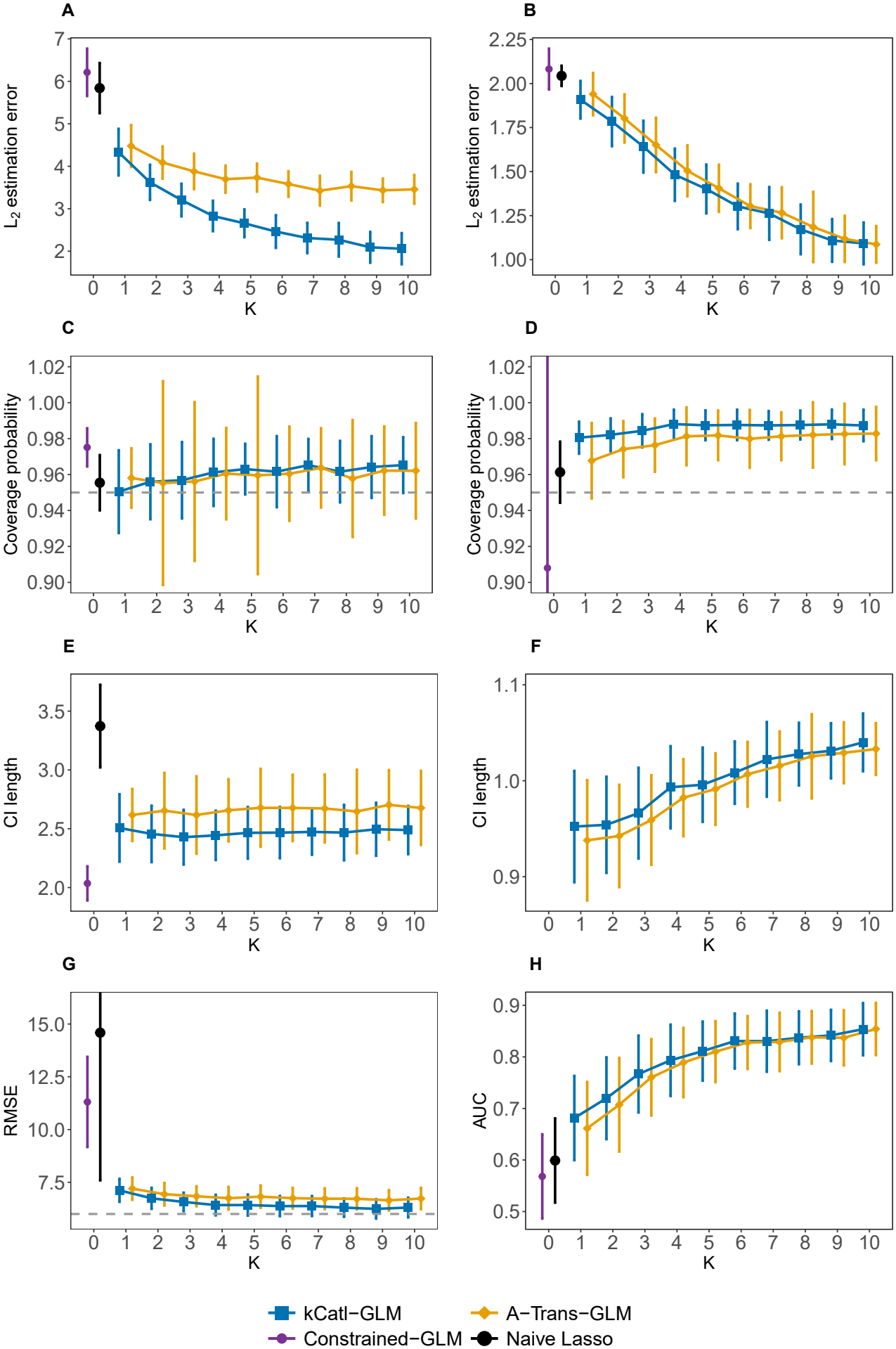
Scenario 1. Performance comparison of kCatl-GLM, *A* -Trans-GLM, Constrained-GLM, and Naive Lasso when the set of transferable sources *A* is known. Left panels correspond to the linear model and right panels correspond to the binomial model. Error bars denote standard deviation. Panels C–G use truncated y-axes; values for Constrained-GLM and Naive Lasso falling outside the displayed range are omitted from the plots but are reported numerically. (A–B) *L*_2_ estimation error. (C–D) Coverage probability of 95% confidence intervals (dashed line: nominal level 0.95); Constrained-GLM: 0.91 *±* 0.13 (binomial). (E–F) Length of 95% confidence intervals; Constrained-GLM: 1.83 *±* 0.14 (binomial); Naive Lasso: 1.26 *±* 0.31 (binomial). (G)Root Mean squared error (RMSE); dashed line: residual standard deviation; Naive Lasso: 14.59 *±* 7.00. (H) Area under the ROC curve (AUC).

Figure 2 (C-F) summarizes the empirical coverage probabilities and confidence interval (CI) length for the 95% CIs. All methods, except Constrained-GLM in the binomial setting, achieve coverage close to the nominal level. The undercoverage observed for Constrained-GLM in the binomial setting is likely attribute to limited sample size, as relies solely on the target dataset. In the binomial setting, both TL methods exhibit slight overcoverage (0.99 *±* 0.12 for kCatl-GLM and 0.98 *±* 0.14 for *A*-Trans-GLM), likely reflecting increased estimation uncertainty due to heterogeneity across source datasets. In the linear setting, the CI lengths of kCatl-GLM and *A*-Trans-GLM remain stable across different numbers of source datasets, and both methods yield shorter CIs than the Naive Lasso, indicating improved estimation precision through transfer learning. Moreover, by enforcing the zero-sum constraint, kCatl-GLM produces shorter CIs than *A*-Trans-GLM. In the binomial setting, CI lengths of both TL methods increase as more source datasets are incorporated, but remain shorter than those of Naive Lasso (1.26 *±* 0.31). The pattern is consistent with previous study [20], suggesting that heterogeneity across sources may inflate the variance of the debiased estimator, partially offsetting gains from increased sample size. The confidence intervals constructed by Constrained-GLM performed well in the linear setting, achieving coverage probabilities close to the nominal level while maintaining the shortest interval lengths. However, in the binomial setting, Constrained-GLM exhibited undercoverage (0.91 *±* 0.13) together with inflated interval lengths (1.83 *±* 0.14). This behavior likely reflects the limited sample size in the binomial setting, which may lead to unstable parameter estimation and consequently less reliable inference for Constrained-GLM.

Prediction performance is also substantially improved by transfer learning (Figure 2 G-H) in both linear and binomial settings. In the linear model, kCatl-GLM and *A*-Trans-GLM achieve markedly lower RMSE than non-TL methods, with RMSE decreasing as additional source datasets are incorporated. For all *K >* 0, kCatl-GLM consistently attains lower RMSE than *A*-Trans-GLM. As the number of source datasets increases, the RMSE of kCatl-GLM approaches the irreducible error level (indicated by the dashed line), corresponding to the standard deviation of the noise term *ϵ*. In the binomial setting, both TL methods achieve increasing area under the ROC curve (AUC) as more source data are incorporated, with kCatl-GLM consistently outperforming *A*-Trans-GLM due to the imposed compositional constraint.

Overall, kCatl-GLM demonstrates clear and consistent advantages across all evaluation metrics. It achieves the lowest estimation errors, maintains near-nominal coverage with efficient confidence intervals, and achieves superior predictive performance in both linear and binomial settings.

#### 3.1.3 Transfer learning with unknown transferable sources (Scenario 2): simulation setup

In Scenario 2, we considered the setting where the set of transferable sources is unknown. We fixed the total number of source datasets at *K* = 10 and partitioned them into two groups: *A* (transferable sources) and *A*^*C*^ (non-transferable sources). The compositional covariates **X**^(*k*)^ were generated in the same manner as in Scenario 1; the key distinction lay in the construction of the regression coefficients. Sources in *A* had coefficients similar to the target and were therefore informative for transfer learning, whereas sources in *A*^*C*^ were deliberately constructed to differ substantially and may induce negative transfer. We set *A* = *{*1, …, *K*_0_*}* and vary *K*_0_ from 1 to *K* = 10 to control the proportion of transferable sources. The target effect ***β***^(0)^ remains the same as in Scenario 1. For *k* ∈ *A*, coefficients ***β***^(*k*)^ are generated as in Scenario 1. For *k* ∈ *A*^*C*^ , coefficients were constructed to be well separated from the target while satisfying the constraint. Specifically, we defined the index set 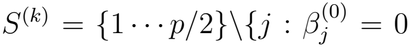 or 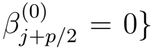 which corresponds to indices where the target coefficients are nonzero. We then generate a vector ***b***^(*k*)^ of length *p/*2 as 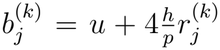 if *j* ∈ *S*^(*k*)^, and 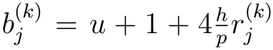 if *j* ∉ *S*^(*k*)^, where 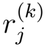 took values *±*1 with equal probability. The scalar effect size *u* is sampled from Uniform(2, 3) for the linear model and Uniform(1.5, 2) for the binomial model. The full coefficient vector was then defined as ***β***^(*k*)^ = (***b***^(*k*)^, −***b***^(*k*)^) to ensure ***c***^*T*^ ***β***^(*k*)^ = 0.

Six methods were assessed in this scenario: (1) kCatl-GLM (oracle), where only transferable sources *{***X**^(*k*)^, ***y***^(*k*)^*}*_*k*∈*A*_ were used in the transfer step; this serves as a benchmark with known transfer sources. (2) Catl-GLM, where transferable set 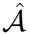 was first estimated and then used in kCatl-GLM, allowing evaluating source identification performance. To reduce computation cost, transferable threshold *C*_0_ = 1.5 for linear models and *C*_0_ = 0.5 for binomial models were used. (3) Pooled-Catl-GLM, where all *K* = 10 source datasets were included in the transfer step, assuming all sources are transferable. (4) Trans-GLM [20], where the transferable set 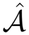 was selected prior to transfer learning. (5) Constrained-GLM [6, 23], and (6) Naive Lasso [38], where 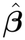 was estimated using only target data.

#### 3.1.4 Negative transfer is mitigated through effective transferable source detection

Simulation results with unknown transferable set *A* are presented in Figure 3. By accurately identifying transferable sources, Catl-GLM closely matches the oracle kCatl-GLM and consistently outperforms both Trans-GLM and non-TL methods (Contrained-GLM and Naive Lasso). As shown in Figure 3 (A–B), Catl-GLM achieves near-oracle *L*_2_ estimation error, indicating accurate identification of transferable sources during the TL stage. In contrast, Pooled-Catl-GLM, which assumes all *K* = 10 sources are transferable, performs poorly when the number of truly transferable sources *K*_0_ is small, highlighting the impact of negative transfer in the absence of transferable source detection.

**Figure 3:**
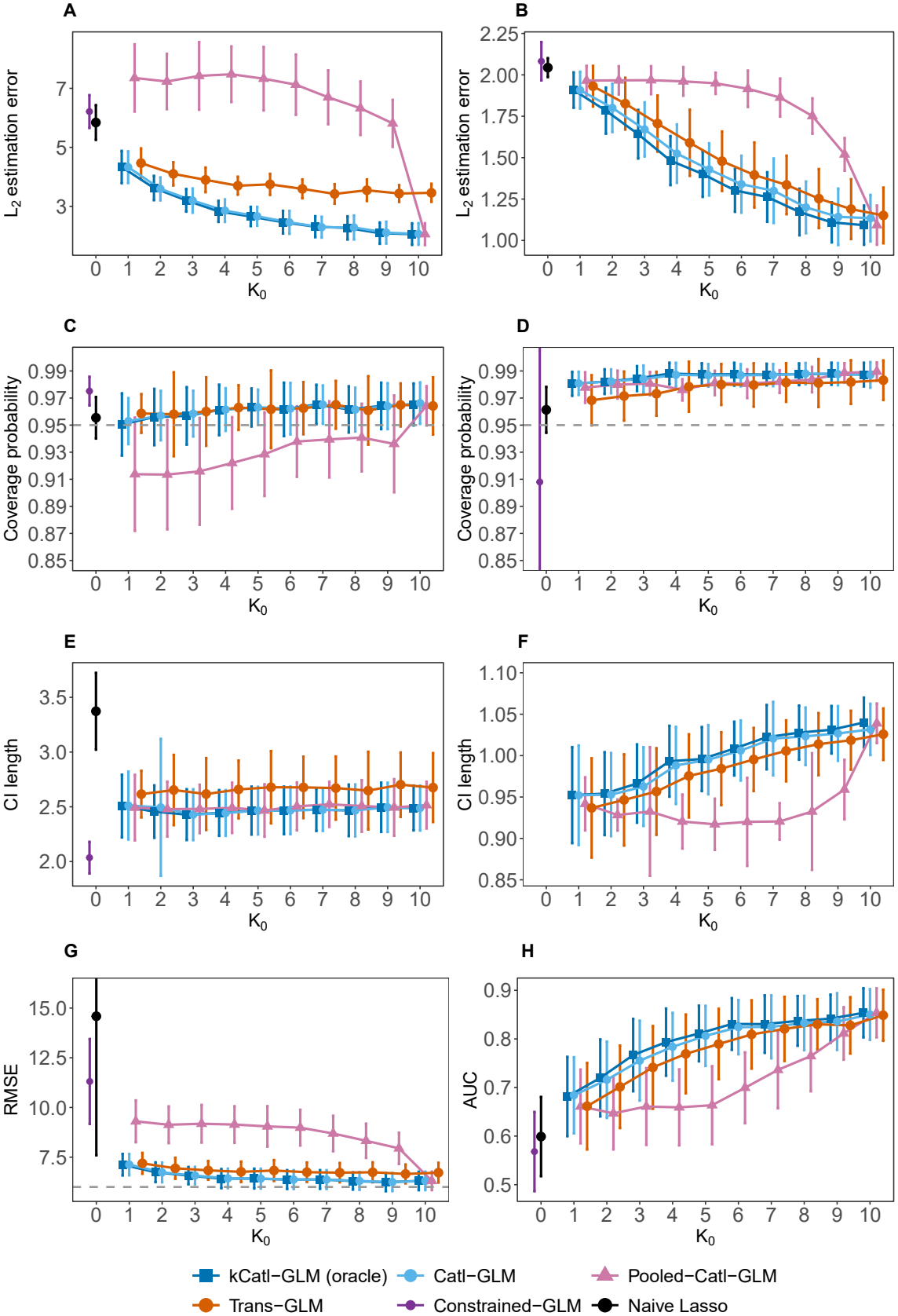
Scenario 2. Performance comparison of kCatl-GLM (oracle), Catl-GLM, Pooled-Catl-GLM, Trans-GLM, Constrained-GLM, and Naive Lasso when the set of transferable sources *A* is unknown. Left panels correspond to the linear model and right panels correspond to the binomial model. Error bars denote standard deviation. Panels C–G use truncated y-axes; values for Constrained-GLM and Naive Lasso falling outside the display range are omitted but reported numerically. (A–B) *L*_2_ estimation error. (C–D) Coverage probability of 95% confidence intervals (dashed line: nominal level 0.95); Constrained-GLM:0.91 *±* 0.13 (binomial). (E–F) Length of 95% confidence intervals; Constrained-GLM: 1.83 *±* 0.14 (binomial); Naive Lasso: 1.26 *±* 0.31 (binomial). (G) Root Mean squared error (RMSE); dashed line: residual standard deviation; Naive Lasso: 14.59 *±* 7.00. (H) Area under the ROC curve (AUC)

Coverage probabilities and CI lengths are summarized in Figure 3 (C–F). Consistent with Scenario 1, both Catl-GLM and Trans-GLM achieve nominal coverage. In the linear model, Catl-GLM yield shorter CIs than Trans-GLM and the Naive Lasso, reflecting improved efficiency from transfer learning and the zero-sum constraint. In the binomial model, both TL methods exhibit slight overcoverage and increasing CI lengths as more transferable sources are incorporated, likely due to heterogeneity across sources. In contrast, Pooled-Catl-GLM suffers from negative transfer and fails to attain nominal coverage in the linear model. In the binomial model, although its average coverage exceeds the nominal level, it exhibits undercoverage for signal microbes when *K*_0_ is small. In Figure 3 (F), Pooled-Catl-GLM tends to underestimate CI length in the presence of non-transferable data. Constrained-GLM again performed well in the linear setting, but suffered from undercoverage and inflated confidence interval lengths in the binomial setting.

Prediction performance (Figure 3 G–H) further supports these findings. Catl-GLM closely tracks the oracle and consistently outperforms all competing methods, with gains increasing as more transferable sources become available. While Pooled-Catl-GLM suffers from negative transfer when *K*_0_ is small, its performance improves as the proportion of transferable sources increases.

Overall, these results show that transfer learning substantially improves performance over target-only approaches when informative sources are available, but requires accurate identification of transferable sources to avoid negative transfer. Catl-GLM reliably identifies the transferable set and achieves near-oracle performance across estimation, inference, and prediction. By mitigating negative transfer from non-transferable sources, it outperforms TL methods that either ignore the zero-sum constraint or assume all sources are transferable. These findings underscore the importance of combining adaptive source selection with constraint-aware modeling in heterogeneous multi-source settings.

### 3.2 Real Data Applications

We applied Catl-GLM and competing methods to two landmark population-based microbiome studies. In the linear outcome setting, we analyzed data from the American Gut Project (AGP) to investigate the association between baseline gut microbiome composition and body mass index (BMI) in minority ethnic group Asian using data of other race groups within the cohort. In the binomial outcome setting, the Environmental Determinants of Diabetes in the Young (TEDDY) microbiome study was used to explore the association and predictability of early-life gut microbiome composition and the onset of GADA-associated type I diabetes autoimmunity.

#### 3.2.1 American Gut Project

The American Gut Project is a large-scale population study designed to characterize the human gut microbiome across diverse racial and ethnic populations, including Caucasian, African American, and Asian individuals. The study includes 15,096 microbiome samples from 11,336 participants across multiple countries, along with extensive metadata on lifestyle, diet, and health status, making it one of the largest publicly available human microbiome cohorts [37]. In this analysis, we investigated the association between gut microbiome composition and obesity, measured by body mass index (BMI), in the Asian population, which represents a relatively small subgroup within the AGP cohort. To enhance predictive performance and statistical efficiency in this target population, we leveraged microbiome data from the much larger dominant Caucasian cohort through transfer learning. We used 16S rRNA gene amplicon sequencing data preprocessed as described in [39], which included read counts of 22,891 microbial OTUs across 6,781 individuals. The read counts of OTUs were aggregated to the genus level, yielding 986 genera. We removed 103 genera with ambiguous taxonomic names and excluded 796 genera that had zero counts in more than 90% of the samples[6]. Remaining zero counts were imputed using 0.05, resulting in 87 genera retained for downstream analysis. Genus-level counts were normalized to relative abundances that summed to one within each sample. Individuals with missing BMI (or BMI *>* 40), sex, age, or race were excluded.

Samples from Asian participants were treated as the target dataset, whereas samples from Caucasian participants served as the source dataset. The final analytic dataset included 304 Asian or Pacific Islanders and 6,477 Caucasian participants. Half of the Asian samples were randomly selected as an independent test set for evaluating prediction performance. Because BMI is a continuous outcome, we applied the linear version of Catl-GLM and competing methods, and included age, sex, and microbial genus abundances as predictors. For methods that do not explicitly account for compositionality, log-transformed relative abundances were used as inputs.

Figure 4 (A) presents the estimated regression coefficients and corresponding 95% confidence intervals of microbial regression coefficients among genera selected by at least one method. Although Catl-GLM selected a more parsimonious set of taxa, the estimated effect directions were largely consistent across methods, supporting the robustness of the identified associations. Several genera identified by Catl-GLM and competing methods have previously been linked to obesity-related phonotypes. For example, *Prevotella* [40], *Actinomyces* [41], and *Clostridium* [42] have been reported to be enriched in individuals with obesity in Asian populations. Figure 4 (B) further illustrates the relationship between BMI and the relative abundance of selected genera in Asian and Caucasian participants. The observed trends are generally consistent with the estimated regression coefficients shown in Figure 4 (A). For example, *Slackia* and *Lactococcus* exhibit positive associations with BMI, whereas *Odoribacter* shows a negative association with BMI. Previous studies have also linked these genera to obesity-related metabolic regulation. A randomized clinical trial in overweight and obese patients with type 2 diabetes reported that a multistrain probiotic containing *Lactococcus* was associated with reductions in BMI [43]. Similarly, reduced abundance of *Odoribacter* have been reported in Asian individuals with obesity, suggesting a potential protective role in metabolic health [44].

**Figure 4:**
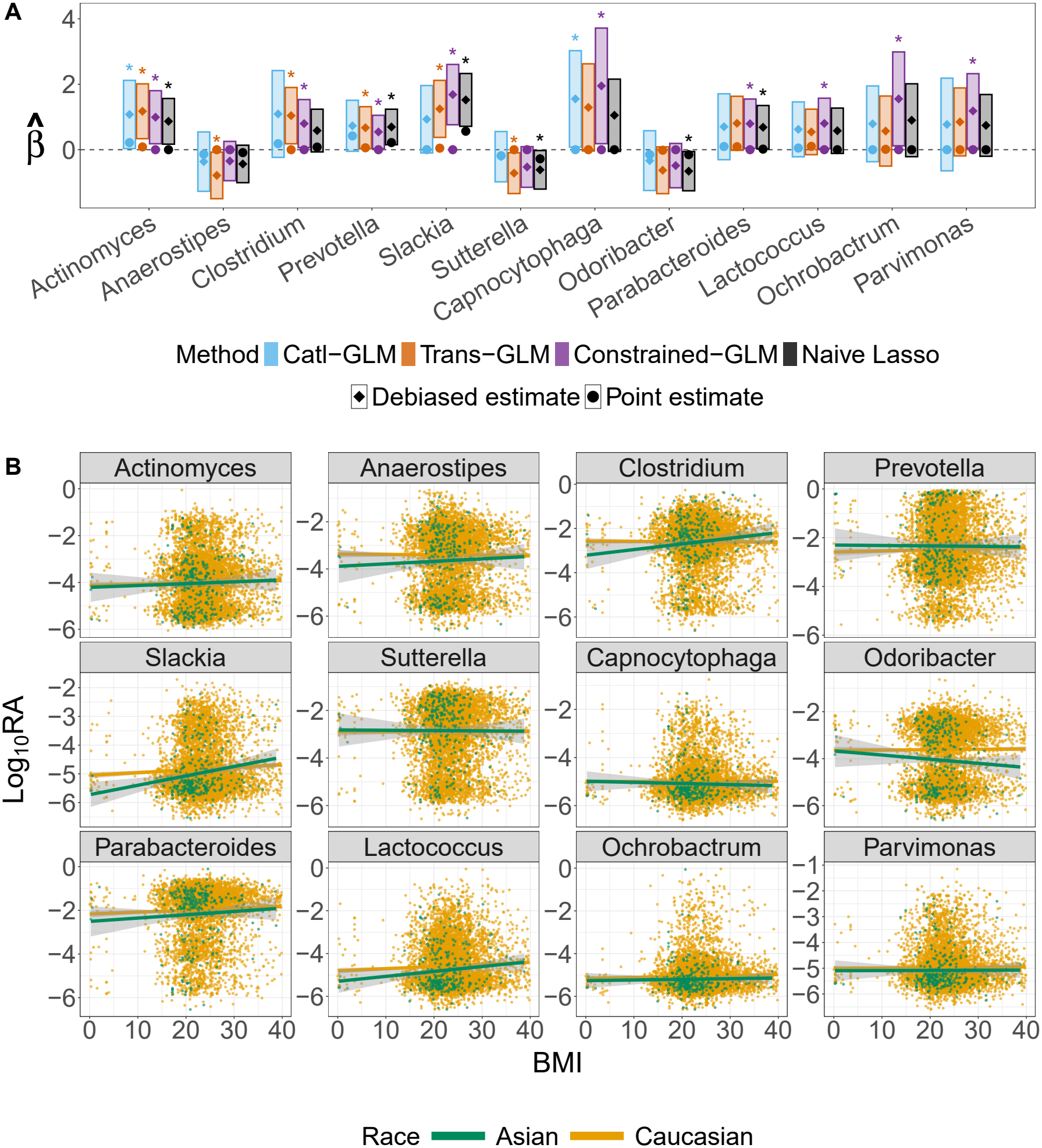
(A) Point estimate and 95% confidence intervals for microbial effects on BMI in Asian participants from the AGP cohort, estimated using Catl-GLM, Trans-GLM, Constrained-GLM, and naive Lasso. Significant intervals are indicated by asterisk (*). (B) Scatter plots of log-transformed relative abundance (RA) versus BMI for significant microbiomes.

Transfer learning improved prediction of BMI in the Asian population. Catl-GLM achieved the lowest root mean squared error (RMSE = 18.04), compared with Trans-GLM (18.26), Constrained-GLM (18.45), and Naive Lasso (18.22). These results indicate that leveraging information from the large Caucasian cohort can improve prediction in the smaller Asian population, while accounting for the compositional structure of microbiome data.

Baseline characteristics (Table S1 in Supplementary Section 4) revealed notable differences between Asian (target) and Caucasian (source) participants in several lifestyle and behavioral factors, including alcohol consumption, physical activity, and probiotic use. Because these factors are known to influence gut microbiome composition and may modify microbiome-BMI associations [45, 46, 47, 48], direct pooling of the two populations may not be appropriate. The observed improvement of Catl-GLM suggests that transfer learning can effectively leverage information from related populations while accommodating cross-population heterogeneity.

#### 3.2.2 The Environmental Determinants of Diabetes in the Young (TEDDY) Microbiome Study

The TEDDY study is a prospective longitudinal cohort designed to identify environmental determinants of type 1 diabetes in genetically susceptible children[4]. A total of 8,676 newborns with high genetic risk were recruited and followed from birth. As part of the TEDDY project, 10,903 stool samples from 783 children were profiled using 16S rRNA gene amplicon sequencing to characterize temporal changes in the gut microbiome during early childhood [49].

In this application, we investigated whether early-life gut microbiome profiles are predictive of the onset of glutamic acid decarboxylase autoantibodies (GADA) subtype[4]. TEDDY evaluated two primary autoantibodie subtypes: micro insulin autoantibody (MIAA) and GADA. We treated the MIAA cohort as the source dataset and the GADA cohort as the target dataset, which provides a natural transfer learning setting in which information from one autoimmune subtype may improve prediction of another while allowing for potential heterogeneity between the two populations. Microbiome profiles collected between 5 and 35 months of age were analyzed. At each age, children whose onset of GADA or MIAA occurred at or after that age, together with their matched controls, were included. For each participant, the microbiome sample closest to the specified age was selected as the predictor. Models were adjusted for family diabetes history, age, sex, study center, microbial richness, Shannon diversity, microbiota-by-age Z-score, and microbiota age[49]. Microbial quality control was conducted separately at each age point. Briefly, taxa with ambiguous genus names, missing count values, or excessive zero counts (*>* 90% of samples) were removed, remaining zeros were imputed with 0.0001, and genus counts were converted to relative abundances. A summary of the resulting datasets is provided in Table S2 in Supplementary Section 4. To evaluate predictive performance, 30% of the GADA samples were randomly selected as an independent test dataset.

At each age point, we applied the transferable source detection procedure described in Section 2. The MIAA source dataset were identified as transferable at all ages except 18 month. Figure 5 (A) summarizes prediction performance across ages. Catl-GLM achieved the highest mean AUC over the 5–35 month period, demonstrating that transfer learning can improve prediction of GADA onset by leveraging information from the related MIAA cohort.

**Figure 5:**
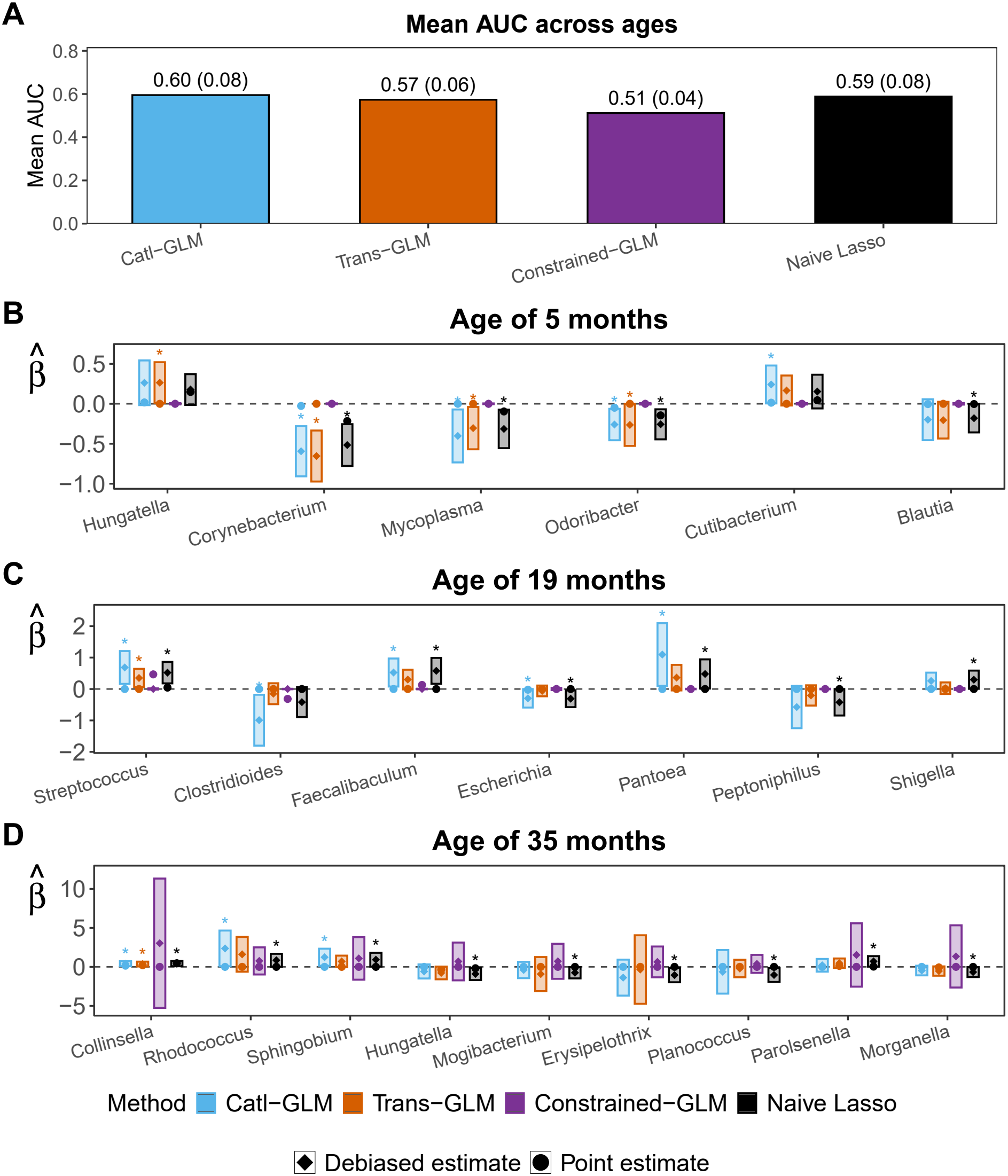
(A) Mean AUC for predicting GADA onset using microbial features across ages 5–35 months in the TEDDY study. The mean and standard deviation (shown in parentheses) are displayed above each bar. (B–D) Point estimates, debiased estimates, and 95% confidence intervals for microbial effects on GADA onset at ages 5, 19, and 35 months, respectively.

According to previous studies [4], gut microbiome development can be broadly divided into three stages: a developmental phase (3–14 months), a transitional phase (15–30 months), and a stable phase (≥ 31 months). To illustrate microbial associations across these stages, we selected the age within each phase at which Catl-GLM achieved the highest AUC and presented the corresponding regression coefficients for identified genera in Figure 5 (B-D). Several identified genera are supported by previous studies. *Streptococcus* (identified by Catl-GLM, Trans-GLM, and naive Lasso at 9 months) has been positively associated with the onset of type 1 diabetes in young children [50]. *Collinsella* (identified by Catl-GLM, Trans-GLM, and naive Lasso at 35 months) has been linked to inflammation and diabetes-related metabolic dysfunction[51].

The estimated regression coefficients and confidence intervals at each age point from month 5 to 35 are presented in Supplementary Section 4 (Tables S3–S33). Across both the developmental (5–14 months) and transitional (15–30 months) phases, no microbial genus was consistently significant across all ages. Nevertheless, several genera exhibited significant associations with insulin autoantibodies at multiple time points. For example, during the developmental phase, *Mogibacterium* showed a positive association at months 9, 10, and 11, identified by Catl-GLM, Trans-GLM, and Naive Lasso. During the transitional phase, *Mycobacterium* exhibited positive associations at months 16 and 17, identified by Trans-GLM and Naive Lasso. In addition, some genera displayed age-dependent effects, with the direction of association changing over time. For example, *Paenibacillus*, identified by Catl-GLM and Trans-GLM, showed a positive effect at month 7 but a negative effect at month 10, suggesting a dynamic relationship with disease risk during early development. Overall, these results are consistent with previous findings that microbial taxonomic associations with islet autoimmunity are subtle [52, 49], highlighting the transient and stage-dependent nature of microbiome effects on insulin autoantibodies. In the stable phase (≥ 31 months), Collinsella was consistently identified as significant by Catl-GLM, Trans-GLM, and Naive Lasso across all ages, corresponding to a developmental stage in which the gut microbiome approaches an adult-like configuration. This observation is consistent with prior studies reporting increased abundance of Collinsella in adults with type 2 diabetes [51].

## 4 Discussion

Recent years have witnessed growing interest in transfer learning motivated by the increasing availabilty of related datasets across studies and populations. In this work, we proposed Catl-GLM, a constraint-aware transfer learning framework for compositional data under generalized linear models. The proposed method integrates transfer learning with the zero-sum constraint required for compositional covariates, enabling valid estimation, statistical inference, and prediction while preserving the model interpretability.

A key challenge in transfer learning is balancing the benefit of borrowing information from external datasets against the risk of negative transfer when source and target populations differ. Catl-GLM addresses this challenge through a two-step transfer learning framework together with a data-driven source detection procedure that identifies transferable datasets prior to model fitting. Simulation studies demonstrated that the proposed procedure effectively filters out invalid sources and mitigates negative transfer. When valid source datasets are available, Catl-GLM substantially improves estimation accuracy, confidence interval efficiency, and prediction performance relative to target-only approaches. Compared with existing transfer learning methods, Catl-GLM further benefits from explicitly accounting for the compositional structure, resulting in improved estimation and prediction while ensuring invariance to arbitrary scaling of microbial abundances.

We applied Catl-GLM to two large microbiome studies. In the AGP analysis, transfer learning improved BMI prediction in the Asian population by leveraging information from the substantially larger Caucasian cohort. In the TEDDY study, Catl-GLM improved prediction of insulin autoantibody onset in the GADA subtype and identified microbial taxa associated with diabetes risk. Together, these applications demonstrate the practical utility of the proposed framework for enhancing statistical efficiency and predictive performance in microbiome studies, where target populations are often limited in size.

Several limitations warrant further investigation. First, the current framework assumes independent observations and does not directly accommodate longitudinal or clustered data. Extending the method to generalized linear mixed models would broaden its applicability to repeated-measures microbiome studies. Second, the current statistical inference procedure focuses on individual microbial taxa; future work could incorporate multiple linear constraints to facilitate joint inference for groups of taxa [6, 23]. Third, the current framework is developed for continuous and binary outcomes, and extension to other outcome types, such as ordinal and survival outcomes, merit further study. Fourth, the proposed feature reconstruction procedure currently applies only to continuous features. Developing reconstruction methods that can effectively accommodate categorical and ordinal features is an important topic for future work. Despite these limitations, Catl-GLM provides an efficient and interpretable framework for leveraging external information in the analysis of compositional data.

## 5 Conclusion

In this paper, we proposed Catl-GLM, a constraint-aware transfer learning framework for compositional data under generalized linear models. By leveraging informative source datasets while explicitly accounting for the compositional structure of data, Catl-GLM improves estimation, inference, and prediction. When heterogeneous source datasets are present, the proposed source detection procedure effectively identifies transferable datasets and mitigates negative transfer. Simulation studies and real-data applications demonstrate that Catl-GLM provides an accurate, interpretable, and practical framework for transfer learning with compositional data. We therefore recommend its broad application in microbiome-based prediction modeling as well as other compositional data settings.

## 6 Availability of data and materials

The American Gut Project microbiome sequencing data and associated metadata are publicly available at the ftp website (ftp://ftp.microbio.me/AmericanGut/). The data of TEDDY study were obtained through NIDDK Central Repository or NCBI database of Genotypes and Phenotypes (dbGaP). The raw data are deidentified but contain sensitive participant-level longitudinal structures; consequently, the authors are restricted from publicly redistributing the datasets. Qualified researchers can apply for access to these data directly through the NIDDK Central Repository (https://repository.niddk.nih.gov/) or dbGaP under accession number phs001443.v1.p1. We provide an R package, *CatlGLM*, implementing the proposed methods, available at https://github.com/peiyao2017/Catl-GLM

## 7 Abbreviations

kCatl-GLM: constraint-aware transfer learning framework under generalized linear models with a prior known transferable source datasets
Catl-GLM: constraint-aware transfer learning framework under generalized linear models
*A*-Trans-GLM: transfer learning under generalized linear models proposed by Tian et al. [20], assuming the set of transferable source datasets is known
Trans-GLM: transfer learning under generalized linear models proposed by Tian et al. [20]
Constrained-GLM: generalized linear model with a zero-sum constraint imposed on regression coefficients. In the linear setting, this corresponds to the constrained Lasso of Shi et al. [6]; in the Binomial setting, it corresponds to the log-contrast generalized linear model of Lu et al. [23]
IA: insulin autoantibody
GADA: glutamic acid decarboxylase autoantibody
MIAA: micro-insulin autoantibody
AGP: American Gut Project [37]
TEDDY: The Environmental Determinants of Diabetes in the Young study [4].

## 8 Acknowledgements

This research was performed using resources generated by the TEDDY study group, a collaborative clinical study sponsored by the National Institute of Diabetes and Digestive and Kidney Diseases (NIDDK), National Institute of Allergy and Infectious Diseases (NIAID), National Institute of Child Health and Human Development (NICHD), National Institute of Environmental Health Sciences (NIEHS), Centers for Disease Control and Prevention (CDC), and Breakthrough T1D (formerly JDRF) and supplied by the NIDDK Central Repository (NIDDK-CR). This manuscript was not prepared under the auspices of the TEDDY study group and does not necessarily reflect the opinions and views of the TEDDY study, the CDC, NIDDK-CR, or NIH.

## 10. Author information

### 10.1 Authors and Affiliations

**Department of Mathematics & Statistics, University of North Florida, College of Arts and Sciences, Jacksonville, FL, 32224, USA:**

Peiyao Wang PhD

**Division of Biostatistics, Department of Population Health, New York University Grossman School of Medicine, New York, NY, 10016, USA:**

Yanan Zhao PhD, Weixi Chen MS, Huilin Li PhD, Jiyuan Hu PhD

**Department of Biomedical Systems Informatics, Yonsei University College of Medicine, Seoul, Republic of Korea:**

Yeji Kim PhD

**Department of Medicine, New York University Grossman School of Medicine, New York, NY, 10016, USA:**

Ann Marie Schmidt MD

### 10.2 Contributions

PW developed the methodology, conducted the simulation studies and real-data analyses, and manuscript writing. YZ contributed to the curation of the TEDDY study data and real data analyses. WC developed the R package and assisted with the simulation studies and real-data analyses. YK contributed to the methodology insights. AMS provided biological insights and interpretation, and to manuscript writing. HL contributed to the methodological ideas of the proposed framework. JH lead the conceptualization, methodology development, simulation and real data analyses, and manuscript preparation. All authors read and approved the final manuscript.

