## Supplementary for "Catl-GLM: A Constraint-Aware Transfer Learning Framework for Compositional Data under Generalized Linear Models with Applications to Microbiome Studies"

#### 1 Derivation of the algorithm

In this paper, we follow the generalized linear model framework of [5]. Given the microbiome predictors $\boldsymbol{x} \in \mathbb{R}^p$, if the response $y$ follows the generalized linear models (GLMs), then its conditional distribution takes the form

$$y|\boldsymbol{x} \sim P(y|\boldsymbol{x}) = \rho(y, \sigma) \exp\left[\frac{y\boldsymbol{x}^T\boldsymbol{\beta} - \phi(\boldsymbol{x}^T\boldsymbol{\beta})}{a(\sigma)}\right], \quad \boldsymbol{c}^T\boldsymbol{\beta} = 0. \tag{1}$$

For linear regression, $\rho(y, \sigma) = \frac{1}{\sqrt{2\pi}\sigma} \exp(-\frac{y^2}{2\sigma^2})$, $\phi(u) = u^2/2$, $a(\sigma) = \sigma^2$. For logistic regression, $\phi(u) = \log(1 + e^u)$, $\rho(y, \sigma) = a(\sigma) = 1$. Notice that for linear regression, the estimation of $\boldsymbol{\beta}$ does not involve $\sigma$. And equation (1) can be simplified to

$$y|\boldsymbol{x} \sim P(y|\boldsymbol{x}) = \rho(y) \exp\left[y\boldsymbol{x}^T\boldsymbol{\beta} - \phi(\boldsymbol{x}^T\boldsymbol{\beta})\right], \quad \boldsymbol{c}^T\boldsymbol{\beta} = 0 \tag{2}$$

Suppose we have the target dataset $(\mathbf{X}^{(0)}, \boldsymbol{y}^{(0)})$ and $K$ source datasets $(\mathbf{X}^{(k)}, \boldsymbol{y}^{(k)}), \quad K = 1 \cdots K$. $\mathbf{X}^{(k)} \in \mathbb{R}^{n_k \times p}$ contains log-transformed relative abundance of microbiome taxa, and possibly non-compositional covariates to adjust for confounders. The $i$th row of $\mathbf{X}^{(k)}$ and the $i$th element of $\boldsymbol{y}^{(k)}$ are denoted as $\boldsymbol{x}_i^{(k)}$ and $y_i^{(k)}$ , respectively. Let $\tilde{\mathbf{X}}^{(k)} = (\mathbf{I} - \boldsymbol{c}\boldsymbol{c}^T/p)\mathbf{X}^{(k)}$ with rows $\tilde{\boldsymbol{x}}_i^{(k)}$, $i = 1 \cdots n_k$, $k = 0, 1 \cdots K$. $N = \sum_{k=0}^{K} n_k$. We assume the outcome in the target and source data all follow the GLM model in (2):

$$\begin{aligned}
y_i^{(k)}|\boldsymbol{x}_i^{(k)} \sim P(y_i^{(k)}|\boldsymbol{x}_i^{(k)}) &= \rho(y_i^{(k)}) \exp\left[y_i^{(k)}(\boldsymbol{x}_i^{(k)})^T\boldsymbol{\beta}^{(k)} - \phi((\boldsymbol{x}_i^{(k)})^T\boldsymbol{\beta}^{(k)})\right] \\
\boldsymbol{c}^T\boldsymbol{\beta}^{(k)} &= 0, \quad k = 0, 1 \cdots K.
\end{aligned}$$

In the transfer step, all data are pulled together to obtain a rough estimate. Given $\{\tilde{\mathbf{X}}^{(k)}, \boldsymbol{y}^{(k)}\}_{k=0}^{K}$, the (profile) negative log-likelihood function is

$$g_1(\boldsymbol{\omega}) = \frac{1}{N} \sum_{k=0}^{K} \sum_{i=1}^{n_k} \left[\phi((\tilde{\boldsymbol{x}}_i^{(k)})^T\boldsymbol{\omega}) - y_i^{(k)}(\tilde{\boldsymbol{x}}_i^{(k)})^T\boldsymbol{\omega}\right].$$

We use $\boldsymbol{\omega}$ to denote the effect vector of the pooled likelihood function, and the gradient vector of $g_1$ is

$$\nabla g_1(\boldsymbol{\omega}) = \frac{1}{N} \sum_{k=0}^{K} (\tilde{\mathbf{X}}^{(k)})^T \left[\boldsymbol{\pi}^{(k)}(\boldsymbol{\omega}) - \boldsymbol{y}^{(k)}\right]$$

where $\boldsymbol{\pi}^{(k)} = \left( \phi^{'}((\tilde{\boldsymbol{x}}_1^{(k)})^T \boldsymbol{\omega}) \cdots \phi^{'}((\tilde{\boldsymbol{x}}_{n_k}^{(k)})^T \boldsymbol{\omega}) \right)^T$. Using $L_1$ penalty for variable selection and define $h(\boldsymbol{\omega}) = \lambda ||\boldsymbol{\omega}||_1$, the problem is to minimize $g_1(\boldsymbol{\omega}) + h(\boldsymbol{\omega})$ subject to $\boldsymbol{c}^T \boldsymbol{\omega} = 0$. Following [3], we use a modified accelerated proximal gradient method to solve the constrained minimization. The standard ccelerated proximal gradient method is given by the following iterations:

$$
\begin{aligned}
\boldsymbol{\omega}^{(s+1)} =& \mathbf{prox}_{t_{s+1}h}\left( \boldsymbol{u}^{(s)} - t_{s+1} \nabla g_1(\boldsymbol{u}^{(s)}) \right) \\
\boldsymbol{u}^{(s+1)} =& \boldsymbol{\omega}^{(s+1)} + \frac{s}{s+r}(\boldsymbol{\omega}^{(s+1)} - \boldsymbol{\omega}^{(s)})
\end{aligned}
$$

where $t_{s+1}$ is the step size in the $s$-th iteration and $r$ is a friction parameter. The proximal mapping of a convex function $h$, which is the key ingredient of this algorithm, is defined as:

$$
\mathbf{prox}_h(\boldsymbol{x}) = \text{argmin}_{\boldsymbol{u}} \left\{ h(\boldsymbol{u}) + \frac{1}{2} ||\boldsymbol{x} - \boldsymbol{u}||_2^2 \right\}.
$$

And this method was generalized to handle the constraint $\boldsymbol{c}^T \boldsymbol{\omega} = 0$:

$$
\begin{aligned}
\boldsymbol{\omega}^{'(s+1)} =& \mathbf{prox}_{t_{s+1}h}\left( \boldsymbol{u}^{(s)} - t_{s+1} \nabla g_1(\boldsymbol{u}^{(s)}) \right) \\
\boldsymbol{\omega}^{(s+1)} =& \left( \mathbf{I} - \frac{\boldsymbol{c}\boldsymbol{c}^T}{\boldsymbol{c}^T \boldsymbol{c}} \right) \boldsymbol{\omega}^{'(s+1)} \\
\boldsymbol{u}^{(s+1)} =& \boldsymbol{\omega}^{(s+1)} + \frac{s}{s+r}(\boldsymbol{\omega}^{(s+1)} - \boldsymbol{\omega}^{(s)}),
\end{aligned}
$$

where $\left( \mathbf{I} - \frac{\boldsymbol{c}\boldsymbol{c}^T}{\boldsymbol{c}^T \boldsymbol{c}} \right)$ is the projection matrix of the space $\{\boldsymbol{\omega} : \boldsymbol{c}^T \boldsymbol{\omega} = 0\}$, $\mathbf{I}$ is the identity matrix.

Start from $\boldsymbol{u}^{(0)} = \mathbf{0}$, $\boldsymbol{\omega}^{(0)} = \mathbf{0}$, initial step length $t_0 = 1$, the $(s+1)$-th iteration of modified accelerated proximal gradient method is detailed as below.

Step 1: compute the step length $t_{s+1}$ using backtrack. Assign $t = t_s$, repeat the computation:

$$\boldsymbol{v} = \boldsymbol{u}^{(s)} - t\nabla g_1(\boldsymbol{u}^{(s)}) = \boldsymbol{u}^{(s)} - t\frac{1}{N}\sum_{k=0}^{K}(\tilde{\mathbf{X}}^{(k)})^T(\boldsymbol{\pi}^{(k)}(\boldsymbol{u}^{(s)}) - \boldsymbol{y}^{(k)}). \tag{3}$$

$$\boldsymbol{\omega}_t^{'} = \text{argmin}_{\boldsymbol{\omega}}\left\{\lambda t||\boldsymbol{\omega}||_1 + \frac{1}{2}||\boldsymbol{v} - \boldsymbol{\omega}||_2^2\right\}. \tag{4}$$

Equation (4) is a standard Lasso approach, the solution is

$$\omega_{tj}^{'} = \begin{cases} v_j - t\lambda \quad \text{if } v_j > t\lambda \\ v_j + t\lambda \quad \text{if } v_j < -t\lambda \\ 0 \quad \text{if } -t\lambda \leq v_j \leq t\lambda \end{cases}$$

Let

$$\boldsymbol{\omega}_t = \left(\mathbf{I} - \frac{\boldsymbol{c}\boldsymbol{c}^T}{\boldsymbol{c}^T\boldsymbol{c}}\right)\boldsymbol{\omega}_t^{'}$$

and

$$\boldsymbol{G}_t = \frac{\boldsymbol{u}^{(s)} - \boldsymbol{\omega}_t}{t}.$$

If

$$g_1(\boldsymbol{u}^{(s)} - t\boldsymbol{G}_t) \leq g_1(\boldsymbol{u}^{(s)}) - t\nabla g_1(\boldsymbol{u}^{(s)})^T\boldsymbol{G}_t + \frac{t}{2}||\boldsymbol{G}_t||_2^2, \tag{5}$$

let $t_{s+1} = t$, otherwise let $t \leftarrow \frac{1}{2}t$ and return to equation (3) and repeat the computation. As mentioned in [1], one can choose $t_0 > 0$ and repeat the backtrack until the inequality (5) is satisfied, here we choose $t_0 = 1$.

Step 2: Compute $\boldsymbol{\omega}^{(s+1)}$ using $t_{s+1}$. Let

$$\boldsymbol{v}^{(s+1)} = \boldsymbol{u}^{(s)} - t_{s+1}\nabla g_1(\boldsymbol{u}^{(s)}) = \boldsymbol{u}^{(s)} - t_{s+1}\frac{1}{N}\sum_{k=0}^{K}(\tilde{\mathbf{X}}^{(k)})^T(\boldsymbol{\pi}^{(k)}(\boldsymbol{u}^{(s)}) - \boldsymbol{y}^{(k)}),$$

then

$$\boldsymbol{\omega}^{'(s+1)} = \text{argmin}_{\boldsymbol{\omega}} \left\{ \lambda t_{s+1} ||\boldsymbol{\omega}||_1 + \frac{1}{2} ||\boldsymbol{v}^{(s+1)} - \boldsymbol{\omega}||_2^2 \right\}. \tag{6}$$

A standard Lasso approach gives the solution

$$\omega_j^{'(s+1)} = \begin{cases} v_j^{(s+1)} - t_{s+1}\lambda \quad \text{if } v_j^{(s+1)} > t_{s+1}\lambda \\ v_j^{(s+1)} + t_{s+1}\lambda \quad \text{if } v_j^{(s+1)} < -t_{s+1}\lambda \\ 0 \quad \text{if } -t_{s+1}\lambda \leq v_j^{(s+1)} \leq t_{s+1}\lambda \end{cases}.$$

And

$$\boldsymbol{\omega}^{(s+1)} = \left( \mathbf{I} - \frac{\boldsymbol{c}\boldsymbol{c}^T}{\boldsymbol{c}^T\boldsymbol{c}} \right) \boldsymbol{\omega}^{'(s+1)}.$$

Step 3: update $\boldsymbol{u}^{(s)}$.

$$\boldsymbol{u}^{(s+1)} = \boldsymbol{\omega}^{(s+1)} + \frac{s}{s+r} \left( \boldsymbol{\omega}^{(s+1)} - \boldsymbol{\omega}^{(s)} \right).$$

$r$ is the friction parameter. Following [3] we set $r = 10$. When $||\boldsymbol{\omega}^{(s+1)} - \boldsymbol{\omega}^{(s)}||_2 < \epsilon$, stop and output $\boldsymbol{\omega}^{\mathcal{A}} = \boldsymbol{\omega}^{(s+1)}$.

In the debias step, only target data is used to calibrate $\boldsymbol{\omega}^{\mathcal{A}}$ to accommodate the target environment. The problem is to minimize

$$\frac{1}{n_0} \sum_{i=1}^{n_0} \left[ \phi((\tilde{\boldsymbol{x}}_i^{(0)})^T (\boldsymbol{\omega}^{\mathcal{A}} + \boldsymbol{\delta})) - y_i^{(0)} (\tilde{\boldsymbol{x}}_i^{(0)})^T (\boldsymbol{\omega}^{\mathcal{A}} + \boldsymbol{\delta}) \right] + h(\boldsymbol{\delta}).$$

subject to $\boldsymbol{c}^T \boldsymbol{\delta} = 0$. Let $\boldsymbol{\beta} = \boldsymbol{\omega}^{\mathcal{A}} + \boldsymbol{\delta}$, the problem becomes minimizing

$$\frac{1}{n_0} \sum_{i=1}^{n_0} \left[ \phi((\tilde{\boldsymbol{x}}_i^{(0)})^T \boldsymbol{\beta}) - y_i^{(0)} (\tilde{\boldsymbol{x}}_i^{(0)})^T (\boldsymbol{\beta}) \right] + h(\boldsymbol{\beta} - \boldsymbol{\omega}^{\mathcal{A}}).$$

subject to $\boldsymbol{c}^T\boldsymbol{\beta} = 0$. Let $g_2(\boldsymbol{\beta}) = \frac{1}{n_0}\sum_{i=1}^{n_0}\left[\phi((\tilde{\boldsymbol{x}}_i^{(0)})^T\boldsymbol{\beta}) - y_i^{(0)}(\tilde{\boldsymbol{x}}_i^{(0)})^T(\boldsymbol{\beta})\right]$ and $\nabla g_2(\boldsymbol{\beta}) = \frac{1}{n_0}(\tilde{\mathbf{X}}^{(0)})^T\left[\boldsymbol{\pi}^{(0)}(\boldsymbol{\beta}) - \boldsymbol{y}^{(0)}\right]$.

Start with $\boldsymbol{\beta}^{(0)} = \mathbf{0}$, $t_0 = 1$, $\boldsymbol{u}^{(0)} = \mathbf{0}$. The detailed $(s+1)$-th iteration is described as below.

Step 1: compute the step length $t_{s+1}$. Assign $t = t_s$, repeat the computation:

$$\boldsymbol{v} = \boldsymbol{u}^{(s)} - t\nabla g_2(\boldsymbol{u}^{(s)}) = \boldsymbol{u}^{(s)} - t\frac{1}{n_0}(\tilde{\mathbf{X}}^{(0)})^T(\boldsymbol{\pi}^{(0)}(\boldsymbol{u}^{(s)}) - \boldsymbol{y}^{(0)}). \tag{7}$$

$$\boldsymbol{\beta}_t^{'} = \text{argmin}_{\boldsymbol{\beta}}\left\{\lambda t||\boldsymbol{\beta} - \boldsymbol{\omega}^{\mathcal{A}}||_1 + \frac{1}{2}||\boldsymbol{v} - \boldsymbol{\beta}||_2^2\right\}. \tag{8}$$

To solve (8), let $f(\boldsymbol{\beta}) = \lambda t||\boldsymbol{\beta} - \boldsymbol{\omega}^{\mathcal{A}}||_1 + \frac{1}{2}||\boldsymbol{v} - \boldsymbol{\beta}||_2^2$. Notice when $\beta_j > \beta_j^{\mathcal{A}}$, $\frac{\partial f(\boldsymbol{\beta})}{\partial \beta_j} = \beta_j - v_j + \lambda t = 0$ gives $\beta_{tj}^{'} = v_j - \lambda t$ if $v_j - \lambda t > \beta_j^{\mathcal{A}}$. When $\beta_j < \beta_j^{\mathcal{A}}$, $\frac{\partial f(\boldsymbol{\beta})}{\partial \beta_j} = \beta_j - v_j - \lambda t = 0$ gives $\beta_{tj}^{'} = v_j + \lambda t$ if $v_j + \lambda t < \beta_j^{\mathcal{A}}$. When $\beta_j = \beta_j^{\mathcal{A}}$, the subgradient of $f(\boldsymbol{\beta})$ at $\boldsymbol{\beta} = \boldsymbol{\beta}^{\mathcal{A}}$ is $[\beta_j - v_j - \lambda t, \beta_j - v_j + \lambda t] = [\beta_j^{\mathcal{A}} - v_j - \lambda t, \beta_j^{\mathcal{A}} - v_j + \lambda t]$, $j = 1 \cdots p$. Letting $0 \in [\beta_j^{\mathcal{A}} - v_j - \lambda t, \beta_j^{\mathcal{A}} - v_j + \lambda t]$ gives $\beta_{tj}^{'} = \beta_j^{\mathcal{A}}$ if $v_j - \lambda t \leq \beta_j^{\mathcal{A}} \leq v_j + \lambda t$. let

$$\boldsymbol{\beta}_t = \left(\mathbf{I} - \frac{\boldsymbol{c}\boldsymbol{c}^T}{\boldsymbol{c}^T\boldsymbol{c}}\right) = \boldsymbol{\beta}_t^{'}$$

and

$$\boldsymbol{G}_t = \frac{\boldsymbol{u}^{(s)} - \boldsymbol{\beta}_t}{t}.$$

If

$$g_2(\boldsymbol{u}^{(s)} - t\boldsymbol{G}_t) \leq g_2(\boldsymbol{u}^{(s)}) - t\nabla g_2(\boldsymbol{u}^{(s)})^T\boldsymbol{G}_t + \frac{t}{2}||\boldsymbol{G}_t||_2^2, \tag{9}$$

let $t_{s+1} = t$, otherwise let $t \leftarrow \frac{1}{2}t$ and return to equation (7) and repeat the computation.

Step 2: Compute $\boldsymbol{\beta}^{(s+1)}$ using $t_{s+1}$. Let

$$\boldsymbol{v}^{(s+1)} = \boldsymbol{u}^{(s)} - t_{s+1}\nabla g_2(\boldsymbol{u}^{(s)}) = \boldsymbol{u}^{(s)} - t_{s+1}\frac{1}{n_0}(\tilde{\mathbf{X}}^{(0)})^T(\boldsymbol{\pi}^{(0)}(\boldsymbol{u}^{(s)}) - \boldsymbol{y}^{(0)}),$$

then

$$\boldsymbol{\beta}^{'(s+1)} = \text{argmin}_{\boldsymbol{\beta}}\left\{\lambda t_{s+1}||\boldsymbol{\beta} - \boldsymbol{\beta}^{\mathcal{A}}||_1 + \frac{1}{2}||\boldsymbol{v}^{(s+1)} - \boldsymbol{\beta}||_2^2\right\}. \tag{10}$$

This gives the solution

$$\beta_j^{'(s+1)} = \begin{cases} v_j^{(s+1)} - t_{s+1}\lambda \quad \text{if } v_j^{(s+1)} - t_{s+1}\lambda > \beta_j^{\mathcal{A}} \\ v_j^{(s+1)} + t_{s+1}\lambda \quad \text{if } v_j^{(s+1)} + t_{s+1}\lambda < \beta_j^{\mathcal{A}} \\ 0 \quad \text{if } v_j^{(s+1)} - t_{s+1}\lambda \leq \beta_j^{\mathcal{A}} \leq v_j^{(s+1)} + t_{s+1}\lambda \end{cases}.$$

And

$$\boldsymbol{\beta}^{(s+1)} = \left(\mathbf{I} - \frac{\boldsymbol{c}\boldsymbol{c}^T}{\boldsymbol{c}^T\boldsymbol{c}}\right)\boldsymbol{\beta}^{'(s+1)}.$$

Step 3: update $\boldsymbol{u}^{(s)}$.

$$\boldsymbol{u}^{(s+1)} = \boldsymbol{\beta}^{(s+1)} + \frac{s}{s+r}\left(\boldsymbol{\beta}^{(s+1)} - \boldsymbol{\beta}^{(s)}\right).$$

$r$ is the friction parameter. Following [3] we set $r = 10$. When $||\boldsymbol{\beta}^{(s+1)} - \boldsymbol{\beta}^{(s)}||_2 < \epsilon$, stop and output $\hat{\boldsymbol{\beta}} = \boldsymbol{\beta}^{(s+1)}$.

For linear regression, $\phi(u) = \frac{u^2}{2}$ and $\boldsymbol{\pi}^{(k)}(\boldsymbol{\beta}) = \left((\tilde{\boldsymbol{x}}_1^{(k)})^T\boldsymbol{\beta} \cdots (\tilde{\boldsymbol{x}}_{n_k}^{(k)})^T\boldsymbol{\beta}\right)^T$, $k = 0 \cdots K$. For logistic regression, $\phi(u) = \log(1 + e^u)$ and

$$\boldsymbol{\pi}^{(k)}(\boldsymbol{\beta}) = \left(\frac{\exp\{(\tilde{\boldsymbol{x}}_1^{(k)})^T\boldsymbol{\beta}\}}{1 + \exp\{(\tilde{\boldsymbol{x}}_1^{(k)})^T\boldsymbol{\beta}\}} \cdots \frac{\exp\{(\tilde{\boldsymbol{x}}_{n_k}^{(k)})^T\boldsymbol{\beta}\}}{1 + \exp\{(\tilde{\boldsymbol{x}}_{n_k}^{(k)})^T\boldsymbol{\beta}\}}\right)^T, \quad k = 0 \cdots K.$$

### 2 Confidence interval construction via nodewise regression

In this section, we construct asymptotic confidence intervals (CIs) for each component of $\boldsymbol{\beta}$. Our approach follows the debiasing framework of [5], adapted to the compositional setting. Under the linear regression model, we assume that the data $\{(\boldsymbol{y}^{(k)}, \mathbf{X}^{(k)})\}_{k=0}^{K}$ are scaled by the estimated dispersion parameter $\hat{\sigma} = \sqrt{\frac{1}{n_0} \sum_{i=1}^{n_0} \left( y_i^{(0)} - \hat{\boldsymbol{\beta}}^T \boldsymbol{x}_i^{(0)} \right)^2}$.

Let $\tilde{\mathbf{X}}_{\hat{\boldsymbol{\beta}},j}^{(k)}$ denote the $j$th column of $\tilde{\mathbf{X}}_{\hat{\boldsymbol{\beta}}}^{(k)}$, and let $\tilde{\mathbf{X}}_{\hat{\boldsymbol{\beta}},-j}^{(k)}$ denote the matrix obtained by removing the $j$th column. Similarly, let $\hat{\boldsymbol{\Sigma}}_{\hat{\boldsymbol{\beta}},j,-j}$ denote the $j$th column of $\hat{\boldsymbol{\Sigma}}_{\hat{\boldsymbol{\beta}}}$ with the diagonal element $\hat{\boldsymbol{\Sigma}}_{\hat{\boldsymbol{\beta}},j,j}$ removed. The CI construction procedure is summarized in Algorithm 3. In Steps 1–3, we estimate the inverse Fisher information matrix $\boldsymbol{\Sigma}_{\boldsymbol{\beta}}^{(0)-1}$ via nodewise regression.

Specifically, we construct the estimator

$$
\hat{\boldsymbol{\Theta}} = \text{diag}(\hat{\tau}_1^{-2}, \ldots, \hat{\tau}_p^{-2}) \begin{pmatrix} 1 & -\hat{\gamma}_{12}^{(0)} & \cdots & -\hat{\gamma}_{1p}^{(0)} \\ -\hat{\gamma}_{21}^{(0)} & 1 & \cdots & -\hat{\gamma}_{2p}^{(0)} \\ \vdots & \vdots & \ddots & \vdots \\ -\hat{\gamma}_{p1}^{(0)} & -\hat{\gamma}_{p2}^{(0)} & \cdots & 1 \end{pmatrix}, \tag{11}
$$

and compute:

$$
\tilde{\boldsymbol{\Theta}} = (\mathbf{I} - \boldsymbol{c}\boldsymbol{c}^T/p)\hat{\boldsymbol{\Theta}}(\mathbf{I} - \boldsymbol{c}\boldsymbol{c}^T/p).
$$

In Step 4, we construct the debiased estimator

$$
\hat{\boldsymbol{b}} = \hat{\boldsymbol{\beta}} + \frac{1}{n_0} \tilde{\boldsymbol{\Theta}} (\tilde{\mathbf{X}}^{(0)})^T \left( \boldsymbol{y}^{(0)} - \tilde{\mathbf{X}}^{(0)} \hat{\boldsymbol{\beta}} \right). \tag{12}
$$

By construction, $\hat{\boldsymbol{b}}$ satisfies the compositional constraint $\boldsymbol{c}^T \hat{\boldsymbol{b}} = 0$.

Finally, confidence intervals are constructed based on the asymptotic normality of $\hat{\boldsymbol{b}}$, as detailed in Algorithm 3.

**Algorithm 3** Confidence interval construction via nodewise regression

**Input:** target data $(\mathbf{X}^{(0)}, \boldsymbol{y}^{(0)})$, source data $\{(\mathbf{X}^{(k)}, \boldsymbol{y}^{(k)})\}_{k=1}^{K}$, transfer set $\mathcal{A}$, confidence level $1-\alpha$, estimator $\hat{\boldsymbol{\beta}}$

**Output:** confidence intervals $\mathcal{I}_j$, $j = 1, \ldots, p$

**for** $k \in \{0\} \cup \mathcal{A}$ **do**

$\quad \tilde{\mathbf{X}}^{(k)} \leftarrow (\mathbf{I} - \boldsymbol{c}\boldsymbol{c}^T/p)\mathbf{X}^{(k)}$

**end for**

**1: Transfer step**

**for** $j = 1$ to $p$ **do**

$\quad$ Compute $\boldsymbol{\gamma}_j^{\mathcal{A}} = \arg\min_{\boldsymbol{\gamma}} \left\{ \frac{1}{2N} \sum_{k \in \{0\} \cup \mathcal{A}} \left\| \tilde{\mathbf{X}}_{\hat{\boldsymbol{\beta}},j}^{(k)} - \tilde{\mathbf{X}}_{\hat{\boldsymbol{\beta}},-j}^{(k)} \boldsymbol{\gamma} \right\|_2^2 + \lambda_{\boldsymbol{\gamma}j} \|\boldsymbol{\gamma}\|_1 \right\}$

**end for**

**2: Debias step**

**for** $j = 1$ to $p$ **do**

$\quad$ Compute $\hat{\boldsymbol{\varrho}}_j = \arg\min_{\boldsymbol{\varrho}} \left\{ \frac{1}{2n_0} \left\| \tilde{\mathbf{X}}_{\hat{\boldsymbol{\beta}},j}^{(0)} - \tilde{\mathbf{X}}_{\hat{\boldsymbol{\beta}},-j}^{(0)} (\boldsymbol{\gamma}_j^{\mathcal{A}} + \boldsymbol{\varrho}) \right\|_2^2 + \lambda_{\boldsymbol{\varrho}j} \|\boldsymbol{\varrho}\|_1 \right\}$

**end for**

**3: Inverse information estimation**

Compute $\hat{\boldsymbol{\gamma}}_j^{(0)} \leftarrow \boldsymbol{\gamma}_j^{\mathcal{A}} + \hat{\boldsymbol{\varrho}}_j$, $\hat{\boldsymbol{\Sigma}}_{\hat{\boldsymbol{\beta}}} = \sum_{k \in \{0\} \cup \mathcal{A}} \frac{n_k}{N} \hat{\boldsymbol{\Sigma}}_{\hat{\boldsymbol{\beta}}}^{(k)}$, $\hat{\tau}_j^2 = \hat{\boldsymbol{\Sigma}}_{\hat{\boldsymbol{\beta}},j,j} - \hat{\boldsymbol{\Sigma}}_{\hat{\boldsymbol{\beta}},j,-j}^T \boldsymbol{\gamma}_j^{(0)}$, and calculate $\hat{\boldsymbol{\Theta}}$ via equation (11), where $\boldsymbol{\gamma}_j^{(0)} = (\hat{\gamma}_{j,1}^{(0)} \cdots \hat{\gamma}_{j,j-1}^{(0)}, \hat{\gamma}_{j,j+1}^{(0)} \cdots \hat{\gamma}_{j,p}^{(0)})$. Let $\tilde{\boldsymbol{\Theta}} = (\mathbf{I} - \boldsymbol{c}\boldsymbol{c}^T/p)\hat{\boldsymbol{\Theta}}(\mathbf{I} - \boldsymbol{c}\boldsymbol{c}^T/p)$.

**4: Debiasing**

Compute $\hat{\boldsymbol{b}}$ using (12)

**5: Confidence interval construction**

**for** $j = 1$ to $p$ **do**

$\quad$ Let $\tilde{\boldsymbol{\Theta}}_j$ be the $j$th column of $\tilde{\boldsymbol{\Theta}}$, and define $\hat{\sigma}_j = \sqrt{\tilde{\boldsymbol{\Theta}}_j^T \hat{\boldsymbol{\Sigma}}_{\hat{\boldsymbol{\beta}}} \tilde{\boldsymbol{\Theta}}_j}$

$$\mathcal{I}_j = \left[ \hat{b}_j - z_{\alpha/2} \frac{\hat{\sigma}_j}{\sqrt{n_0}},\ \hat{b}_j + z_{\alpha/2} \frac{\hat{\sigma}_j}{\sqrt{n_0}} \right]$$

**end for**

**Output** $\{\mathcal{I}_j\}_{j=1}^{p}$

### 3 Introduction of competing methods

#### 3.1 A popular transfer learning approach: Trans-GLM

**A-Trans-GLM.** A-Trans-GLM is a two-step transfer learning procedure for high-dimensional generalized linear models that improves estimation on a target dataset by leveraging information from a set of pre-specified transferable source datasets [5]. Let $(\mathbf{X}^{(0)}, \boldsymbol{y}^{(0)})$ denote the target data and $\{(\mathbf{X}^{(k)}, \boldsymbol{y}^{(k)})\}_{k \in \mathcal{A}}$ denote the selected source datasets. Let $\ell^{(k)}(\boldsymbol{w})$, $k = 0, \ldots, K$, denote the negative log-likelihood function under the GLM for dataset $k$ as defined in the main paper or equation (2). Let $(\mathbf{X}^{(0)}, \boldsymbol{y}^{(0)})$ denote the target data and $\{(\mathbf{X}^{(k)}, \boldsymbol{y}^{(k)})\}_{k \in \mathcal{A}}$ denote the selected source datasets. Here, $n_0$ denotes the sample size of the target dataset, and $n_{\mathcal{A}} = \sum_{k \in \mathcal{A}} n_k$ denotes the total sample size of the selected source datasets, where $n_k$ is the sample size of source dataset $k$.

In the first step (transfer step), a penalized GLM is fitted on the pooled data to obtain a preliminary estimator

$$\hat{\boldsymbol{w}}^{\mathcal{A}} = \arg\min_{\boldsymbol{w}} \left\{ \frac{1}{n_0 + n_{\mathcal{A}}} \sum_{k \in \{0\} \cup \mathcal{A}} \ell^{(k)}(\boldsymbol{w}) + \lambda_w \|\boldsymbol{w}\|_1 \right\}.$$

In the second step (debiasing step), a target-specific correction is estimated using only the target data:

$$\hat{\boldsymbol{\delta}}^{\mathcal{A}} = \arg\min_{\boldsymbol{\delta}} \left\{ \frac{1}{n_0} \ell^{(0)}\big(\hat{\boldsymbol{w}}^{\mathcal{A}} + \boldsymbol{\delta}\big) + \lambda_\delta \|\boldsymbol{\delta}\|_1 \right\},$$

and the final estimator is given by

$$\hat{\boldsymbol{\beta}} = \hat{\boldsymbol{w}}^{\mathcal{A}} + \hat{\boldsymbol{\delta}}^{\mathcal{A}}.$$

**Confidence interval.** For statistical inference, confidence intervals are constructed based on a debiased estimator. Let $\hat{\boldsymbol{\Theta}}$ denote an estimator of the inverse Fisher information matrix, obtained by combining nodewise regression with transfer learning to incorporate information from both target and source data. Define $\boldsymbol{\mu}(\hat{\boldsymbol{\beta}})$ as the point estimate of $\mathbb{E}(\boldsymbol{y}^{(0)} \mid \mathbf{X}^{(0)})$, computed under the GLM using $\hat{\boldsymbol{\beta}}$. The debiased estimator is then given by

$$\hat{\boldsymbol{b}} = \hat{\boldsymbol{\beta}} + \frac{1}{n_0} \hat{\Theta} \, \mathbf{X}^{(0)T} \big( \boldsymbol{y}^{(0)} - \boldsymbol{\mu}(\hat{\boldsymbol{\beta}}) \big).$$

Under suitable regularity conditions, each component $\hat{b}_j$ is asymptotically normal, which enables construction of Wald-type confidence intervals

$$\hat{b}_j \pm z_{\alpha/2} \sqrt{\hat{\sigma}_j^2 / n_0},$$

where $\hat{\sigma}_j^2$ is a consistent estimator of the asymptotic variance. This procedure enables valid inference while retaining efficiency gains from transfer learning.

**Trans-GLM.** Trans-GLM extends A-Trans-GLM by automatically identifying transferable source datasets in a data-driven manner, thereby avoiding negative transfer. Let $(\mathbf{X}^{(0)}, \boldsymbol{y}^{(0)})$ denote the target data and $\{(\mathbf{X}^{(k)}, \boldsymbol{y}^{(k)})\}_{k=1}^{K}$ denote the source datasets. Let $\ell^{(k)}(\boldsymbol{w})$, $k = 0, \ldots, K$, denote the negative log-likelihood function under the GLM for dataset $k$ as defined in the main paper.

To determine the transferable set $\mathcal{A}$, the target data are randomly split into multiple folds. For each source dataset $k$, a candidate estimator $\hat{\boldsymbol{w}}^{(k)}$ is obtained by fitting a penalized GLM using the source data together with the training fold of target data, and its predictive performance is evaluated on the target test data. Let $\hat{L}^{(k)}$ denote the resulting loss on the target data for source $k$, and let $\hat{L}^{(0)}$ denote the corresponding loss from a model fitted using only the target data. The transferable set is then defined as

$$\mathcal{A} = \left\{ k : \hat{L}^{(k)} - (1 + C_0) \hat{L}^{(0)} \leq 0 \right\},$$

where $C_0 > 0$ is a subjective threshold. This selection rule ensures that only sources that do not substantially increase the target loss are included.

Given the selected transferable set $\mathcal{A}$, the final estimator $\hat{\boldsymbol{\beta}}$ is obtained by applying A-Trans-GLM, namely,

$$\hat{\boldsymbol{\beta}} = \hat{\boldsymbol{w}}^{\mathcal{A}} + \hat{\boldsymbol{\delta}}^{\mathcal{A}}.$$

The confidence intervals are constructed using the selected source data in the same way as described before.

#### 3.2 Log-contrast GLM

**Log-contrast-GLM.** Log-contrast-GLM is a generalized linear model for compositional covariates, where log-transformed relative abundances are used as predictors and a zero-sum constraint is imposed on the regression coefficients. Let $(\mathbf{X}, \boldsymbol{y})$ denote the data, columns of $\mathbf{X}$ are microbiome relative abundance sum to 1, and define $\mathbf{Z} = \log(\mathbf{X})$. To incorporate the constraint, the model is fitted using the transformed design matrix

$$\tilde{\mathbf{Z}} = \mathbf{Z}(\mathbf{I} - \mathbf{c}\mathbf{c}^T/p),$$

so that the model assumes

$$g\big(\mathbb{E}(\boldsymbol{y} \mid \mathbf{X})\big) = \tilde{\mathbf{Z}}\boldsymbol{\beta}, \qquad \mathbf{c}^T\boldsymbol{\beta} = 0,$$

where $g(\cdot)$ is the link function. In particular, for the linear regression model, $g(u) = u$, and for the logistic regression model, $g(u) = \log\big(u/(1-u)\big)$. The zero-sum constraint accounts for the compositional nature of microbiome data and ensures subcompositional coherence.

The coefficient vector is estimated by solving a penalized likelihood problem under the linear constraint:

$$\hat{\boldsymbol{\beta}} = \arg\min_{\boldsymbol{\beta}} \left\{ \ell(\boldsymbol{\beta}) + \lambda \|\boldsymbol{\beta}\|_1 \right\}, \qquad \text{subject to } \mathbf{c}^T \boldsymbol{\beta} = 0,$$

where $\ell(\boldsymbol{\beta})$ is the negative log-likelihood under the GLM.

Since the $\ell_1$-penalized estimator is biased, a debiased estimator is constructed for statistical inference. Let $\tilde{\boldsymbol{z}}_i$ denote the $i$th row of $\tilde{\mathbf{Z}}$, and define

$$\mu_i(\hat{\boldsymbol{\beta}}) = \tilde{\boldsymbol{z}}_i^T \hat{\boldsymbol{\beta}} \quad \text{(linear)}, \qquad \mu_i(\hat{\boldsymbol{\beta}}) = \frac{\exp(\tilde{\boldsymbol{z}}_i^T \hat{\boldsymbol{\beta}})}{1 + \exp(\tilde{\boldsymbol{z}}_i^T \hat{\boldsymbol{\beta}})} \quad \text{(logistic)}.$$

The empirical Fisher information matrix is estimated as

$$\hat{\boldsymbol{\Sigma}} = \frac{1}{n} \sum_{i=1}^{n} v_i(\hat{\boldsymbol{\beta}}) \, \tilde{\boldsymbol{z}}_i \tilde{\boldsymbol{z}}_i^T,$$

where

$$v_i(\hat{\boldsymbol{\beta}}) = 1 \quad \text{(linear)}, \qquad v_i(\hat{\boldsymbol{\beta}}) = \mu_i(\hat{\boldsymbol{\beta}}) \big(1 - \mu_i(\hat{\boldsymbol{\beta}})\big) \quad \text{(logistic)}.$$

Let $\tilde{\mathbf{M}}$ be an approximation to the inverse of $\hat{\boldsymbol{\Sigma}}$ on the constraint space, where the debiasing components are estimated under the linear constraint to preserve the zero-sum structure. The debiased estimator is given by

$$\hat{\boldsymbol{b}} = \hat{\boldsymbol{\beta}} + \frac{1}{n} \tilde{\mathbf{M}} \tilde{\mathbf{Z}}^T \big\{ \boldsymbol{y} - \boldsymbol{\mu}(\hat{\boldsymbol{\beta}}) \big\}.$$

Under suitable regularity conditions, each component $\hat{b}_j$ is asymptotically normal, and confidence intervals are constructed as

$$\hat{b}_j \pm z_{\alpha/2} \sqrt{\hat{\sigma}_j^2},$$

where $\hat{\sigma}_j^2$ is the $j$th diagonal element of the covariance matrix

$$\hat{\mathbf{V}} = \frac{1}{n} \tilde{\mathbf{M}} \, \hat{\boldsymbol{\Sigma}} \, \tilde{\mathbf{M}}^T.$$

#### 3.3 Constrained Lasso

**Constrained Lasso.** Constrained Lasso [4] is a linear regression model for compositional covariates, where log-transformed relative abundances are used as predictors and a zero-sum constraint is imposed on the regression coefficients. Let $(\mathbf{X}, \boldsymbol{y})$ denote the data, where each row of $\mathbf{X}$ is a microbiome composition, and define $\mathbf{Z} = \log(\mathbf{X})$. To incorporate the constraint, the model is fitted using the transformed design matrix

$$\tilde{\mathbf{Z}} = \mathbf{Z}(\mathbf{I} - \mathbf{c}\mathbf{c}^T/p),$$

so that the model assumes

$$\mathbb{E}(\boldsymbol{y} \mid \mathbf{X}) = \tilde{\mathbf{Z}}\boldsymbol{\beta}, \qquad \mathbf{c}^T\boldsymbol{\beta} = 0.$$

The zero-sum constraint accounts for the compositional nature of microbiome data and ensures subcompositional coherence.

The coefficient vector is estimated by solving a constrained $\ell_1$-penalized least squares problem:

$$\hat{\boldsymbol{\beta}} = \arg\min_{\boldsymbol{\beta}} \left\{ \frac{1}{2n} \|\boldsymbol{y} - \tilde{\mathbf{Z}}\boldsymbol{\beta}\|_2^2 + \lambda \|\boldsymbol{\beta}\|_1 \right\}, \qquad \text{subject to } \mathbf{c}^T\boldsymbol{\beta} = 0.$$

Since the $\ell_1$-penalized estimator is biased, a debiased estimator is constructed for statistical inference. Let $\tilde{\boldsymbol{z}}_i$ denote the $i$th row of $\tilde{\mathbf{Z}}$. The empirical covariance matrix is estimated as

$$\hat{\boldsymbol{\Sigma}} = \frac{1}{n} \sum_{i=1}^{n} \tilde{\boldsymbol{z}}_i \tilde{\boldsymbol{z}}_i^T.$$

Let $\tilde{\mathbf{M}}$ be an approximation to the inverse of $\hat{\boldsymbol{\Sigma}}$ on the constraint space, where the debiasing components are estimated under the linear constraint to preserve the zero-sum structure. The debiased estimator is given by

$$\hat{\boldsymbol{b}} = \hat{\boldsymbol{\beta}} + \frac{1}{n}\tilde{\mathbf{M}}\tilde{\mathbf{Z}}^T\{\boldsymbol{y} - \tilde{\mathbf{Z}}\hat{\boldsymbol{\beta}}\}.$$

Under suitable regularity conditions, each component $\hat{b}_j$ is asymptotically normal, and confidence intervals are constructed as

$$\hat{b}_j \pm z_{\alpha/2}\sqrt{\hat{\sigma}_j^2},$$

where $\hat{\sigma}_j^2$ is the $j$th diagonal element of the covariance matrix

$$\hat{\mathbf{V}} = \frac{1}{n}\tilde{\mathbf{M}}\,\hat{\boldsymbol{\Sigma}}\,\tilde{\mathbf{M}}^T.$$

#### 3.4 Desparisified Lasso

**Desparsified Lasso.** The desparsified Lasso (also known as debiased Lasso) [2] is a procedure for statistical inference in high-dimensional linear models that corrects the bias induced by the $\ell_1$ penalty. Consider the linear model $\boldsymbol{y} = \mathbf{X}\boldsymbol{\beta} + \boldsymbol{\varepsilon}$, where $\mathbf{X} \in \mathbb{R}^{n \times p}$ is the design matrix and $\boldsymbol{\varepsilon}$ is a noise vector. Let $\hat{\boldsymbol{\beta}}$ denote the Lasso estimator, which is assumed to be already obtained.

To construct a bias-corrected estimator, let

$$\hat{\boldsymbol{\Sigma}} = \frac{1}{n}\mathbf{X}^T\mathbf{X}$$

denote the empirical Gram matrix, and let $\tilde{\mathbf{M}}$ be an approximation to its inverse obtained via nodewise regression. The desparsified estimator is defined as

$$\hat{\boldsymbol{b}} = \hat{\boldsymbol{\beta}} + \frac{1}{n}\tilde{\mathbf{M}}\mathbf{X}^T\big(\boldsymbol{y} - \mathbf{X}\hat{\boldsymbol{\beta}}\big).$$

This estimator removes the leading bias of the Lasso estimator and admits the asymptotic expansion

$$\sqrt{n}\big(\hat{\boldsymbol{b}} - \boldsymbol{\beta}\big) = \frac{1}{\sqrt{n}}\tilde{\mathbf{M}}\mathbf{X}^T\boldsymbol{\varepsilon} + o_p(1),$$

which implies asymptotic normality under suitable sparsity and regularity conditions. Consequently, each component $\hat{b}_j$ is asymptotically normal, and confidence intervals can be constructed as

$$\hat{b}_j \pm z_{\alpha/2}\sqrt{\hat{\sigma}_j^2},$$

where $\hat{\sigma}_j^2$ is the $j$th diagonal element of the estimated covariance matrix

$$\hat{\mathbf{V}} = \frac{1}{n}\tilde{\mathbf{M}}\,\hat{\boldsymbol{\Sigma}}\,\tilde{\mathbf{M}}^T.$$

The confidence intervals for Poisson and logistic regression can be constructed in a similar manner using the desparsified Lasso framework.

### 4 More real data analysis results

#### 4.1 American gut project

Table S1: Baseline characteristics of the American Gut Project study population stratified by race. Continuous variables are summarized as median (IQR), and categorical variables are summarized as count (%). P-values for continuous and categorical variables were derived from the Wilcoxon rank-sum test and chi-square test, respectively.

| **Variable** | **Overall** | **Asian** | **Caucasian** | **p-value** |
| --- | --- | --- | --- | --- |
| | **N=6781** | **N=304 (4.5%)** | **N=6477 (95.5%)** | |
| **Demographic** | | | | |
| Age, years | 48.00 (25.00) | 34.00 (21.00) | 49.00 (24.00) | $< 0.001$ |
| Female sex | 3633 (53.6%) | 147 (48.4%) | 3486 (53.8%) | 0.070 |
| High school or higher education | 3579 (96.6%) | 171 (96.6%) | 3408 (96.6%) | 1.000 |
| Country of residence (USA) | 5202 (76.9%) | 265 (87.7%) | 4937 (76.4%) | $< 0.001$ |
| **Body measure** | | | | |
| BMI ($kg/m^2$) | 23.10 (5.29) | 21.56 (4.56) | 23.15 (5.38) | $< 0.001$ |
| Height (cm) | 170.00 (15.00) | 165.50 (13.00) | 170.00 (15.00) | $< 0.001$ |
| Weight (kg) | 68.00 (22.00) | 61.00 (17.25) | 69.00 (21.00) | $< 0.001$ |
| **Diet** | | | | |
| Vegetarian diet | 257 (3.8%) | 43 (14.2%) | 214 (3.3%) | $< 0.001$ |
| Daily fiber intake (g/day) | 24.14 (13.67) | 23.85 (9.65) | 24.14 (13.75) | 0.812 |
| Daily calorie intake | 1776.67 (844.18) | 1940.08 (753.26) | 1775.39 (842.43) | 0.623 |
| Daily fruit servings | 2.00 (2.50) | 0.50 (1.25) | 2.00 (2.22) | 0.016 |
| **Lifestyle** | | | | |
| Smoking | 389 (5.8%) | 14 (4.6%) | 375 (5.8%) | 0.454 |
| Alcohol consumption | 5215 (77.4%) | 185 (61.1%) | 5030 (78.1%) | $< 0.001$ |
| Physical activity | 6539 (96.8%) | 287 (94.7%) | 6252 (96.9%) | 0.048 |
| Adequate sleep ($\geq 7$ hours) | 4063 (60.1%) | 155 (51.2%) | 3908 (60.6%) | 0.001 |
| **Diseases** | | | | |
| Diabetes | 98 (1.5%) | 3 (1.0%) | 95 (1.5%) | 0.647 |
| Cardiovascular disease | 142 (3.8%) | 1 (0.6%) | 141 (3.9%) | 0.036 |
| **Drug** | | | | |
| Antibiotic use | 2157 (32.2%) | 108 (36.6%) | 2049 (32.0%) | 0.109 |
| Probiotic use | 2263 (60.1%) | 86 (48.3%) | 2177 (60.7%) | 0.001 |
| **Allergy** | | | | |
| Food allergy | 4094 (60.4%) | 174 (57.2%) | 3920 (60.5%) | 0.278 |
| Seasonal allergies | 2610 (39.4%) | 120 (40.1%) | 2490 (39.3%) | 0.833 |
| **Pet** | | | | |
| Cat ownership | 1858 (27.9%) | 39 (13.1%) | 1819 (28.6%) | $< 0.001$ |
| Dog ownership | 1989 (29.7%) | 38 (12.6%) | 1951 (30.5%) | $< 0.001$ |

#### 4.2 TEDDY study

##### 4.2.1 Confidence interval of microbial effects on lutamic acid decarboxylase autoantibody (GADA)

Table S2: Sample size and # of microbiome genera at each age point, # of cases of IA are given in parenthesis.

| Age in month | Target data (# of cases) | Source data (# of case) | # of genera |
| --- | --- | --- | --- |
| 5 | 164 (85) | 335 (178) | 72 |
| 6 | 178 (90) | 371 (187) | 66 |
| 7 | 178 (89) | 375 (190) | 77 |
| 8 | 184 (92) | 372 (192) | 85 |
| 9 | 181 (90) | 362 (186) | 89 |
| 10 | 162 (81) | 316 (161) | 93 |
| 11 | 159 (79) | 304 (155) | 102 |
| 12 | 160 (79) | 282 (144) | 116 |
| 13 | 155 (78) | 251 (129) | 125 |
| 14 | 147 (73) | 244 (124) | 134 |
| 15 | 146 (73) | 229 (115) | 133 |
| 16 | 135 (68) | 200 (101) | 130 |
| 17 | 133 (69) | 201 (101) | 140 |
| 18 | 134 (68) | 197 (99) | 147 |
| 19 | 122 (62) | 173 (85) | 146 |
| 20 | 114 (58) | 166 (82) | 148 |
| 21 | 113 (57) | 159 (80) | 150 |
| 22 | 113 (58) | 149 (74) | 154 |
| 23 | 107 (55) | 135 (68) | 151 |
| 24 | 107 (54) | 129 (64) | 154 |
| 25 | 95 (48) | 114 (56) | 158 |
| 26 | 95 (49) | 111 (55) | 154 |
| 27 | 91 (46) | 109 (54) | 156 |
| 28 | 80 (41) | 90 (44) | 162 |
| 29 | 75 (38) | 92 (46) | 162 |
| 30 | 71 (36) | 92 (45) | 167 |
| 31 | 72 (37) | 77 (38) | 160 |
| 32 | 61 (31) | 73 (36) | 164 |
| 33 | 57 (29) | 72 (36) | 159 |
| 34 | 52 (26) | 62 (31) | 163 |
| 35 | 44 (21) | 58 (29) | 164 |

Table S3: Point estimate and confidence interval of microbial effects on GADA at age of 5 months. The debiased estimator is denoted as $\hat{b}$. Significant confidence intervals are in bold.

| Microbiome genera | Catl-GLM | | Trans-GLM | | Constrained-GLM | |
|---|---|---|---|---|---|---|
| | $\hat{\beta}$ | $\hat{b}$ | $\hat{\beta}$ | $\hat{b}$ | $\hat{\beta}$ | $\hat{b}$ |
| Hungatella | $1.71e-02$ | $2.63e-01$ | $0.00e+00$ | $2.64e-01$ | $0.00e+00$ | $2.54e-05$ |
| | $(-1.64e-02, 5.43e-01)$ | | $\mathbf{(7.48e-03, 5.21e-01)}$ | | $(-7.97e-03, 8.02e-03)$ | |
| Corynebacterium | $-2.66e-02$ | $-5.94e-01$ | $0.00e+00$ | $-6.53e-01$ | $0.00e+00$ | $2.12e-05$ |
| | $\mathbf{(-9.08e-01, -2.80e-01)}$ | | $\mathbf{(-9.72e-01, -3.35e-01)}$ | | $(-6.22e-03, 6.27e-03)$ | |
| Mycoplasma | $5.57e-05$ | $-4.02e-01$ | $0.00e+00$ | $-3.04e-01$ | $0.00e+00$ | $1.78e-05$ |
| | $\mathbf{(-7.33e-01, -7.09e-02)}$ | | $\mathbf{(-5.69e-01, -3.90e-02)}$ | | $(-5.23e-03, 5.27e-03)$ | |
| Odoribacter | $-4.89e-02$ | $-2.59e-01$ | $0.00e+00$ | $-2.64e-01$ | $0.00e+00$ | $3.09e-05$ |
| | $\mathbf{(-4.56e-01, -6.28e-02)}$ | | $\mathbf{(-5.26e-01, -2.27e-03)}$ | | $(-9.19e-03, 9.25e-03)$ | |
| Cutibacterium | $1.39e-02$ | $2.42e-01$ | $0.00e+00$ | $1.66e-01$ | $0.00e+00$ | $2.82e-05$ |
| | $\mathbf{(4.81e-03, 4.79e-01)}$ | | $(-2.14e-02, 3.54e-01)$ | | $(-8.55e-03, 8.61e-03)$ | |
| Blautia | $-3.49e-03$ | $-1.99e-01$ | $0.00e+00$ | $-2.05e-01$ | $0.00e+00$ | $2.88e-05$ |
| | $(-4.55e-01, 5.65e-02)$ | | $(-4.35e-01, 2.50e-02)$ | | $(-9.85e-03, 9.91e-03)$ | |

Table S4: Point estimate and confidence interval of microbial effects on GADA at age of 6 months. The debiased estimator is denoted as $\hat{b}$. Significant confidence intervals are in bold.

| Microbiome genera | Catl-GLM | | Trans-GLM | | Constrained-GLM | | Naive Lasso | |
|---|---|---|---|---|---|---|---|---|
| | $\hat{\beta}$ | $\hat{b}$ | $\hat{\beta}$ | $\hat{b}$ | $\hat{\beta}$ | $\hat{b}$ | $\hat{\beta}$ | $\hat{b}$ |
| Chryseobacterium | $3.33e-05$ | $-3.83e-01$ | $0.00e+00$ | $-3.70e-01$ | $-2.01e-01$ | $5.60e-04$ | $0.00e+00$ | $-2.80e-01$ |
| | $(-7.94e-01, 2.84e-02)$ | | $\mathbf{(-7.27e-01, -1.31e-02)}$ | | $(-7.86e-03, 8.98e-03)$ | | $\mathbf{(-5.53e-01, -6.68e-03)}$ | |

Table S5: Point estimate and confidence interval of microbial effects on GADA at age of 7 months. The debiased estimator is denoted as $\hat{b}$. Significant confidence intervals are in bold.

| Microbiome genera | Catl-GLM | | Trans-GLM | | Constrained-GLM | | Naive Lasso | |
|---|---|---|---|---|---|---|---|---|
| | $\hat{\beta}$ | $\hat{b}$ | $\hat{\beta}$ | $\hat{b}$ | $\hat{\beta}$ | $\hat{b}$ | $\hat{\beta}$ | $\hat{b}$ |
| Lachnoclostridium | $-6.42e-02$ | $-3.51e-01$ | $0.00e+00$ | $-3.08e-01$ | $0.00e+00$ | $-2.78e-04$ | $-6.48e-02$ | $-2.90e-01$ |
| | $\mathbf{(-6.15e-01, -8.72e-02)}$ | | $\mathbf{(-5.28e-01, -8.80e-02)}$ | | $(-5.08e-03, 4.52e-03)$ | | $\mathbf{(-5.01e-01, -7.86e-02)}$ | |
| Ruminococcus | $9.61e-03$ | $4.79e-01$ | $0.00e+00$ | $4.60e-01$ | $0.00e+00$ | $-1.79e-04$ | $3.37e-02$ | $3.34e-01$ |
| | $\mathbf{(9.86e-02, 8.59e-01)}$ | | $\mathbf{(1.03e-01, 8.18e-01)}$ | | $(-3.20e-03, 2.85e-03)$ | | $\mathbf{(7.28e-02, 5.96e-01)}$ | |
| Clostridium | $2.93e-02$ | $4.22e-01$ | $0.00e+00$ | $4.30e-01$ | $0.00e+00$ | $-2.21e-04$ | $1.12e-01$ | $3.12e-01$ |
| | $\mathbf{(1.38e-01, 7.05e-01)}$ | | $\mathbf{(1.51e-01, 7.10e-01)}$ | | $(-4.01e-03, 3.56e-03)$ | | $\mathbf{(7.93e-02, 5.45e-01)}$ | |
| Faecalitalea | $-1.17e-05$ | $2.72e-01$ | $0.00e+00$ | $2.40e-01$ | $0.00e+00$ | $-2.44e-04$ | $0.00e+00$ | $1.98e-01$ |
| | $\mathbf{(4.41e-03, 5.40e-01)}$ | | $\mathbf{(1.17e-02, 4.69e-01)}$ | | $(-4.41e-03, 3.92e-03)$ | | $(-2.83e-02, 4.25e-01)$ | |
| Paenibacillus | $-1.17e-05$ | $7.10e-01$ | $0.00e+00$ | $5.94e-01$ | $0.00e+00$ | $-1.36e-04$ | $0.00e+00$ | $2.63e-01$ |
| | $\mathbf{(8.33e-02, 1.34e+00)}$ | | $\mathbf{(5.66e-02, 1.13e+00)}$ | | $(-2.42e-03, 2.15e-03)$ | | $(-2.30e-02, 5.49e-01)$ | |
| Campylobacter | $-1.17e-05$ | $-4.25e-01$ | $0.00e+00$ | $-3.97e-01$ | $0.00e+00$ | $-1.63e-04$ | $0.00e+00$ | $-3.25e-01$ |
| | $\mathbf{(-8.18e-01, -3.23e-02)}$ | | $\mathbf{(-7.22e-01, -7.08e-02)}$ | | $(-2.97e-03, 2.64e-03)$ | | $\mathbf{(-6.00e-01, -4.92e-02)}$ | |
| Butyrivibrio | $-1.17e-05$ | $2.49e-01$ | $0.00e+00$ | $2.37e-01$ | $0.00e+00$ | $-2.31e-04$ | $0.00e+00$ | $2.61e-01$ |
| | $(-5.53e-02, 5.54e-01)$ | | $(-4.44e-02, 5.18e-01)$ | | $(-4.11e-03, 3.65e-03)$ | | $\mathbf{(8.44e-03, 5.13e-01)}$ | |
| Leclercia | $-1.03e-02$ | $-2.77e-01$ | $0.00e+00$ | $-3.40e-01$ | $0.00e+00$ | $-2.49e-04$ | $-6.40e-02$ | $-3.17e-01$ |
| | $(-5.90e-01, 3.54e-02)$ | | $(-7.32e-01, 5.24e-02)$ | | $(-4.44e-03, 3.95e-03)$ | | $\mathbf{(-5.77e-01, -5.64e-02)}$ | |
| Intestinibaculum | $-3.46e-02$ | $-8.10e-02$ | $0.00e+00$ | $-8.81e-02$ | $0.00e+00$ | $-5.51e-03$ | $-5.12e-02$ | $-1.75e-01$ |
| | $(-3.61e-01, 1.99e-01)$ | | $(-4.22e-01, 2.46e-01)$ | | $\mathbf{(-1.03e-02, -6.77e-04)}$ | | $(-3.93e-01, 4.31e-02)$ | |

Table S6: Point estimate and confidence interval of microbial effects on GADA at age of 8 months. The debiased estimator is denoted as $\hat{b}$. Significant confidence intervals are in bold.

| Microbiome genera | Catl-GLM | | Trans-GLM | | Constrained-GLM | | Naive Lasso | |
|---|---|---|---|---|---|---|---|---|
| | $\hat{\beta}$ | $\hat{b}$ | $\hat{\beta}$ | $\hat{b}$ | $\hat{\beta}$ | $\hat{b}$ | $\hat{\beta}$ | $\hat{b}$ |
| Lachnoclostridium | $2.67e-05$ | $-3.36e-01$ | $0.00e+00$ | $-3.18e-01$ | $0.00e+00$ | $6.39e-03$ | $0.00e+00$ | $-2.66e-01$ |
| | $\mathbf{(-6.35e-01, -3.65e-02)}$ | | $\mathbf{(-5.97e-01, -3.97e-02)}$ | | $(-1.57e-02, 2.85e-02)$ | | $\mathbf{(-4.85e-01, -4.65e-02)}$ | |
| Pseudobutyrivibrio | $2.67e-05$ | $-3.09e-01$ | $0.00e+00$ | $-2.20e-01$ | $0.00e+00$ | $5.12e-03$ | $0.00e+00$ | $-2.06e-01$ |
| | $(-6.37e-01, 1.89e-02)$ | | $\mathbf{(-4.32e-01, -7.28e-03)}$ | | $(-1.25e-02, 2.28e-02)$ | | $(-4.45e-01, 3.33e-02)$ | |
| Hungatella | $2.67e-05$ | $3.85e-01$ | $0.00e+00$ | $3.13e-01$ | $0.00e+00$ | $6.62e-03$ | $0.00e+00$ | $2.58e-01$ |
| | $\mathbf{(7.12e-02, 6.98e-01)}$ | | $\mathbf{(4.10e-02, 5.86e-01)}$ | | $(-1.62e-02, 2.95e-02)$ | | $\mathbf{(3.68e-02, 4.80e-01)}$ | |
| Mastadenovirus | $5.56e-02$ | $1.43e-01$ | $0.00e+00$ | $1.15e-01$ | $0.00e+00$ | $1.64e-02$ | $5.55e-02$ | $1.22e-01$ |
| | $(-4.45e-02, 3.30e-01)$ | | $(-2.62e-04, 2.29e-01)$ | | $(-2.71e-02, 5.98e-02)$ | | $\mathbf{(9.71e-03, 2.35e-01)}$ | |

Table S7: Point estimate and confidence interval of microbial effects on GADA at age of 9 months. The debiased estimator is denoted as $\hat{b}$. Significant confidence intervals are in bold.

| Microbiome genera | Catl-GLM | | Trans-GLM | | Constrained-GLM | | Naive Lasso | |
|---|---|---|---|---|---|---|---|---|
| | $\hat{\beta}$ | $\hat{b}$ | $\hat{\beta}$ | $\hat{b}$ | $\hat{\beta}$ | $\hat{b}$ | $\hat{\beta}$ | $\hat{b}$ |
| Oscillibacter | $-3.28e-05$ | $-2.76e-01$ | $0.00e+00$ | $-2.37e-01$ | $0.00e+00$ | $1.83e-04$ | $-1.36e-02$ | $-3.01e-01$ |
| | $(-5.74e-01, 2.23e-02)$ | | $\mathbf{(-4.69e-01, -4.89e-03)}$ | | $(-1.28e-02, 1.32e-02)$ | | $\mathbf{(-5.88e-01, -1.31e-02)}$ | |
| Mogibacterium | $9.57e-02$ | $2.86e-01$ | $4.79e-02$ | $2.47e-01$ | $0.00e+00$ | $1.72e-04$ | $3.20e-02$ | $2.30e-01$ |
| | $\mathbf{(2.78e-02, 5.43e-01)}$ | | $\mathbf{(1.79e-02, 4.77e-01)}$ | | $(-1.20e-02, 1.24e-02)$ | | $(-2.26e-02, 4.83e-01)$ | |
| Pseudomonas | $-3.28e-05$ | $6.28e-01$ | $0.00e+00$ | $5.56e-01$ | $0.00e+00$ | $1.04e-04$ | $0.00e+00$ | $3.29e-01$ |
| | $\mathbf{(1.70e-02, 1.24e+00)}$ | | $\mathbf{(2.77e-02, 1.08e+00)}$ | | $(-6.98e-03, 7.19e-03)$ | | $(-1.07e-01, 7.66e-01)$ | |
| Dysosmobacter | $-3.28e-05$ | $2.98e-01$ | $0.00e+00$ | $2.23e-01$ | $0.00e+00$ | $1.94e-04$ | $0.00e+00$ | $2.48e-01$ |
| | $\mathbf{(4.69e-03, 5.92e-01)}$ | | $(-1.75e-02, 4.64e-01)$ | | $(-1.36e-02, 1.40e-02)$ | | $(-3.87e-02, 5.36e-01)$ | |
| Eggerthella | $-4.07e-02$ | $-3.03e-02$ | $0.00e+00$ | $-3.34e-02$ | $0.00e+00$ | $-2.82e-02$ | $-2.80e-02$ | $-2.15e-02$ |
| | $(-2.06e-01, 1.45e-01)$ | | $(-2.02e-01, 1.35e-01)$ | | $\mathbf{(-5.08e-02, -5.65e-03)}$ | | $(-2.00e-01, 1.57e-01)$ | |

Table S8: Point estimate and confidence interval of microbial effects on GADA at age of 10 months. The debiased estimator is denoted as $\hat{b}$. Significant confidence intervals are in bold.

| Microbiome genera | Catl-GLM | | Trans-GLM | | Constrained-GLM | | Naive Lasso | |
|---|---|---|---|---|---|---|---|---|
| | $\hat{\beta}$ | $\hat{b}$ | $\hat{\beta}$ | $\hat{b}$ | $\hat{\beta}$ | $\hat{b}$ | $\hat{\beta}$ | $\hat{b}$ |
| Dysosmobacter | $-1.83e-06$ | $4.21e-01$ | $0.00e+00$ | $2.91e-01$ | $0.00e+00$ | $1.22e-05$ | $0.00e+00$ | $2.79e-01$ |
| | $\mathbf{(7.15e-02, 7.71e-01)}$ | | $\mathbf{(1.96e-02, 5.62e-01)}$ | | $(-8.33e-03, 8.35e-03)$ | | $\mathbf{(2.84e-03, 5.54e-01)}$ | |
| Mogibacterium | $2.03e-02$ | $3.52e-01$ | $0.00e+00$ | $2.60e-01$ | $0.00e+00$ | $9.80e-06$ | $5.65e-02$ | $3.03e-01$ |
| | $(-2.13e-02, 7.26e-01)$ | | $\mathbf{(1.37e-02, 5.06e-01)}$ | | $(-7.05e-03, 7.07e-03)$ | | $\mathbf{(2.71e-02, 5.79e-01)}$ | |
| Paenibacillus | $-1.83e-06$ | $-7.79e-01$ | $0.00e+00$ | $-6.14e-01$ | $0.00e+00$ | $4.22e-06$ | $0.00e+00$ | $-3.69e-01$ |
| | $\mathbf{(-1.54e+00, -1.41e-02)}$ | | $\mathbf{(-1.18e+00, -4.52e-02)}$ | | $(-3.01e-03, 3.02e-03)$ | | $(-7.44e-01, 7.00e-03)$ | |
| Listeria | $-1.83e-06$ | $-6.90e-01$ | $0.00e+00$ | $-6.36e-01$ | $0.00e+00$ | $5.45e-06$ | $0.00e+00$ | $-2.92e-01$ |
| | $\mathbf{(-1.38e+00, -1.68e-03)}$ | | $\mathbf{(-1.22e+00, -5.49e-02)}$ | | $(-4.53e-03, 4.54e-03)$ | | $(-6.88e-01, 1.05e-01)$ | |
| Gordonibacter | $-6.19e-02$ | $-2.56e-01$ | $0.00e+00$ | $-2.87e-01$ | $0.00e+00$ | $1.73e-05$ | $-4.03e-02$ | $-2.08e-01$ |
| | $(-5.67e-01, 5.49e-02)$ | | $\mathbf{(-5.59e-01, -1.39e-02)}$ | | $(-1.19e-02, 1.19e-02)$ | | $(-4.34e-01, 1.84e-02)$ | |
| Selenomonas | $-1.83e-06$ | $-5.38e-01$ | $0.00e+00$ | $-6.43e-01$ | $0.00e+00$ | $7.62e-06$ | $0.00e+00$ | $-3.92e-01$ |
| | $(-1.18e+00, 1.07e-01)$ | | $(-1.32e+00, 3.51e-02)$ | | $(-5.41e-03, 5.42e-03)$ | | $\mathbf{(-7.21e-01, -6.28e-02)}$ | |

Table S9: Point estimate and confidence interval of microbial effects on GADA at age of 11 months. The debiased estimator is denoted as $\hat{b}$. Significant confidence intervals are in bold.

| Microbiome genera | Catl-GLM | | Trans-GLM | | Constrained-GLM | | Naive Lasso | |
|---|---|---|---|---|---|---|---|---|
| | $\hat{\beta}$ | $\hat{b}$ | $\hat{\beta}$ | $\hat{b}$ | $\hat{\beta}$ | $\hat{b}$ | $\hat{\beta}$ | $\hat{b}$ |
| Mogibacterium | $5.76e-02$ | $3.26e-01$ | $8.28e-02$ | $3.55e-01$ | $0.00e+00$ | $-1.80e-05$ | $1.16e-02$ | $3.10e-01$ |
| | $(-6.48e-04, 6.53e-01)$ | | $\boldsymbol{(4.14e-02, 6.69e-01)}$ | | $(-3.89e-03, 3.85e-03)$ | | $\boldsymbol{(2.57e-02, 5.94e-01)}$ | |
| Shewanella | $7.58e-05$ | $8.65e-01$ | $0.00e+00$ | $7.35e-01$ | $0.00e+00$ | $-7.31e-06$ | $0.00e+00$ | $5.61e-01$ |
| | $\boldsymbol{(4.81e-02, 1.68e+00)}$ | | $\boldsymbol{(1.17e-01, 1.35e+00)}$ | | $(-1.58e-03, 1.57e-03)$ | | $\boldsymbol{(1.42e-01, 9.80e-01)}$ | |
| Pseudomonas | $7.58e-05$ | $1.37e+00$ | $0.00e+00$ | $2.77e+00$ | $0.00e+00$ | $-9.00e-06$ | $0.00e+00$ | $4.03e-01$ |
| | $(-1.04e+00, 3.77e+00)$ | | $(-9.61e-01, 6.50e+00)$ | | $(-1.97e-03, 1.95e-03)$ | | $\boldsymbol{(2.59e-02, 7.80e-01)}$ | |
| Chryseobacterium | $7.58e-05$ | $6.54e-01$ | $0.00e+00$ | $8.99e-01$ | $0.00e+00$ | $-7.72e-06$ | $0.00e+00$ | $4.44e-01$ |
| | $(-5.15e-01, 1.82e+00)$ | | $(-4.86e-01, 2.28e+00)$ | | $(-1.65e-03, 1.63e-03)$ | | $\boldsymbol{(7.49e-02, 8.13e-01)}$ | |
| Treponema | $7.58e-05$ | $5.18e-01$ | $0.00e+00$ | $5.00e-01$ | $0.00e+00$ | $-7.89e-06$ | $0.00e+00$ | $3.91e-01$ |
| | $(-2.67e-01, 1.30e+00)$ | | $(-1.92e-01, 1.19e+00)$ | | $(-1.64e-03, 1.62e-03)$ | | $\boldsymbol{(4.03e-02, 7.42e-01)}$ | |

Table S10: Point estimate and confidence interval of microbial effects on GADA at age of 12 months. The debiased estimator is denoted as $\hat{b}$. Significant confidence intervals are in bold.

| Microbiome genera | Catl-GLM | | Trans-GLM | | Constrained-GLM | | Naive Lasso | |
|---|---|---|---|---|---|---|---|---|
| | $\hat{\beta}$ | $\hat{b}$ | $\hat{\beta}$ | $\hat{b}$ | $\hat{\beta}$ | $\hat{b}$ | $\hat{\beta}$ | $\hat{b}$ |
| Acidaminococcus | $-2.67e-02$ | $-4.24e-01$ | $-1.11e-01$ | $-3.57e-01$ | $0.00e+00$ | $3.70e-05$ | $-8.59e-03$ | $-3.06e-01$ |
| | $(-8.64e-01, 1.51e-02)$ | | $\boldsymbol{(-6.66e-01, -4.81e-02)}$ | | $(-1.85e-04, 2.59e-04)$ | | $\boldsymbol{(-5.89e-01, -2.33e-02)}$ | |
| Prevotella | $3.03e-06$ | $3.18e-01$ | $0.00e+00$ | $4.61e-01$ | $0.00e+00$ | $4.79e-05$ | $0.00e+00$ | $2.24e-01$ |
| | $(-3.99e-02, 6.75e-01)$ | | $\boldsymbol{(1.34e-02, 9.10e-01)}$ | | $(-2.38e-04, 3.33e-04)$ | | $(-3.42e-02, 4.83e-01)$ | |
| Butyricimonas | $-1.51e-02$ | $-2.71e-01$ | $0.00e+00$ | $-2.93e-01$ | $0.00e+00$ | $-7.00e-03$ | $0.00e+00$ | $-2.38e-01$ |
| | $(-5.44e-01, 2.54e-03)$ | | $\boldsymbol{(-5.63e-01, -2.21e-02)}$ | | $\boldsymbol{(-7.39e-03, -6.61e-03)}$ | | $\boldsymbol{(-4.68e-01, -7.45e-03)}$ | |
| Herbinix | $3.03e-06$ | $7.49e-01$ | $0.00e+00$ | $-1.16e+00$ | $0.00e+00$ | $2.81e-05$ | $0.00e+00$ | $3.49e-01$ |
| | $(-3.02e-01, 1.80e+00)$ | | $(-4.96e+00, 2.64e+00)$ | | $(-1.40e-04, 1.96e-04)$ | | $\boldsymbol{(6.21e-02, 6.35e-01)}$ | |
| Homo | $3.03e-06$ | $5.69e-01$ | $0.00e+00$ | $1.09e+00$ | $0.00e+00$ | $1.47e-05$ | $0.00e+00$ | $3.98e-01$ |
| | $(-9.52e-01, 2.09e+00)$ | | $(-3.23e-01, 2.50e+00)$ | | $(-7.22e-05, 1.02e-04)$ | | $\boldsymbol{(3.55e-02, 7.61e-01)}$ | |
| Collinsella | $2.29e-02$ | $7.87e-02$ | $2.79e-02$ | $1.56e-01$ | $0.00e+00$ | $1.22e-03$ | $4.38e-02$ | $1.14e-01$ |
| | $(-1.63e-01, 3.20e-01)$ | | $(-1.32e-02, 3.25e-01)$ | | $\boldsymbol{(6.70e-04, 1.77e-03)}$ | | $(-2.23e-02, 2.50e-01)$ | |
| Akkermansia | $1.49e-02$ | $6.62e-02$ | $2.28e-02$ | $9.76e-02$ | $0.00e+00$ | $6.05e-03$ | $3.71e-02$ | $8.16e-02$ |
| | $(-5.67e-02, 1.89e-01)$ | | $(-3.90e-02, 2.34e-01)$ | | $\boldsymbol{(5.42e-03, 6.69e-03)}$ | | $(-2.94e-02, 1.93e-01)$ | |

Table S11: Point estimate and confidence interval of microbial effects on GADA at age of 13 months. The debiased estimator is denoted as $\hat{b}$. Significant confidence intervals are in bold.

| Microbiome genera | Catl-GLM | | Trans-GLM | | Constrained-GLM | | Naive Lasso | |
|---|---|---|---|---|---|---|---|---|
| | $\hat{\beta}$ | $\hat{b}$ | $\hat{\beta}$ | $\hat{b}$ | $\hat{\beta}$ | $\hat{b}$ | $\hat{\beta}$ | $\hat{b}$ |
| Anaerostipes | $-6.72e-02$ | $-2.99e-01$ | $0.00e+00$ | $-2.77e-01$ | $0.00e+00$ | $9.36e-05$ | $-5.52e-02$ | $-3.48e-01$ |
| | $\boldsymbol{(-5.54e-01, -4.46e-02)}$ | | $\boldsymbol{(-4.97e-01, -5.75e-02)}$ | | $(-5.19e-03, 5.38e-03)$ | | $\boldsymbol{(-5.97e-01, -9.86e-02)}$ | |
| Flintibacter | $1.99e-05$ | $-3.47e-01$ | $0.00e+00$ | $-4.77e-01$ | $0.00e+00$ | $6.16e-05$ | $0.00e+00$ | $-3.59e-01$ |
| | $(-9.64e-01, 2.69e-01)$ | | $\boldsymbol{(-9.47e-01, -7.57e-03)}$ | | $(-3.41e-03, 3.53e-03)$ | | $\boldsymbol{(-7.10e-01, -7.75e-03)}$ | |
| Acidaminococcus | $1.99e-05$ | $-4.46e-01$ | $0.00e+00$ | $-3.56e-01$ | $0.00e+00$ | $7.81e-05$ | $0.00e+00$ | $-2.89e-01$ |
| | $\boldsymbol{(-8.39e-01, -5.32e-02)}$ | | $\boldsymbol{(-6.95e-01, -1.79e-02)}$ | | $(-4.31e-03, 4.47e-03)$ | | $(-5.82e-01, 5.15e-03)$ | |
| Akkermansia | $5.79e-02$ | $1.29e-01$ | $0.00e+00$ | $1.18e-01$ | $0.00e+00$ | $6.36e-03$ | $7.15e-02$ | $1.37e-01$ |
| | $(-2.70e-02, 2.84e-01)$ | | $\boldsymbol{(7.95e-03, 2.28e-01)}$ | | $(-4.29e-03, 1.70e-02)$ | | $\boldsymbol{(1.60e-02, 2.57e-01)}$ | |
| Burkholderia | $1.99e-05$ | $8.42e-01$ | $0.00e+00$ | $8.95e-01$ | $0.00e+00$ | $3.42e-05$ | $0.00e+00$ | $5.93e-01$ |
| | $(-1.26e-01, 1.81e+00)$ | | $\boldsymbol{(6.33e-02, 1.73e+00)}$ | | $(-1.91e-03, 1.98e-03)$ | | $\boldsymbol{(1.49e-01, 1.04e+00)}$ | |
| Homo | $1.99e-05$ | $1.50e+00$ | $0.00e+00$ | $-1.44e+00$ | $0.00e+00$ | $2.84e-05$ | $0.00e+00$ | $4.96e-01$ |
| | $(-1.41e-01, 3.15e+00)$ | | $(-3.83e+00, 9.37e-01)$ | | $(-1.59e-03, 1.65e-03)$ | | $\boldsymbol{(1.05e-01, 8.88e-01)}$ | |

Table S12: Point estimate and confidence interval of microbial effects on GADA at age of 14 months. The debiased estimator is denoted as $\hat{b}$. Significant confidence intervals are in bold.

| Microbiome genera | Catl-GLM | | Trans-GLM | | Constrained-GLM | | Naive Lasso | |
|---|---|---|---|---|---|---|---|---|
| | $\hat{\beta}$ | $\hat{b}$ | $\hat{\beta}$ | $\hat{b}$ | $\hat{\beta}$ | $\hat{b}$ | $\hat{\beta}$ | $\hat{b}$ |
| Morganella | $-3.58e-03$ | $-4.35e-01$ | $-1.09e-01$ | $-3.56e-01$ | $0.00e+00$ | $6.41e-04$ | $0.00e+00$ | $-3.98e-01$ |
| | $\mathbf{(-7.78e-01, -9.22e-02)}$ | | $\mathbf{(-6.42e-01, -6.95e-02)}$ | | $(-3.62e-03, 4.91e-03)$ | | $\mathbf{(-7.33e-01, -6.23e-02)}$ | |
| Pedobacter | $-4.13e-05$ | $-6.59e-01$ | $0.00e+00$ | $-1.16e+00$ | $0.00e+00$ | $3.79e-04$ | $0.00e+00$ | $-3.95e-01$ |
| | $(-1.69e+00, 3.75e-01)$ | | $\mathbf{(-2.27e+00, -4.28e-02)}$ | | $(-2.14e-03, 2.90e-03)$ | | $(-8.40e-01, 4.89e-02)$ | |
| Skunavirus | $9.13e-02$ | $1.78e-01$ | $9.18e-02$ | $2.05e-01$ | $0.00e+00$ | $5.16e-03$ | $1.08e-01$ | $2.05e-01$ |
| | $(-4.61e-03, 3.60e-01)$ | | $\mathbf{(5.30e-02, 3.58e-01)}$ | | $(-7.53e-03, 1.78e-02)$ | | $\mathbf{(6.43e-02, 3.46e-01)}$ | |
| Megamonas | $-4.13e-05$ | $3.79e-01$ | $6.56e-02$ | $5.42e-01$ | $0.00e+00$ | $6.79e-04$ | $0.00e+00$ | $3.83e-01$ |
| | $(-1.89e-03, 7.59e-01)$ | | $(-6.64e-03, 1.09e+00)$ | | $(-3.83e-03, 5.19e-03)$ | | $\mathbf{(4.97e-02, 7.17e-01)}$ | |
| Raoultella | $-4.13e-05$ | $1.64e-01$ | $2.34e-02$ | $2.37e-01$ | $0.00e+00$ | $7.93e-04$ | $0.00e+00$ | $3.65e-01$ |
| | $(-2.43e-01, 5.71e-01)$ | | $(-1.45e-01, 6.19e-01)$ | | $(-4.49e-03, 6.07e-03)$ | | $\mathbf{(7.02e-04, 7.29e-01)}$ | |
| Barnesiella | $-4.13e-05$ | $1.52e-01$ | $9.54e-03$ | $2.03e-01$ | $0.00e+00$ | $1.39e-03$ | $0.00e+00$ | $2.50e-01$ |
| | $(-9.93e-02, 4.03e-01)$ | | $(-2.54e-02, 4.31e-01)$ | | $(-7.86e-03, 1.06e-02)$ | | $\mathbf{(1.06e-02, 4.89e-01)}$ | |
| Fusobacterium | $-4.13e-05$ | $6.01e-01$ | $0.00e+00$ | $9.11e-01$ | $0.00e+00$ | $3.60e-04$ | $0.00e+00$ | $4.77e-01$ |
| | $(-4.35e-01, 1.64e+00)$ | | $(-1.84e-01, 2.01e+00)$ | | $(-2.03e-03, 2.75e-03)$ | | $\mathbf{(2.35e-02, 9.31e-01)}$ | |

Table S13: Point estimate and confidence interval of microbial effects on GADA at age of 15 months. The debiased estimator is denoted as $\hat{b}$. Significant confidence intervals are in bold.

| Microbiome genera | Catl-GLM | | Trans-GLM | | Constrained-GLM | | Naive Lasso | |
|---|---|---|---|---|---|---|---|---|
| | $\hat{\beta}$ | $\hat{b}$ | $\hat{\beta}$ | $\hat{b}$ | $\hat{\beta}$ | $\hat{b}$ | $\hat{\beta}$ | $\hat{b}$ |
| Sphingobacterium | $-2.50e-05$ | $1.24e+00$ | $0.00e+00$ | $6.16e-01$ | $0.00e+00$ | $8.47e-05$ | $0.00e+00$ | $6.34e-01$ |
| | $\mathbf{(2.63e-01, 2.22e+00)}$ | | $\mathbf{(1.28e-01, 1.10e+00)}$ | | $(-1.40e-03, 1.57e-03)$ | | $\mathbf{(1.80e-01, 1.09e+00)}$ | |
| Akkermansia | $6.34e-02$ | $1.19e-01$ | $0.00e+00$ | $1.10e-01$ | $0.00e+00$ | $3.63e-03$ | $7.56e-02$ | $1.34e-01$ |
| | $(-2.64e-02, 2.64e-01)$ | | $(-7.52e-03, 2.28e-01)$ | | $(-3.83e-03, 1.11e-02)$ | | $\mathbf{(7.28e-03, 2.62e-01)}$ | |

Table S14: Point estimate and confidence interval of microbial effects on GADA at age of 16 months. The debiased estimator is denoted as $\hat{b}$. Significant confidence intervals are in bold.

| Microbiome genera | Catl-GLM | | Trans-GLM | | Constrained-GLM | | Naive Lasso | |
|---|---|---|---|---|---|---|---|---|
| | $\hat{\beta}$ | $\hat{b}$ | $\hat{\beta}$ | $\hat{b}$ | $\hat{\beta}$ | $\hat{b}$ | $\hat{\beta}$ | $\hat{b}$ |
| Acidaminococcus | $2.74e-05$ | $-3.81e-01$ | $0.00e+00$ | $-4.26e-01$ | $0.00e+00$ | $4.75e-04$ | $0.00e+00$ | $-2.03e-01$ |
| | $(-8.16e-01, 5.45e-02)$ | | $\mathbf{(-8.49e-01, -2.52e-03)}$ | | $(-8.69e-03, 9.64e-03)$ | | $(-5.16e-01, 1.10e-01)$ | |
| Mycobacterium | $2.74e-05$ | $5.16e-01$ | $0.00e+00$ | $6.60e-01$ | $0.00e+00$ | $2.91e-04$ | $0.00e+00$ | $6.92e-01$ |
| | $(-1.42e-01, 1.17e+00)$ | | $\mathbf{(4.78e-02, 1.27e+00)}$ | | $(-5.31e-03, 5.89e-03)$ | | $\mathbf{(1.99e-01, 1.18e+00)}$ | |
| Neisseria | $2.74e-05$ | $8.40e-01$ | $1.24e-01$ | $7.36e-01$ | $0.00e+00$ | $3.03e-04$ | $0.00e+00$ | $7.06e-01$ |
| | $\mathbf{(3.13e-01, 1.37e+00)}$ | | $\mathbf{(1.88e-01, 1.28e+00)}$ | | $(-5.53e-03, 6.14e-03)$ | | $\mathbf{(2.77e-01, 1.14e+00)}$ | |
| Clostridioides | $2.74e-05$ | $-6.95e-01$ | $0.00e+00$ | $-5.14e-01$ | $0.00e+00$ | $2.43e-04$ | $0.00e+00$ | $-3.44e-01$ |
| | $\mathbf{(-1.37e+00, -1.53e-02)}$ | | $(-1.09e+00, 6.40e-02)$ | | $(-4.44e-03, 4.92e-03)$ | | $(-8.44e-01, 1.55e-01)$ | |
| Bradyrhizobium | $2.74e-05$ | $8.98e-01$ | $0.00e+00$ | $1.07e+00$ | $0.00e+00$ | $2.44e-04$ | $0.00e+00$ | $6.38e-01$ |
| | $(-2.14e-01, 2.01e+00)$ | | $(-1.59e-01, 2.29e+00)$ | | $(-4.42e-03, 4.91e-03)$ | | $\mathbf{(1.87e-01, 1.09e+00)}$ | |

Table S15: Point estimate and confidence interval of microbial effects on GADA at age of 17 months. The debiased estimator is denoted as $\hat{b}$. Significant confidence intervals are in bold.

| Microbiome genera | Catl-GLM | | Trans-GLM | | Constrained-GLM | | Naive Lasso | |
|---|---|---|---|---|---|---|---|---|
| | $\hat{\beta}$ | $\hat{b}$ | $\hat{\beta}$ | $\hat{b}$ | $\hat{\beta}$ | $\hat{b}$ | $\hat{\beta}$ | $\hat{b}$ |
| Faecalibacterium | $-5.36e-02$ | $-3.41e-01$ | $0.00e+00$ | $-3.54e-01$ | $0.00e+00$ | $7.94e-04$ | $0.00e+00$ | $-2.11e-01$ |
| | $(-7.57e-01, 7.49e-02)$ | | $\mathbf{(-6.89e-01, -1.90e-02)}$ | | $(-1.74e-02, 1.90e-02)$ | | $(-4.39e-01, 1.74e-02)$ | |
| Lysinibacillus | $-1.72e-05$ | $1.51e+00$ | $0.00e+00$ | $1.56e+00$ | $0.00e+00$ | $1.98e-04$ | $0.00e+00$ | $6.14e-01$ |
| | $\mathbf{(1.39e-01, 2.88e+00)}$ | | $\mathbf{(1.41e-01, 2.97e+00)}$ | | $(-4.41e-03, 4.81e-03)$ | | $\mathbf{(1.55e-01, 1.07e+00)}$ | |
| Pantoea | $-1.72e-05$ | $6.28e-01$ | $0.00e+00$ | $5.34e-01$ | $0.00e+00$ | $2.39e-04$ | $0.00e+00$ | $4.76e-01$ |
| | $(-1.83e-01, 1.44e+00)$ | | $\mathbf{(2.07e-02, 1.05e+00)}$ | | $(-5.24e-03, 5.71e-03)$ | | $\mathbf{(1.34e-02, 9.38e-01)}$ | |
| Butyricimonas | $-2.28e-02$ | $-3.45e-01$ | $0.00e+00$ | $-3.00e-01$ | $0.00e+00$ | $8.02e-04$ | $0.00e+00$ | $-2.63e-01$ |
| | $\mathbf{(-6.56e-01, -3.33e-02)}$ | | $\mathbf{(-5.79e-01, -2.01e-02)}$ | | $(-1.76e-02, 1.92e-02)$ | | $\mathbf{(-5.22e-01, -4.08e-03)}$ | |
| Skunavirus | $9.04e-02$ | $2.31e-01$ | $0.00e+00$ | $1.77e-01$ | $0.00e+00$ | $1.08e-02$ | $1.08e-01$ | $1.82e-01$ |
| | $\mathbf{(4.14e-02, 4.21e-01)}$ | | $\mathbf{(2.60e-02, 3.28e-01)}$ | | $(-1.72e-02, 3.87e-02)$ | | $\mathbf{(4.41e-02, 3.21e-01)}$ | |
| Anaerotignum | $-1.72e-05$ | $4.61e-01$ | $0.00e+00$ | $9.01e-01$ | $0.00e+00$ | $2.57e-04$ | $0.00e+00$ | $4.51e-01$ |
| | $(-1.52e-01, 1.07e+00)$ | | $(-2.90e-01, 2.09e+00)$ | | $(-5.63e-03, 6.15e-03)$ | | $\mathbf{(3.97e-02, 8.63e-01)}$ | |
| Mycobacterium | $-1.72e-05$ | $3.79e-01$ | $0.00e+00$ | $6.26e-01$ | $0.00e+00$ | $3.06e-04$ | $0.00e+00$ | $5.36e-01$ |
| | $(-1.82e-01, 9.41e-01)$ | | $(-7.26e-02, 1.32e+00)$ | | $(-6.71e-03, 7.32e-03)$ | | $\mathbf{(8.98e-02, 9.82e-01)}$ | |
| Pseudoalteromonas | $-1.72e-05$ | $7.20e-01$ | $0.00e+00$ | $6.84e-01$ | $0.00e+00$ | $1.57e-04$ | $0.00e+00$ | $4.93e-01$ |
| | $(-6.91e-01, 2.13e+00)$ | | $(-2.36e-01, 1.60e+00)$ | | $(-3.45e-03, 3.77e-03)$ | | $\mathbf{(2.87e-02, 9.58e-01)}$ | |
| Neisseria | $-1.72e-05$ | $2.22e-01$ | $0.00e+00$ | $4.53e-01$ | $0.00e+00$ | $3.03e-04$ | $0.00e+00$ | $4.46e-01$ |
| | $(-7.90e-01, 1.23e+00)$ | | $(-3.32e-02, 9.40e-01)$ | | $(-6.65e-03, 7.25e-03)$ | | $\mathbf{(2.75e-03, 8.88e-01)}$ | |
| Flavobacterium | $-1.72e-05$ | $7.45e-01$ | $0.00e+00$ | $4.85e-01$ | $0.00e+00$ | $1.61e-04$ | $0.00e+00$ | $5.63e-01$ |
| | $(-6.55e-01, 2.15e+00)$ | | $(-2.35e-01, 1.21e+00)$ | | $(-3.53e-03, 3.85e-03)$ | | $\mathbf{(3.72e-02, 1.09e+00)}$ | |
| Sphingobacterium | $-1.72e-05$ | $6.97e-01$ | $0.00e+00$ | $6.88e-01$ | $0.00e+00$ | $1.84e-04$ | $0.00e+00$ | $5.20e-01$ |
| | $(-4.57e-01, 1.85e+00)$ | | $(-3.08e-01, 1.68e+00)$ | | $(-4.03e-03, 4.40e-03)$ | | $\mathbf{(1.04e-02, 1.03e+00)}$ | |

Table S16: Point estimate and confidence interval of microbial effects on GADA at age of 18 months. The debiased estimator is denoted as $\hat{b}$. Significant confidence intervals are in bold.

| Microbiome genera | Catl-GLM | | Trans-GLM | | Constrained-GLM | | Naive Lasso | |
|---|---|---|---|---|---|---|---|---|
| | $\hat{\beta}$ | $\hat{b}$ | $\hat{\beta}$ | $\hat{b}$ | $\hat{\beta}$ | $\hat{b}$ | $\hat{\beta}$ | $\hat{b}$ |
| Virgibacillus | $-2.02e-05$ | $-8.76e-01$ | $0.00e+00$ | $-1.27e+00$ | $0.00e+00$ | $3.61e-03$ | $0.00e+00$ | $-4.43e-01$ |
| | $(-2.10e+00, 3.46e-01)$ | | $\mathbf{(-2.53e+00, -2.15e-04)}$ | | $(-4.37e-03, 1.16e-02)$ | | $\mathbf{(-8.55e-01, -3.12e-02)}$ | |
| Lysinibacillus | $-2.02e-05$ | $2.91e+00$ | $0.00e+00$ | $1.37e+00$ | $0.00e+00$ | $3.53e-03$ | $0.00e+00$ | $7.88e-02$ |
| | $(-1.79e-01, 6.01e+00)$ | | $\mathbf{(1.75e-01, 2.56e+00)}$ | | $(-4.27e-03, 1.13e-02)$ | | $(-3.29e-01, 4.86e-01)$ | |
| Corynebacterium | $-2.02e-05$ | $-5.51e-01$ | $0.00e+00$ | $-8.25e-01$ | $0.00e+00$ | $4.93e-03$ | $0.00e+00$ | $-4.52e-01$ |
| | $\mathbf{(-1.09e+00, -1.13e-02)}$ | | $\mathbf{(-1.48e+00, -1.75e-01)}$ | | $(-5.98e-03, 1.58e-02)$ | | $\mathbf{(-8.48e-01, -5.53e-02)}$ | |
| Shigella | $-2.02e-05$ | $4.06e-01$ | $0.00e+00$ | $3.63e-01$ | $0.00e+00$ | $1.52e-02$ | $0.00e+00$ | $3.17e-01$ |
| | $(-9.47e-03, 8.21e-01)$ | | $\mathbf{(2.84e-02, 6.99e-01)}$ | | $(-1.84e-02, 4.87e-02)$ | | $\mathbf{(4.44e-02, 5.89e-01)}$ | |
| Pseudobutyrivibrio | $-2.02e-05$ | $-6.95e-01$ | $0.00e+00$ | $-8.69e-01$ | $0.00e+00$ | $5.07e-03$ | $-1.10e-02$ | $-3.26e-01$ |
| | $(-2.00e+00, 6.11e-01)$ | | $(-2.14e+00, 4.05e-01)$ | | $(-6.14e-03, 1.63e-02)$ | | $\mathbf{(-6.50e-01, -2.09e-03)}$ | |
| Clostridioides | $-2.02e-05$ | $-5.72e-01$ | $0.00e+00$ | $-4.58e-01$ | $0.00e+00$ | $3.98e-03$ | $0.00e+00$ | $-5.52e-01$ |
| | $(-1.26e+00, 1.12e-01)$ | | $(-9.99e-01, 8.26e-02)$ | | $(-4.82e-03, 1.28e-02)$ | | $\mathbf{(-1.01e+00, -9.80e-02)}$ | |
| Pseudoclostridium | $-2.02e-05$ | $-3.79e-01$ | $0.00e+00$ | $-5.89e-01$ | $0.00e+00$ | $3.28e-03$ | $0.00e+00$ | $-3.95e-01$ |
| | $(-1.56e+00, 8.01e-01)$ | | $(-2.66e+00, 1.48e+00)$ | | $(-3.97e-03, 1.05e-02)$ | | $\mathbf{(-7.73e-01, -1.82e-02)}$ | |
| Eggerthella | $-2.02e-05$ | $-1.55e-01$ | $0.00e+00$ | $-2.00e-01$ | $0.00e+00$ | $1.20e-02$ | $-5.73e-02$ | $-2.63e-01$ |
| | $(-4.53e-01, 1.43e-01)$ | | $(-5.10e-01, 1.09e-01)$ | | $(-1.45e-02, 3.85e-02)$ | | $\mathbf{(-5.20e-01, -6.28e-03)}$ | |
| Stenotrophomonas | $-2.02e-05$ | $4.76e-01$ | $0.00e+00$ | $4.29e-01$ | $0.00e+00$ | $5.63e-03$ | $0.00e+00$ | $4.13e-01$ |
| | $(-2.71e-01, 1.22e+00)$ | | $(-1.42e-03, 8.59e-01)$ | | $(-6.81e-03, 1.81e-02)$ | | $\mathbf{(1.85e-02, 8.07e-01)}$ | |

Table S17: Point estimate and confidence interval of microbial effects on GADA at age of 19 months. The debiased estimator is denoted as $\hat{b}$. Significant confidence intervals are in bold.

| Microbiome genera | Catl-GLM | | Trans-GLM | | Constrained-GLM | | Naive Lasso | |
|---|---|---|---|---|---|---|---|---|
| | $\hat{\beta}$ | $\hat{b}$ | $\hat{\beta}$ | $\hat{b}$ | $\hat{\beta}$ | $\hat{b}$ | $\hat{\beta}$ | $\hat{b}$ |
| Streptococcus | $9.42e-06$ | $6.86e-01$ | $0.00e+00$ | $3.51e-01$ | $4.66e-01$ | $3.55e-04$ | $4.50e-02$ | $5.21e-01$ |
| | $\mathbf{(1.63e-01, 1.21e+00)}$ | | $\mathbf{(6.06e-02, 6.41e-01)}$ | | $(-1.96e-02, 2.03e-02)$ | | $\mathbf{(1.80e-01, 8.62e-01)}$ | |
| Clostridioides | $9.42e-06$ | $-9.92e-01$ | $0.00e+00$ | $-1.49e-01$ | $-3.15e-01$ | $1.44e-04$ | $0.00e+00$ | $-4.17e-01$ |
| | $\mathbf{(-1.80e+00, -1.82e-01)}$ | | $(-4.82e-01, 1.84e-01)$ | | $(-7.97e-03, 8.26e-03)$ | | $(-8.93e-01, 5.76e-02)$ | |
| Faecalibaculum | $9.42e-06$ | $5.25e-01$ | $0.00e+00$ | $3.01e-01$ | $1.30e-01$ | $1.81e-04$ | $0.00e+00$ | $5.78e-01$ |
| | $\mathbf{(7.85e-02, 9.71e-01)}$ | | $(-1.30e-02, 6.14e-01)$ | | $(-1.00e-02, 1.04e-02)$ | | $\mathbf{(1.65e-01, 9.91e-01)}$ | |
| Escherichia | $-2.22e-02$ | $-2.96e-01$ | $0.00e+00$ | $-6.07e-02$ | $0.00e+00$ | $6.16e-04$ | $0.00e+00$ | $-3.09e-01$ |
| | $\mathbf{(-5.90e-01, -1.87e-03)}$ | | $(-2.31e-01, 1.10e-01)$ | | $(-3.42e-02, 3.54e-02)$ | | $\mathbf{(-5.78e-01, -3.92e-02)}$ | |
| Pantoea | $9.42e-06$ | $1.10e+00$ | $0.00e+00$ | $3.62e-01$ | $0.00e+00$ | $1.46e-04$ | $0.00e+00$ | $4.79e-01$ |
| | $\mathbf{(9.87e-02, 2.09e+00)}$ | | $(-4.51e-02, 7.69e-01)$ | | $(-8.13e-03, 8.42e-03)$ | | $\mathbf{(1.39e-02, 9.44e-01)}$ | |
| Peptoniphilus | $9.42e-06$ | $-5.74e-01$ | $0.00e+00$ | $-2.04e-01$ | $0.00e+00$ | $1.62e-04$ | $0.00e+00$ | $-4.22e-01$ |
| | $(-1.25e+00, 9.79e-02)$ | | $(-5.27e-01, 1.18e-01)$ | | $(-9.00e-03, 9.33e-03)$ | | $\mathbf{(-8.43e-01, -1.39e-03)}$ | |
| Shigella | $9.42e-06$ | $2.57e-01$ | $0.00e+00$ | $2.66e-02$ | $0.00e+00$ | $5.68e-04$ | $0.00e+00$ | $2.96e-01$ |
| | $(-7.16e-03, 5.21e-01)$ | | $(-1.57e-01, 2.10e-01)$ | | $(-3.13e-02, 3.24e-02)$ | | $\mathbf{(5.78e-03, 5.86e-01)}$ | |

Table S18: Point estimate and confidence interval of microbial effects on GADA at age of 20 months. The debiased estimator is denoted as $\hat{b}$. Significant confidence intervals are in bold.

| Microbiome genera | Catl-GLM | | Trans-GLM | | Constrained-GLM | | Naive Lasso | |
|---|---|---|---|---|---|---|---|---|
| | $\hat{\beta}$ | $\hat{b}$ | $\hat{\beta}$ | $\hat{b}$ | $\hat{\beta}$ | $\hat{b}$ | $\hat{\beta}$ | $\hat{b}$ |
| Oscillibacter | $9.01e-06$ | $-5.93e-01$ | $0.00e+00$ | $-6.76e-01$ | $0.00e+00$ | $-8.45e-05$ | $0.00e+00$ | $-3.30e-01$ |
| | $\mathbf{(-1.18e+00, -4.68e-03)}$ | | $\mathbf{(-1.28e+00, -6.70e-02)}$ | | $(-1.74e-02, 1.72e-02)$ | | $\mathbf{(-6.49e-01, -1.12e-02)}$ | |
| Streptococcus | $9.01e-06$ | $3.79e-01$ | $8.95e-02$ | $4.87e-01$ | $0.00e+00$ | $-1.32e-04$ | $8.47e-02$ | $4.61e-01$ |
| | $(-1.06e-01, 8.65e-01)$ | | $\mathbf{(5.79e-02, 9.16e-01)}$ | | $(-2.76e-02, 2.73e-02)$ | | $\mathbf{(1.24e-01, 7.98e-01)}$ | |
| Pseudobutyrivibrio | $9.01e-06$ | $-6.31e-01$ | $0.00e+00$ | $-2.46e-01$ | $0.00e+00$ | $-6.75e-05$ | $0.00e+00$ | $-2.15e-01$ |
| | $\mathbf{(-1.16e+00, -1.01e-01)}$ | | $(-5.86e-01, 9.39e-02)$ | | $(-1.39e-02, 1.38e-02)$ | | $(-5.94e-01, 1.64e-01)$ | |
| Pseudomonas | $9.01e-06$ | $1.97e+00$ | $0.00e+00$ | $1.33e+00$ | $0.00e+00$ | $-3.57e-05$ | $0.00e+00$ | $3.55e-01$ |
| | $\mathbf{(2.09e-02, 3.91e+00)}$ | | $(-8.66e-02, 2.75e+00)$ | | $(-7.45e-03, 7.38e-03)$ | | $(-6.68e-02, 7.77e-01)$ | |
| Faecalibaculum | $9.01e-06$ | $4.07e-01$ | $0.00e+00$ | $4.14e-01$ | $0.00e+00$ | $-7.38e-05$ | $1.06e-02$ | $4.23e-01$ |
| | $(-7.86e-03, 8.23e-01)$ | | $(-1.13e-01, 9.42e-01)$ | | $(-1.48e-02, 1.47e-02)$ | | $\mathbf{(6.62e-02, 7.81e-01)}$ | |
| Gemella | $9.01e-06$ | $6.20e-01$ | $0.00e+00$ | $5.68e-01$ | $0.00e+00$ | $-7.95e-05$ | $0.00e+00$ | $4.04e-01$ |
| | $(-8.79e-02, 1.33e+00)$ | | $(-4.06e-01, 1.54e+00)$ | | $(-1.66e-02, 1.64e-02)$ | | $\mathbf{(2.04e-02, 7.89e-01)}$ | |
| Actinomyces | $9.01e-06$ | $2.82e-01$ | $0.00e+00$ | $4.55e-01$ | $0.00e+00$ | $-8.22e-05$ | $0.00e+00$ | $4.56e-01$ |
| | $(-3.92e-01, 9.55e-01)$ | | $(-3.25e-01, 1.24e+00)$ | | $(-1.72e-02, 1.70e-02)$ | | $\mathbf{(5.49e-02, 8.57e-01)}$ | |
| Sphingomonas | $9.01e-06$ | $8.33e-01$ | $0.00e+00$ | $8.29e-01$ | $0.00e+00$ | $-5.64e-05$ | $0.00e+00$ | $4.09e-01$ |
| | $(-3.08e-01, 1.97e+00)$ | | $(-5.64e-03, 1.66e+00)$ | | $(-1.17e-02, 1.16e-02)$ | | $\mathbf{(2.76e-02, 7.90e-01)}$ | |

Table S19: Point estimate and confidence interval of microbial effects on GADA at age of 21 months. The debiased estimator is denoted as $\hat{b}$. Significant confidence intervals are in bold.

| Microbiome genera | Catl-GLM | | Trans-GLM | | Constrained-GLM | | Naive Lasso | |
|---|---|---|---|---|---|---|---|---|
| | $\hat{\beta}$ | $\hat{b}$ | $\hat{\beta}$ | $\hat{b}$ | $\hat{\beta}$ | $\hat{b}$ | $\hat{\beta}$ | $\hat{b}$ |
| Pantoea | $-1.94e-05$ | $1.02e+00$ | $0.00e+00$ | $8.00e-01$ | $0.00e+00$ | $-1.74e-04$ | $0.00e+00$ | $3.72e-01$ |
| | $\mathbf{(4.11e-02, 1.99e+00)}$ | | $\mathbf{(1.00e-01, 1.50e+00)}$ | | $(-8.34e-03, 7.99e-03)$ | | $(-1.45e-01, 8.89e-01)$ | |
| Campylobacter | $-1.94e-05$ | $-5.30e-01$ | $0.00e+00$ | $-4.47e-01$ | $0.00e+00$ | $-2.53e-04$ | $0.00e+00$ | $-5.03e-01$ |
| | $\mathbf{(-1.03e+00, -2.79e-02)}$ | | $\mathbf{(-8.73e-01, -2.06e-02)}$ | | $(-1.23e-02, 1.18e-02)$ | | $\mathbf{(-9.14e-01, -9.21e-02)}$ | |
| Sphingomonas | $-1.94e-05$ | $8.64e-01$ | $0.00e+00$ | $6.87e-01$ | $0.00e+00$ | $-1.94e-04$ | $0.00e+00$ | $5.07e-01$ |
| | $(-1.28e-01, 1.86e+00)$ | | $(-8.73e-02, 1.46e+00)$ | | $(-9.27e-03, 8.88e-03)$ | | $\mathbf{(5.00e-02, 9.63e-01)}$ | |
| Brachyspira | $-1.94e-05$ | $-2.87e-01$ | $0.00e+00$ | $-2.90e+00$ | $0.00e+00$ | $-1.70e-04$ | $0.00e+00$ | $-4.70e-01$ |
| | $(-1.16e+00, 5.87e-01)$ | | $(-1.17e+01, 5.89e+00)$ | | $(-8.22e-03, 7.88e-03)$ | | $\mathbf{(-9.16e-01, -2.51e-02)}$ | |

Table S20: Point estimate and confidence interval of microbial effects on GADA at age of 22 months. The debiased estimator is denoted as $\hat{b}$. Significant confidence intervals are in bold.

| Microbiome genera | Catl-GLM | | Trans-GLM | | Constrained-GLM | | Naive Lasso | |
|---|---|---|---|---|---|---|---|---|
| | $\hat{\beta}$ | $\hat{b}$ | $\hat{\beta}$ | $\hat{b}$ | $\hat{\beta}$ | $\hat{b}$ | $\hat{\beta}$ | $\hat{b}$ |
| Lachnoclostridium | $6.12e-06$ | $-5.66e-01$ | $-9.43e-02$ | $-5.73e-01$ | $0.00e+00$ | $-5.74e-04$ | $0.00e+00$ | $-5.61e-01$ |
| | $(-1.18e+00, 4.58e-02)$ | | $\mathbf{(-1.11e+00, -3.82e-02)}$ | | $(-1.23e-02, 1.11e-02)$ | | $\mathbf{(-1.00e+00, -1.21e-01)}$ | |
| Actinomyces | $6.12e-06$ | $4.65e-01$ | $0.00e+00$ | $5.64e-01$ | $0.00e+00$ | $-5.43e-04$ | $0.00e+00$ | $4.40e-01$ |
| | $(-7.73e-02, 1.01e+00)$ | | $\mathbf{(2.31e-02, 1.10e+00)}$ | | $(-1.17e-02, 1.06e-02)$ | | $(-1.99e-02, 9.00e-01)$ | |
| Haemophilus | $-9.08e-03$ | $-2.12e-01$ | $-2.40e-02$ | $-3.80e-01$ | $0.00e+00$ | $-9.13e-04$ | $-5.40e-02$ | $-2.09e-01$ |
| | $(-4.76e-01, 5.16e-02)$ | | $\mathbf{(-7.13e-01, -4.73e-02)}$ | | $(-1.96e-02, 1.77e-02)$ | | $(-4.75e-01, 5.70e-02)$ | |
| Shigella | $-8.54e-02$ | $-3.15e-01$ | $-1.40e-01$ | $-6.10e-01$ | $0.00e+00$ | $-1.22e-03$ | $-1.33e-01$ | $-3.41e-01$ |
| | $(-6.55e-01, 2.49e-02)$ | | $\mathbf{(-1.17e+00, -5.15e-02)}$ | | $(-2.55e-02, 2.30e-02)$ | | $\mathbf{(-6.61e-01, -2.22e-02)}$ | |
| Pantoea | $6.12e-06$ | $9.89e-01$ | $0.00e+00$ | $7.51e-01$ | $0.00e+00$ | $-3.01e-04$ | $0.00e+00$ | $3.36e-01$ |
| | $(-5.40e-01, 2.52e+00)$ | | $\mathbf{(1.30e-01, 1.37e+00)}$ | | $(-6.47e-03, 5.86e-03)$ | | $(-2.38e-01, 9.09e-01)$ | |
| Pseudomonas | $6.12e-06$ | $1.91e+00$ | $0.00e+00$ | $1.50e+00$ | $0.00e+00$ | $-2.58e-04$ | $0.00e+00$ | $1.42e-01$ |
| | $(-4.33e-01, 4.26e+00)$ | | $\mathbf{(1.83e-01, 2.83e+00)}$ | | $(-5.53e-03, 5.02e-03)$ | | $(-3.70e-01, 6.53e-01)$ | |
| Campylobacter | $6.12e-06$ | $-4.84e-01$ | $-9.34e-02$ | $-5.15e-01$ | $0.00e+00$ | $-4.75e-04$ | $0.00e+00$ | $-5.15e-01$ |
| | $(-9.79e-01, 1.09e-02)$ | | $\mathbf{(-9.94e-01, -3.61e-02)}$ | | $(-1.02e-02, 9.21e-03)$ | | $\mathbf{(-9.52e-01, -7.72e-02)}$ | |
| Collinsella | $1.03e-01$ | $1.76e-01$ | $4.20e-02$ | $1.72e-01$ | $0.00e+00$ | $8.27e-04$ | $1.03e-01$ | $2.10e-01$ |
| | $(-4.48e-02, 3.98e-01)$ | | $(-4.37e-02, 3.88e-01)$ | | $(-2.97e-02, 3.14e-02)$ | | $\mathbf{(2.28e-02, 3.97e-01)}$ | |
| Desulfovibrio | $6.12e-06$ | $-3.93e-01$ | $0.00e+00$ | $-3.82e-01$ | $0.00e+00$ | $-3.89e-04$ | $0.00e+00$ | $-4.81e-01$ |
| | $(-1.25e+00, 4.60e-01)$ | | $(-9.50e-01, 1.86e-01)$ | | $(-8.33e-03, 7.55e-03)$ | | $\mathbf{(-9.49e-01, -1.37e-02)}$ | |
| Brachyspira | $6.12e-06$ | $-2.94e-01$ | $0.00e+00$ | $-1.22e+00$ | $0.00e+00$ | $-2.94e-04$ | $0.00e+00$ | $-5.35e-01$ |
| | $(-1.10e+00, 5.17e-01)$ | | $(-3.98e+00, 1.54e+00)$ | | $(-6.31e-03, 5.72e-03)$ | | $\mathbf{(-1.02e+00, -4.57e-02)}$ | |

Table S21: Point estimate and confidence interval of microbial effects on GADA at age of 23 months. The debiased estimator is denoted as $\hat{b}$. Significant confidence intervals are in bold.

| Microbiome genera | Catl-GLM | | Trans-GLM | | Constrained-GLM | | Naive Lasso | |
|---|---|---|---|---|---|---|---|---|
| | $\hat{\beta}$ | $\hat{b}$ | $\hat{\beta}$ | $\hat{b}$ | $\hat{\beta}$ | $\hat{b}$ | $\hat{\beta}$ | $\hat{b}$ |
| Lachnoclostridium | $-1.42e-05$ | $-4.69e-01$ | $0.00e+00$ | $-4.55e-01$ | $0.00e+00$ | $-3.65e-04$ | $0.00e+00$ | $-4.59e-01$ |
| | $(-1.01e+00, 7.58e-02)$ | | $\mathbf{(-9.09e-01, -1.36e-03)}$ | | $(-1.15e-02, 1.07e-02)$ | | $(-9.33e-01, 1.44e-02)$ | |
| Lysinibacillus | $-1.42e-05$ | $1.94e+00$ | $0.00e+00$ | $1.65e+00$ | $0.00e+00$ | $-2.13e-04$ | $0.00e+00$ | $3.64e-01$ |
| | $(-1.41e-01, 4.02e+00)$ | | $\mathbf{(1.01e-01, 3.20e+00)}$ | | $(-6.70e-03, 6.27e-03)$ | | $(-1.79e-01, 9.06e-01)$ | |
| Anaerobutyricum | $-1.42e-05$ | $4.25e-01$ | $0.00e+00$ | $5.65e-01$ | $0.00e+00$ | $-4.96e-04$ | $0.00e+00$ | $4.51e-01$ |
| | $(-1.54e-01, 1.00e+00)$ | | $(-1.16e-01, 1.25e+00)$ | | $(-1.57e-02, 1.47e-02)$ | | $\mathbf{(3.54e-02, 8.67e-01)}$ | |
| Lachnoanaerobaculum | $-1.42e-05$ | $-4.71e-01$ | $0.00e+00$ | $-5.66e-01$ | $0.00e+00$ | $-3.08e-04$ | $0.00e+00$ | $-5.52e-01$ |
| | $(-1.15e+00, 2.07e-01)$ | | $(-1.19e+00, 5.94e-02)$ | | $(-9.65e-03, 9.04e-03)$ | | $\mathbf{(-1.06e+00, -4.06e-02)}$ | |
| Mogibacterium | $-1.42e-05$ | $-5.22e-01$ | $0.00e+00$ | $-4.77e-01$ | $0.00e+00$ | $-3.60e-04$ | $0.00e+00$ | $-6.48e-01$ |
| | $(-1.16e+00, 1.17e-01)$ | | $(-9.69e-01, 1.46e-02)$ | | $(-1.14e-02, 1.06e-02)$ | | $\mathbf{(-1.13e+00, -1.68e-01)}$ | |
| Planococcus | $-1.42e-05$ | $-5.71e-01$ | $0.00e+00$ | $-8.06e-01$ | $0.00e+00$ | $-1.66e-04$ | $0.00e+00$ | $-6.00e-01$ |
| | $(-1.70e+00, 5.62e-01)$ | | $(-1.99e+00, 3.78e-01)$ | | $(-5.24e-03, 4.91e-03)$ | | $\mathbf{(-1.17e+00, -3.38e-02)}$ | |
| Actinomyces | $-1.42e-05$ | $4.50e-01$ | $0.00e+00$ | $4.35e-01$ | $0.00e+00$ | $-4.13e-04$ | $0.00e+00$ | $5.32e-01$ |
| | $(-4.13e-01, 1.31e+00)$ | | $(-1.28e-01, 9.98e-01)$ | | $(-1.29e-02, 1.21e-02)$ | | $\mathbf{(1.27e-02, 1.05e+00)}$ | |
| Stenotrophomonas | $-1.42e-05$ | $5.05e-01$ | $0.00e+00$ | $3.90e-01$ | $0.00e+00$ | $-3.33e-04$ | $0.00e+00$ | $6.05e-01$ |
| | $(-2.37e-01, 1.25e+00)$ | | $(-2.18e-03, 7.81e-01)$ | | $(-1.06e-02, 9.94e-03)$ | | $\mathbf{(4.57e-02, 1.16e+00)}$ | |
| Desulfovibrio | $-1.42e-05$ | $-4.23e-01$ | $0.00e+00$ | $-4.03e-01$ | $0.00e+00$ | $-2.72e-04$ | $0.00e+00$ | $-5.54e-01$ |
| | $(-1.12e+00, 2.74e-01)$ | | $(-9.37e-01, 1.31e-01)$ | | $(-8.53e-03, 7.98e-03)$ | | $\mathbf{(-1.06e+00, -4.38e-02)}$ | |

Table S22: Point estimate and confidence interval of microbial effects on GADA at age of 24 months. The debiased estimator is denoted as $\hat{b}$. Significant confidence intervals are in bold.

| Microbiome genera | Catl-GLM | | Trans-GLM | | Constrained-GLM | | Naive Lasso | |
|---|---|---|---|---|---|---|---|---|
| | $\hat{\beta}$ | $\hat{b}$ | $\hat{\beta}$ | $\hat{b}$ | $\hat{\beta}$ | $\hat{b}$ | $\hat{\beta}$ | $\hat{b}$ |
| Lachnoclostridium | $-1.80e-02$ | $-6.90e-01$ | $0.00e+00$ | $-7.64e-01$ | $-5.15e-02$ | $2.63e-04$ | $-5.10e-03$ | $-5.28e-01$ |
| | $\mathbf{(-1.30e+00, -8.36e-02)}$ | | $\mathbf{(-1.38e+00, -1.52e-01)}$ | | $(-1.28e-02, 1.34e-02)$ | | $\mathbf{(-9.44e-01, -1.11e-01)}$ | |
| Lysinibacillus | $-6.80e-05$ | $1.24e+00$ | $0.00e+00$ | $2.19e+00$ | $1.08e-01$ | $1.43e-04$ | $0.00e+00$ | $1.74e-01$ |
| | $(-1.41e-01, 2.62e+00)$ | | $\mathbf{(4.83e-01, 3.91e+00)}$ | | $(-6.96e-03, 7.24e-03)$ | | $(-2.86e-01, 6.35e-01)$ | |
| Acidaminococcus | $-6.99e-02$ | $-6.06e-01$ | $-4.46e-02$ | $-9.56e-01$ | $-1.19e-01$ | $2.92e-04$ | $0.00e+00$ | $-4.70e-01$ |
| | $(-1.57e+00, 3.53e-01)$ | | $\mathbf{(-1.63e+00, -2.79e-01)}$ | | $(-1.40e-02, 1.46e-02)$ | | $\mathbf{(-8.46e-01, -9.48e-02)}$ | |
| Citrobacter | $-6.80e-05$ | $3.94e-01$ | $0.00e+00$ | $3.07e-01$ | $2.44e-02$ | $5.55e-04$ | $0.00e+00$ | $2.49e-01$ |
| | $(-3.19e-02, 8.19e-01)$ | | $\mathbf{(4.24e-03, 6.10e-01)}$ | | $(-2.67e-02, 2.78e-02)$ | | $(-3.72e-02, 5.36e-01)$ | |
| Lachnoanaerobaculum | $-6.80e-05$ | $-4.24e-01$ | $0.00e+00$ | $-5.22e-01$ | $-9.98e-02$ | $2.22e-04$ | $0.00e+00$ | $-4.37e-01$ |
| | $(-1.20e+00, 3.48e-01)$ | | $(-1.15e+00, 1.05e-01)$ | | $(-1.08e-02, 1.13e-02)$ | | $\mathbf{(-8.57e-01, -1.61e-02)}$ | |
| Anaerotignum | $-6.80e-05$ | $-4.38e-01$ | $0.00e+00$ | $-2.99e-01$ | $-7.21e-02$ | $2.05e-04$ | $0.00e+00$ | $-4.44e-01$ |
| | $(-1.17e+00, 2.97e-01)$ | | $(-2.24e+00, 1.64e+00)$ | | $(-9.94e-03, 1.03e-02)$ | | $\mathbf{(-8.68e-01, -2.09e-02)}$ | |
| Flavonifractor | $-6.80e-05$ | $-5.45e-02$ | $0.00e+00$ | $-1.06e-01$ | $0.00e+00$ | $4.13e-04$ | $0.00e+00$ | $-3.14e-01$ |
| | $(-4.78e-01, 3.69e-01)$ | | $(-4.23e-01, 2.11e-01)$ | | $(-2.00e-02, 2.08e-02)$ | | $\mathbf{(-6.26e-01, -8.19e-04)}$ | |
| Mogibacterium | $-6.80e-05$ | $-5.15e-01$ | $0.00e+00$ | $-4.21e-01$ | $-2.06e-01$ | $2.29e-04$ | $0.00e+00$ | $-5.06e-01$ |
| | $(-1.11e+00, 7.74e-02)$ | | $(-9.08e-01, 6.59e-02)$ | | $(-1.11e-02, 1.15e-02)$ | | $\mathbf{(-9.34e-01, -7.94e-02)}$ | |

Table S23: Point estimate and confidence interval of microbial effects on GADA at age of 25 months. The debiased estimator is denoted as $\hat{b}$. Significant confidence intervals are in bold.

| Microbiome genera | Catl-GLM | | Trans-GLM | | Constrained-GLM | | Naive Lasso | |
|---|---|---|---|---|---|---|---|---|
| | $\hat{\beta}$ | $\hat{b}$ | $\hat{\beta}$ | $\hat{b}$ | $\hat{\beta}$ | $\hat{b}$ | $\hat{\beta}$ | $\hat{b}$ |
| Lachnoanaerobaculum | $-3.14e-05$ | $-6.97e-01$ | $0.00e+00$ | $-5.05e-01$ | $-4.15e-02$ | $2.51e-04$ | $0.00e+00$ | $-6.94e-01$ |
| | $\mathbf{(-1.27e+00, -1.22e-01)}$ | | $\mathbf{(-9.16e-01, -9.31e-02)}$ | | $(-9.86e-03, 1.04e-02)$ | | $\mathbf{(-1.28e+00, -1.08e-01)}$ | |
| Clostridium | $-3.14e-05$ | $1.57e+00$ | $0.00e+00$ | $1.21e+00$ | $4.15e-02$ | $1.68e-04$ | $0.00e+00$ | $7.47e-01$ |
| | $\mathbf{(2.77e-01, 2.85e+00)}$ | | $\mathbf{(2.02e-01, 2.21e+00)}$ | | $(-6.64e-03, 6.98e-03)$ | | $\mathbf{(6.64e-02, 1.43e+00)}$ | |
| Collinsella | $8.28e-02$ | $1.82e-01$ | $0.00e+00$ | $2.09e-01$ | $0.00e+00$ | $5.18e-03$ | $1.34e-01$ | $2.29e-01$ |
| | $(-2.49e-02, 3.88e-01)$ | | $\mathbf{(2.07e-02, 3.97e-01)}$ | | $(-2.55e-02, 3.58e-02)$ | | $\mathbf{(1.65e-02, 4.41e-01)}$ | |
| Desulfovibrio | $-3.14e-05$ | $-6.34e-01$ | $0.00e+00$ | $-7.28e-01$ | $-1.38e-01$ | $2.05e-04$ | $0.00e+00$ | $-5.57e-01$ |
| | $(-1.55e+00, 2.87e-01)$ | | $\mathbf{(-1.40e+00, -5.72e-02)}$ | | $(-8.01e-03, 8.42e-03)$ | | $(-1.19e+00, 7.38e-02)$ | |
| Mogibacterium | $-3.14e-05$ | $-6.07e-01$ | $0.00e+00$ | $-4.80e-01$ | $-8.21e-01$ | $1.95e-04$ | $0.00e+00$ | $-9.08e-01$ |
| | $(-1.26e+00, 4.31e-02)$ | | $(-1.01e+00, 5.38e-02)$ | | $(-7.63e-03, 8.02e-03)$ | | $\mathbf{(-1.52e+00, -2.95e-01)}$ | |
| Peptoniphilus | $-3.14e-05$ | $8.20e-01$ | $0.00e+00$ | $5.95e-01$ | $8.21e-01$ | $1.63e-04$ | $0.00e+00$ | $7.22e-01$ |
| | $(-2.02e-01, 1.84e+00)$ | | $(-3.40e-03, 1.19e+00)$ | | $(-6.41e-03, 6.74e-03)$ | | $\mathbf{(7.02e-02, 1.37e+00)}$ | |
| Calothrix | $-3.14e-05$ | $5.98e-01$ | $0.00e+00$ | $6.92e-01$ | $0.00e+00$ | $1.21e-04$ | $0.00e+00$ | $8.58e-01$ |
| | $(-3.48e-01, 1.54e+00)$ | | $(-1.15e-01, 1.50e+00)$ | | $(-4.75e-03, 4.99e-03)$ | | $\mathbf{(7.51e-02, 1.64e+00)}$ | |
| Stenotrophomonas | $-3.14e-05$ | $4.11e-01$ | $0.00e+00$ | $3.48e-01$ | $0.00e+00$ | $2.21e-04$ | $0.00e+00$ | $7.10e-01$ |
| | $(-4.21e-01, 1.24e+00)$ | | $(-7.45e-02, 7.71e-01)$ | | $(-8.73e-03, 9.17e-03)$ | | $\mathbf{(1.45e-02, 1.41e+00)}$ | |
| Agrobacterium | $-3.14e-05$ | $4.49e-01$ | $0.00e+00$ | $8.72e-01$ | $1.38e-01$ | $1.47e-04$ | $0.00e+00$ | $7.40e-01$ |
| | $(-4.53e-01, 1.35e+00)$ | | $(-6.25e-01, 2.37e+00)$ | | $(-5.87e-03, 6.16e-03)$ | | $\mathbf{(3.35e-02, 1.45e+00)}$ | |
| Capnocytophaga | $-3.14e-05$ | $7.96e-01$ | $0.00e+00$ | $9.24e-01$ | $0.00e+00$ | $1.52e-04$ | $0.00e+00$ | $8.13e-01$ |
| | $(-7.47e-01, 2.34e+00)$ | | $(-4.50e-01, 2.30e+00)$ | | $(-5.98e-03, 6.28e-03)$ | | $\mathbf{(3.08e-02, 1.60e+00)}$ | |

Table S24: Point estimate and confidence interval of microbial effects on GADA at age of 26 months. The debiased estimator is denoted as $\hat{b}$. Significant confidence intervals are in bold.

| Microbiome genera | Catl-GLM | | Trans-GLM | | Constrained-GLM | | Naive Lasso | |
|---|---|---|---|---|---|---|---|---|
| | $\hat{\beta}$ | $\hat{b}$ | $\hat{\beta}$ | $\hat{b}$ | $\hat{\beta}$ | $\hat{b}$ | $\hat{\beta}$ | $\hat{b}$ |
| Lachnoanaerobaculum | $-1.30e-05$ | $-7.54e-01$ | $0.00e+00$ | $-1.04e+00$ | $-3.59e-02$ | $-1.47e-04$ | $0.00e+00$ | $-4.09e-01$ |
| | $\mathbf{(-1.38e+00, -1.29e-01)}$ | | $\mathbf{(-1.78e+00, -3.01e-01)}$ | | $(-7.66e-03, 7.37e-03)$ | | $(-8.87e-01, 6.89e-02)$ | |
| Finegoldia | $-1.30e-05$ | $-6.95e-01$ | $0.00e+00$ | $-1.02e+00$ | $-4.91e-02$ | $-1.42e-04$ | $0.00e+00$ | $-5.99e-01$ |
| | $\mathbf{(-1.38e+00, -8.70e-03)}$ | | $\mathbf{(-1.84e+00, -2.03e-01)}$ | | $(-7.39e-03, 7.11e-03)$ | | $\mathbf{(-1.11e+00, -8.69e-02)}$ | |
| Gordonibacter | $-8.29e-02$ | $-4.80e-01$ | $0.00e+00$ | $-4.87e-01$ | $-1.16e-02$ | $-2.28e-04$ | $-2.74e-02$ | $-4.54e-01$ |
| | $\mathbf{(-9.51e-01, -7.60e-03)}$ | | $\mathbf{(-9.58e-01, -1.66e-02)}$ | | $(-1.19e-02, 1.14e-02)$ | | $\mathbf{(-8.49e-01, -5.79e-02)}$ | |
| Haemophilus | $4.98e-02$ | $2.90e-01$ | $5.78e-02$ | $4.00e-01$ | $2.83e-02$ | $-2.67e-04$ | $1.07e-01$ | $3.68e-01$ |
| | $(-4.15e-02, 6.21e-01)$ | | $\mathbf{(7.59e-02, 7.24e-01)}$ | | $(-1.39e-02, 1.34e-02)$ | | $\mathbf{(5.77e-02, 6.78e-01)}$ | |
| Mycobacterium | $-1.30e-05$ | $8.94e-01$ | $0.00e+00$ | $6.54e-01$ | $3.48e-03$ | $-9.49e-05$ | $0.00e+00$ | $6.86e-01$ |
| | $(-2.13e-01, 2.00e+00)$ | | $(-7.02e-02, 1.38e+00)$ | | $(-5.03e-03, 4.84e-03)$ | | $\mathbf{(2.96e-02, 1.34e+00)}$ | |
| Stenotrophomonas | $-1.30e-05$ | $5.91e-01$ | $0.00e+00$ | $2.15e-01$ | $3.50e-02$ | $-1.29e-04$ | $0.00e+00$ | $7.68e-01$ |
| | $(-2.96e-01, 1.48e+00)$ | | $(-4.29e-01, 8.59e-01)$ | | $(-6.75e-03, 6.50e-03)$ | | $\mathbf{(1.43e-01, 1.39e+00)}$ | |

Table S25: Point estimate and confidence interval of microbial effects on GADA at age of 27 months. The debiased estimator is denoted as $\hat{b}$. Significant confidence intervals are in bold.

| Microbiome genera | Catl-GLM | | Trans-GLM | | Constrained-GLM | | Naive Lasso | |
|---|---|---|---|---|---|---|---|---|
| | $\hat{\beta}$ | $\hat{b}$ | $\hat{\beta}$ | $\hat{b}$ | $\hat{\beta}$ | $\hat{b}$ | $\hat{\beta}$ | $\hat{b}$ |
| Yersinia | $-2.32e-05$ | $1.07e+00$ | $0.00e+00$ | $6.29e-01$ | $0.00e+00$ | $-5.26e-05$ | $0.00e+00$ | $4.02e-01$ |
| | $(-1.58e-01, 2.29e+00)$ | | $\mathbf{(1.24e-03, 1.26e+00)}$ | | $(-4.44e-03, 4.34e-03)$ | | $(-2.20e-01, 1.02e+00)$ | |
| Desulfovibrio | $-2.32e-05$ | $-1.39e+00$ | $0.00e+00$ | $-1.05e+00$ | $0.00e+00$ | $-5.06e-05$ | $0.00e+00$ | $-5.89e-01$ |
| | $\mathbf{(-2.38e+00, -3.99e-01)}$ | | $\mathbf{(-1.79e+00, -3.11e-01)}$ | | $(-4.30e-03, 4.20e-03)$ | | $\mathbf{(-1.09e+00, -8.54e-02)}$ | |
| Gordonibacter | $-6.47e-02$ | $-5.30e-01$ | $-1.75e-01$ | $-4.93e-01$ | $0.00e+00$ | $-1.14e-04$ | $-8.25e-02$ | $-4.63e-01$ |
| | $\mathbf{(-1.04e+00, -1.78e-02)}$ | | $(-9.90e-01, 4.13e-03)$ | | $(-9.46e-03, 9.23e-03)$ | | $\mathbf{(-8.43e-01, -8.31e-02)}$ | |
| Ethanoligenens | $-2.32e-05$ | $-5.62e-01$ | $0.00e+00$ | $-8.50e-01$ | $0.00e+00$ | $-6.20e-05$ | $0.00e+00$ | $-4.57e-01$ |
| | $(-1.64e+00, 5.20e-01)$ | | $(-2.33e+00, 6.33e-01)$ | | $(-5.17e-03, 5.05e-03)$ | | $\mathbf{(-8.69e-01, -4.42e-02)}$ | |
| Intestinimonas | $-2.32e-05$ | $-4.75e-01$ | $-2.00e-02$ | $-5.77e-01$ | $0.00e+00$ | $-1.01e-04$ | $0.00e+00$ | $-3.91e-01$ |
| | $(-1.00e+00, 5.35e-02)$ | | $(-1.16e+00, 8.57e-03)$ | | $(-8.44e-03, 8.24e-03)$ | | $\mathbf{(-7.62e-01, -2.06e-02)}$ | |

Table S26: Point estimate and confidence interval of microbial effects on GADA at age of 28 months. The debiased estimator is denoted as $\hat{b}$. Significant confidence intervals are in bold.

| Microbiome genera | Catl-GLM | | Trans-GLM | | Constrained-GLM | | Naive Lasso | |
|---|---|---|---|---|---|---|---|---|
| | $\hat{\beta}$ | $\hat{b}$ | $\hat{\beta}$ | $\hat{b}$ | $\hat{\beta}$ | $\hat{b}$ | $\hat{\beta}$ | $\hat{b}$ |
| Streptococcus | $-5.05e-05$ | $5.36e-01$ | $0.00e+00$ | $5.08e-01$ | $0.00e+00$ | $1.10e-04$ | $3.54e-02$ | $3.60e-01$ |
| | $(-1.91e-03, 1.07e+00)$ | | $\mathbf{(2.47e-02, 9.91e-01)}$ | | $(-9.93e-03, 1.01e-02)$ | | $(-4.42e-02, 7.65e-01)$ | |
| Collinsella | $9.22e-02$ | $1.90e-01$ | $0.00e+00$ | $2.14e-01$ | $0.00e+00$ | $2.32e-03$ | $1.48e-01$ | $2.00e-01$ |
| | $(-5.54e-02, 4.35e-01)$ | | $\mathbf{(2.06e-02, 4.07e-01)}$ | | $(-1.67e-02, 2.14e-02)$ | | $(-7.88e-03, 4.09e-01)$ | |
| Veillonella | $1.66e-01$ | $3.72e-01$ | $0.00e+00$ | $3.31e-01$ | $0.00e+00$ | $1.69e-04$ | $4.19e-02$ | $2.21e-01$ |
| | $\mathbf{(7.51e-02, 6.70e-01)}$ | | $(-1.76e-01, 8.38e-01)$ | | $(-1.61e-02, 1.65e-02)$ | | $(-5.05e-02, 4.92e-01)$ | |
| Mycobacterium | $-5.05e-05$ | $1.32e+00$ | $0.00e+00$ | $6.70e-01$ | $0.00e+00$ | $4.55e-05$ | $0.00e+00$ | $2.75e-01$ |
| | $\mathbf{(1.51e-02, 2.63e+00)}$ | | $(-1.67e-01, 1.51e+00)$ | | $(-4.01e-03, 4.10e-03)$ | | $(-3.58e-01, 9.09e-01)$ | |
| Synechococcus | $-5.05e-05$ | $1.64e+00$ | $0.00e+00$ | $8.21e-01$ | $0.00e+00$ | $3.30e-05$ | $0.00e+00$ | $1.74e-01$ |
| | $\mathbf{(1.66e-01, 3.11e+00)}$ | | $(-1.29e-01, 1.77e+00)$ | | $(-2.81e-03, 2.87e-03)$ | | $(-3.91e-01, 7.40e-01)$ | |
| Pseudoclostridium | $-5.05e-05$ | $-8.49e-01$ | $0.00e+00$ | $-7.17e-01$ | $0.00e+00$ | $4.00e-05$ | $0.00e+00$ | $-5.73e-01$ |
| | $(-1.98e+00, 2.85e-01)$ | | $(-1.52e+00, 8.06e-02)$ | | $(-3.46e-03, 3.54e-03)$ | | $\mathbf{(-1.06e+00, -8.40e-02)}$ | |

Table S27: Point estimate and confidence interval of microbial effects on GADA at age of 29 months. The debiased estimator is denoted as $\hat{b}$. Significant confidence intervals are in bold.

| Microbiome genera | Catl-GLM | | Trans-GLM | | Constrained-GLM | | Naive Lasso | |
|---|---|---|---|---|---|---|---|---|
| | $\hat{\beta}$ | $\hat{b}$ | $\hat{\beta}$ | $\hat{b}$ | $\hat{\beta}$ | $\hat{b}$ | $\hat{\beta}$ | $\hat{b}$ |
| Arthrobacter | $-5.35e-05$ | $-6.95e-01$ | $0.00e+00$ | $-2.18e+00$ | $0.00e+00$ | $2.28e-04$ | $0.00e+00$ | $-5.01e-01$ |
| | $(-3.18e+00, 1.79e+00)$ | | $\mathbf{(-4.35e+00, -7.55e-03)}$ | | $(-2.32e-03, 2.78e-03)$ | | $(-1.17e+00, 1.70e-01)$ | |
| Collinsella | $6.16e-02$ | $2.04e-01$ | $0.00e+00$ | $2.08e-01$ | $0.00e+00$ | $1.64e-03$ | $8.30e-02$ | $1.94e-01$ |
| | $(-8.23e-03, 4.17e-01)$ | | $\mathbf{(8.09e-03, 4.09e-01)}$ | | $(-1.65e-02, 1.98e-02)$ | | $(-2.48e-02, 4.12e-01)$ | |
| Synechococcus | $-5.35e-05$ | $1.38e+00$ | $0.00e+00$ | $7.64e-01$ | $0.00e+00$ | $2.43e-04$ | $0.00e+00$ | $3.34e-01$ |
| | $\mathbf{(1.81e-03, 2.75e+00)}$ | | $\mathbf{(1.48e-01, 1.38e+00)}$ | | $(-2.46e-03, 2.94e-03)$ | | $(-2.72e-01, 9.40e-01)$ | |
| Pseudomonas | $-5.35e-05$ | $2.55e+00$ | $0.00e+00$ | $1.17e+00$ | $0.00e+00$ | $2.36e-04$ | $0.00e+00$ | $1.20e-01$ |
| | $\mathbf{(8.50e-02, 5.01e+00)}$ | | $\mathbf{(1.92e-01, 2.15e+00)}$ | | $(-2.41e-03, 2.88e-03)$ | | $(-4.91e-01, 7.31e-01)$ | |
| Mycobacterium | $-5.35e-05$ | $1.53e+00$ | $0.00e+00$ | $6.36e-01$ | $0.00e+00$ | $3.54e-04$ | $0.00e+00$ | $4.81e-01$ |
| | $\mathbf{(1.25e-01, 2.93e+00)}$ | | $(-5.78e-02, 1.33e+00)$ | | $(-3.58e-03, 4.29e-03)$ | | $(-1.84e-01, 1.15e+00)$ | |
| Cellulosilyticum | $-5.35e-05$ | $-9.88e-01$ | $0.00e+00$ | $-8.04e-01$ | $0.00e+00$ | $3.63e-04$ | $0.00e+00$ | $-6.20e-01$ |
| | $(-2.80e+00, 8.21e-01)$ | | $(-2.69e+00, 1.09e+00)$ | | $(-3.71e-03, 4.44e-03)$ | | $\mathbf{(-1.13e+00, -1.10e-01)}$ | |
| Eubacterium | $-5.35e-05$ | $-1.53e-01$ | $0.00e+00$ | $-2.54e-01$ | $0.00e+00$ | $5.50e-04$ | $0.00e+00$ | $-4.66e-01$ |
| | $(-7.46e-01, 4.40e-01)$ | | $(-7.88e-01, 2.80e-01)$ | | $(-5.56e-03, 6.66e-03)$ | | $\mathbf{(-9.17e-01, -1.52e-02)}$ | |
| Mogibacterium | $-5.35e-05$ | $-5.27e-01$ | $0.00e+00$ | $-5.55e-01$ | $0.00e+00$ | $4.49e-04$ | $0.00e+00$ | $-7.14e-01$ |
| | $(-1.24e+00, 1.83e-01)$ | | $(-1.18e+00, 6.52e-02)$ | | $(-4.60e-03, 5.50e-03)$ | | $\mathbf{(-1.21e+00, -2.18e-01)}$ | |
| Longibaculum | $-2.35e-02$ | $-4.91e-01$ | $0.00e+00$ | $-5.75e-01$ | $0.00e+00$ | $5.69e-04$ | $-7.92e-02$ | $-5.18e-01$ |
| | $(-1.36e+00, 3.77e-01)$ | | $(-1.27e+00, 1.18e-01)$ | | $(-5.82e-03, 6.96e-03)$ | | $\mathbf{(-9.57e-01, -8.00e-02)}$ | |
| Intestinibaculum | $-5.35e-05$ | $2.11e-01$ | $0.00e+00$ | $-2.52e-03$ | $0.00e+00$ | $3.63e-04$ | $0.00e+00$ | $-6.18e-01$ |
| | $(-1.28e+00, 1.70e+00)$ | | $(-1.34e+00, 1.33e+00)$ | | $(-3.73e-03, 4.45e-03)$ | | $\mathbf{(-1.21e+00, -2.11e-02)}$ | |
| Erysipelothrix | $-5.35e-05$ | $-1.21e+00$ | $0.00e+00$ | $-1.01e+00$ | $0.00e+00$ | $3.62e-04$ | $0.00e+00$ | $-5.80e-01$ |
| | $(-2.67e+00, 2.51e-01)$ | | $(-2.54e+00, 5.26e-01)$ | | $(-3.67e-03, 4.39e-03)$ | | $\mathbf{(-1.13e+00, -2.81e-02)}$ | |
| Gordonibacter | $-5.35e-05$ | $-5.08e-01$ | $0.00e+00$ | $-4.27e-01$ | $0.00e+00$ | $7.89e-04$ | $-3.94e-02$ | $-4.45e-01$ |
| | $(-1.27e+00, 2.53e-01)$ | | $(-1.07e+00, 2.19e-01)$ | | $(-8.00e-03, 9.58e-03)$ | | $\mathbf{(-8.67e-01, -2.28e-02)}$ | |

Table S28: Point estimate and confidence interval of microbial effects on GADA at age of 30 months. The debiased estimator is denoted as $\hat{b}$. Significant confidence intervals are in bold.

| Microbiome genera | Catl-GLM | | Trans-GLM | | Constrained-GLM | | Naive Lasso | |
|---|---|---|---|---|---|---|---|---|
| | $\hat{\beta}$ | $\hat{b}$ | $\hat{\beta}$ | $\hat{b}$ | $\hat{\beta}$ | $\hat{b}$ | $\hat{\beta}$ | $\hat{b}$ |
| Eubacterium | $-3.12e-03$ | $-4.14e-01$ | $-1.86e-01$ | $-7.95e-01$ | $0.00e+00$ | $1.80e-04$ | $-7.72e-02$ | $-6.06e-01$ |
| | $(-9.79e-01, 1.51e-01)$ | | $\mathbf{(-1.47e+00, -1.23e-01)}$ | | $(-5.74e-03, 6.10e-03)$ | | $\mathbf{(-1.06e+00, -1.51e-01)}$ | |
| Desulfitobacterium | $-8.51e-05$ | $-4.78e-01$ | $0.00e+00$ | $-9.36e-01$ | $0.00e+00$ | $7.20e-05$ | $0.00e+00$ | $-2.94e-01$ |
| | $(-1.54e+00, 5.84e-01)$ | | $\mathbf{(-1.85e+00, -1.77e-02)}$ | | $(-2.25e-03, 2.39e-03)$ | | $(-8.57e-01, 2.69e-01)$ | |
| Staphylococcus | $-8.51e-05$ | $1.03e+00$ | $0.00e+00$ | $1.58e+00$ | $0.00e+00$ | $1.15e-04$ | $0.00e+00$ | $2.82e-02$ |
| | $(-5.94e-01, 2.66e+00)$ | | $\mathbf{(9.47e-02, 3.07e+00)}$ | | $(-3.58e-03, 3.81e-03)$ | | $(-6.43e-01, 7.00e-01)$ | |
| Arthrobacter | $-8.51e-05$ | $-1.19e+00$ | $0.00e+00$ | $-5.30e+00$ | $0.00e+00$ | $8.85e-05$ | $0.00e+00$ | $-4.99e-01$ |
| | $(-3.09e+00, 7.03e-01)$ | | $\mathbf{(-9.53e+00, -1.06e+00)}$ | | $(-2.76e-03, 2.94e-03)$ | | $(-1.13e+00, 1.27e-01)$ | |
| Mycobacterium | $-8.51e-05$ | $1.21e+00$ | $0.00e+00$ | $1.55e+00$ | $0.00e+00$ | $1.17e-04$ | $0.00e+00$ | $1.87e-01$ |
| | $(-1.16e-01, 2.54e+00)$ | | $\mathbf{(2.35e-01, 2.86e+00)}$ | | $(-3.68e-03, 3.91e-03)$ | | $(-4.26e-01, 8.00e-01)$ | |
| Mycolicibacterium | $-8.51e-05$ | $-1.27e+00$ | $0.00e+00$ | $-2.14e+00$ | $0.00e+00$ | $1.26e-04$ | $0.00e+00$ | $-2.49e-01$ |
| | $(-3.98e+00, 1.44e+00)$ | | $\mathbf{(-4.23e+00, -4.53e-02)}$ | | $(-3.90e-03, 4.16e-03)$ | | $(-8.03e-01, 3.05e-01)$ | |
| Nocardia | $-8.51e-05$ | $-8.81e-01$ | $0.00e+00$ | $-1.35e+00$ | $0.00e+00$ | $1.10e-04$ | $0.00e+00$ | $-4.63e-01$ |
| | $(-2.08e+00, 3.21e-01)$ | | $\mathbf{(-2.40e+00, -2.92e-01)}$ | | $(-3.47e-03, 3.69e-03)$ | | $(-1.04e+00, 1.10e-01)$ | |
| Gordonibacter | $-7.33e-02$ | $-5.71e-01$ | $-1.24e-01$ | $-1.14e+00$ | $0.00e+00$ | $2.81e-04$ | $-8.69e-02$ | $-4.77e-01$ |
| | $(-1.23e+00, 8.37e-02)$ | | $\mathbf{(-2.00e+00, -2.85e-01)}$ | | $(-9.06e-03, 9.63e-03)$ | | $\mathbf{(-8.66e-01, -8.83e-02)}$ | |
| Collinsella | $4.69e-02$ | $2.26e-01$ | $7.28e-02$ | $3.07e-01$ | $0.00e+00$ | $5.29e-04$ | $1.09e-01$ | $2.37e-01$ |
| | $(-4.27e-02, 4.96e-01)$ | | $\mathbf{(2.73e-03, 6.11e-01)}$ | | $(-1.65e-02, 1.76e-02)$ | | $\mathbf{(1.85e-02, 4.56e-01)}$ | |
| Synechococcus | $-8.51e-05$ | $9.18e-01$ | $0.00e+00$ | $1.33e+00$ | $0.00e+00$ | $8.44e-05$ | $0.00e+00$ | $9.58e-02$ |
| | $(-4.80e-01, 2.32e+00)$ | | $\mathbf{(5.00e-01, 2.16e+00)}$ | | $(-2.62e-03, 2.78e-03)$ | | $(-4.74e-01, 6.66e-01)$ | |
| Citrobacter | $-8.51e-05$ | $2.61e-01$ | $2.23e-01$ | $7.93e-01$ | $0.00e+00$ | $3.08e-04$ | $1.63e-01$ | $5.46e-01$ |
| | $(-2.49e-01, 7.71e-01)$ | | $\mathbf{(2.34e-01, 1.35e+00)}$ | | $(-9.75e-03, 1.04e-02)$ | | $\mathbf{(1.43e-01, 9.49e-01)}$ | |
| Paracoccus | $-8.51e-05$ | $-1.60e+00$ | $0.00e+00$ | $-2.06e+00$ | $0.00e+00$ | $1.10e-04$ | $0.00e+00$ | $-4.27e-01$ |
| | $\mathbf{(-2.93e+00, -2.62e-01)}$ | | $\mathbf{(-3.16e+00, -9.73e-01)}$ | | $(-3.42e-03, 3.64e-03)$ | | $(-9.41e-01, 8.62e-02)$ | |
| Hymenobacter | $-8.51e-05$ | $-8.20e-01$ | $0.00e+00$ | $-2.92e+00$ | $0.00e+00$ | $1.51e-04$ | $0.00e+00$ | $-1.84e-01$ |
| | $(-1.91e+00, 2.74e-01)$ | | $\mathbf{(-5.56e+00, -2.75e-01)}$ | | $(-4.73e-03, 5.04e-03)$ | | $(-6.23e-01, 2.56e-01)$ | |
| Skunavirus | $1.27e-01$ | $3.09e-01$ | $1.41e-01$ | $3.30e-01$ | $0.00e+00$ | $3.33e-02$ | $1.92e-01$ | $2.88e-01$ |
| | $\mathbf{(8.03e-02, 5.37e-01)}$ | | $\mathbf{(6.24e-02, 5.97e-01)}$ | | $\mathbf{(1.25e-02, 5.42e-02)}$ | | $\mathbf{(1.07e-01, 4.69e-01)}$ | |
| Mogibacterium | $-8.51e-05$ | $-3.12e-01$ | $0.00e+00$ | $-1.04e+00$ | $0.00e+00$ | $1.48e-04$ | $0.00e+00$ | $-5.21e-01$ |
| | $(-1.09e+00, 4.71e-01)$ | | $(-2.13e+00, 4.73e-02)$ | | $(-4.67e-03, 4.96e-03)$ | | $\mathbf{(-1.01e+00, -3.50e-02)}$ | |
| Schaalia | $-8.51e-05$ | $-1.66e-01$ | $0.00e+00$ | $-7.00e-01$ | $0.00e+00$ | $2.63e-04$ | $0.00e+00$ | $-4.74e-01$ |
| | $(-7.20e-01, 3.87e-01)$ | | $(-1.44e+00, 4.40e-02)$ | | $(-8.17e-03, 8.69e-03)$ | | $\mathbf{(-9.30e-01, -1.74e-02)}$ | |
| Akkermansia | $-8.51e-05$ | $-6.48e-02$ | $0.00e+00$ | $-1.63e-01$ | $0.00e+00$ | $-3.07e-02$ | $-2.40e-02$ | $-9.11e-02$ |
| | $(-3.88e-01, 2.58e-01)$ | | $(-4.44e-01, 1.19e-01)$ | | $\mathbf{(-4.90e-02, -1.24e-02)}$ | | $(-2.87e-01, 1.05e-01)$ | |

Table S29: Point estimate and confidence interval of microbial effects on GADA at age of 31 months. The debiased estimator is denoted as $\hat{b}$. Significant confidence intervals are in bold.

| Microbiome genera | Catl-GLM | | Trans-GLM | | Constrained-GLM | | Naive Lasso | |
|---|---|---|---|---|---|---|---|---|
| | $\hat{\beta}$ | $\hat{b}$ | $\hat{\beta}$ | $\hat{b}$ | $\hat{\beta}$ | $\hat{b}$ | $\hat{\beta}$ | $\hat{b}$ |
| Dysosmobacter | $-8.82e-05$ | $-6.58e-01$ | $0.00e+00$ | $-9.85e-01$ | $-3.10e-01$ | $2.26e-04$ | $0.00e+00$ | $-5.12e-01$ |
| | $(-1.41e+00, 9.74e-02)$ | | $\boldsymbol{(-1.61e+00, -3.59e-01)}$ | | $(-7.70e-03, 8.15e-03)$ | | $\boldsymbol{(-9.50e-01, -7.33e-02)}$ | |
| Longibaculum | $-8.82e-05$ | $-5.03e-01$ | $0.00e+00$ | $-1.03e+00$ | $0.00e+00$ | $2.05e-04$ | $0.00e+00$ | $-2.34e-01$ |
| | $(-1.16e+00, 1.51e-01)$ | | $\boldsymbol{(-1.90e+00, -1.74e-01)}$ | | $(-6.95e-03, 7.36e-03)$ | | $(-7.08e-01, 2.40e-01)$ | |
| Megamonas | $-8.82e-05$ | $5.68e-01$ | $0.00e+00$ | $1.03e+00$ | $0.00e+00$ | $3.32e-04$ | $0.00e+00$ | $3.46e-01$ |
| | $\boldsymbol{(1.03e-01, 1.03e+00)}$ | | $\boldsymbol{(3.47e-01, 1.71e+00)}$ | | $(-1.14e-02, 1.20e-02)$ | | $(-4.02e-03, 6.96e-01)$ | |
| Collinsella | $1.54e-01$ | $3.92e-01$ | $1.59e-01$ | $4.06e-01$ | $3.25e-01$ | $1.79e-02$ | $2.52e-01$ | $3.53e-01$ |
| | $\boldsymbol{(1.55e-01, 6.30e-01)}$ | | $\boldsymbol{(1.27e-01, 6.85e-01)}$ | | $(-2.49e-03, 3.83e-02)$ | | $\boldsymbol{(1.28e-01, 5.78e-01)}$ | |
| Spiroplasma | $-8.82e-05$ | $-7.01e-01$ | $0.00e+00$ | $-2.21e+00$ | $0.00e+00$ | $1.51e-04$ | $0.00e+00$ | $-1.66e-01$ |
| | $(-2.16e+00, 7.58e-01)$ | | $\boldsymbol{(-4.14e+00, -2.77e-01)}$ | | $(-5.16e-03, 5.46e-03)$ | | $(-7.77e-01, 4.45e-01)$ | |
| Deinococcus | $-8.82e-05$ | $2.03e+00$ | $0.00e+00$ | $1.51e+00$ | $0.00e+00$ | $1.44e-04$ | $0.00e+00$ | $1.63e-01$ |
| | $\boldsymbol{(4.42e-01, 3.62e+00)}$ | | $\boldsymbol{(5.26e-01, 2.50e+00)}$ | | $(-4.94e-03, 5.23e-03)$ | | $(-3.18e-01, 6.44e-01)$ | |
| Citrobacter | $-8.82e-05$ | $2.91e-01$ | $0.00e+00$ | $5.25e-01$ | $0.00e+00$ | $4.31e-04$ | $0.00e+00$ | $2.93e-01$ |
| | $(-1.29e-01, 7.12e-01)$ | | $\boldsymbol{(5.77e-02, 9.92e-01)}$ | | $(-1.45e-02, 1.54e-02)$ | | $(-4.14e-02, 6.27e-01)$ | |
| Escherichia | $-5.35e-04$ | $-1.99e-01$ | $0.00e+00$ | $-6.41e-01$ | $0.00e+00$ | $-1.67e-02$ | $0.00e+00$ | $-2.78e-01$ |
| | $(-5.48e-01, 1.51e-01)$ | | $\boldsymbol{(-1.21e+00, -7.36e-02)}$ | | $(-3.92e-02, 5.85e-03)$ | | $(-5.94e-01, 3.87e-02)$ | |
| Pseudomonas | $-8.82e-05$ | $7.16e-01$ | $0.00e+00$ | $1.31e+00$ | $0.00e+00$ | $8.33e-05$ | $0.00e+00$ | $5.49e-02$ |
| | $(-1.36e+00, 2.79e+00)$ | | $\boldsymbol{(1.03e-01, 2.52e+00)}$ | | $(-2.83e-03, 3.00e-03)$ | | $(-5.53e-01, 6.63e-01)$ | |
| Sphingobium | $-8.82e-05$ | $1.52e+00$ | $0.00e+00$ | $2.63e+00$ | $0.00e+00$ | $1.56e-04$ | $0.00e+00$ | $4.71e-01$ |
| | $(-8.65e-02, 3.13e+00)$ | | $\boldsymbol{(6.54e-01, 4.61e+00)}$ | | $(-5.33e-03, 5.64e-03)$ | | $(-1.26e-01, 1.07e+00)$ | |
| Barnesiella | $-1.46e-02$ | $2.73e-03$ | $0.00e+00$ | $-7.97e-01$ | $0.00e+00$ | $4.19e-04$ | $0.00e+00$ | $-2.09e-01$ |
| | $(-7.27e-01, 7.33e-01)$ | | $\boldsymbol{(-1.47e+00, -1.25e-01)}$ | | $(-1.43e-02, 1.51e-02)$ | | $(-5.43e-01, 1.25e-01)$ | |
| Skunavirus | $1.50e-02$ | $2.18e-01$ | $1.65e-02$ | $3.52e-01$ | $0.00e+00$ | $7.60e-04$ | $1.09e-01$ | $1.64e-01$ |
| | $\boldsymbol{(1.35e-02, 4.22e-01)}$ | | $\boldsymbol{(1.16e-01, 5.88e-01)}$ | | $(-2.60e-02, 2.75e-02)$ | | $(-1.49e-02, 3.43e-01)$ | |
| Rothia | $-8.82e-05$ | $4.43e-01$ | $0.00e+00$ | $6.16e-01$ | $0.00e+00$ | $3.11e-04$ | $0.00e+00$ | $6.37e-01$ |
| | $(-2.59e-02, 9.11e-01)$ | | $(-2.52e-01, 1.48e+00)$ | | $(-1.08e-02, 1.14e-02)$ | | $\boldsymbol{(1.48e-01, 1.13e+00)}$ | |
| Parolsenella | $-8.82e-05$ | $1.99e-01$ | $0.00e+00$ | $1.36e-01$ | $0.00e+00$ | $2.88e-04$ | $0.00e+00$ | $4.43e-01$ |
| | $(-8.15e-01, 1.21e+00)$ | | $(-5.98e-01, 8.71e-01)$ | | $(-9.86e-03, 1.04e-02)$ | | $\boldsymbol{(2.92e-02, 8.56e-01)}$ | |

Table S30: Point estimate and confidence interval of microbial effects on GADA at age of 32 months. The debiased estimator is denoted as $\hat{b}$. Significant confidence intervals are in bold.

| Microbiome genera | Catl-GLM | | Trans-GLM | | Constrained-GLM | | Naive Lasso | |
|---|---|---|---|---|---|---|---|---|
| | $\hat{\beta}$ | $\hat{b}$ | $\hat{\beta}$ | $\hat{b}$ | $\hat{\beta}$ | $\hat{b}$ | $\hat{\beta}$ | $\hat{b}$ |
| Dysosmobacter | $-6.05e-05$ | $-6.54e-01$ | $0.00e+00$ | $-6.81e-01$ | $0.00e+00$ | $4.49e-05$ | $0.00e+00$ | $-6.22e-01$ |
| | $(-1.35e+00, 3.88e-02)$ | | $\boldsymbol{(-1.27e+00, -9.08e-02)}$ | | $(-4.58e-03, 4.67e-03)$ | | $\boldsymbol{(-1.16e+00, -8.59e-02)}$ | |
| Parolsenella | $-6.05e-05$ | $5.36e-01$ | $0.00e+00$ | $4.59e-01$ | $0.00e+00$ | $6.83e-05$ | $0.00e+00$ | $5.30e-01$ |
| | $(-1.37e-01, 1.21e+00)$ | | $\boldsymbol{(1.58e-02, 9.02e-01)}$ | | $(-6.40e-03, 6.53e-03)$ | | $\boldsymbol{(3.53e-02, 1.02e+00)}$ | |
| Collinsella | $1.57e-01$ | $3.60e-01$ | $0.00e+00$ | $2.56e-01$ | $0.00e+00$ | $4.21e-03$ | $2.98e-01$ | $2.88e-01$ |
| | $\boldsymbol{(8.79e-02, 6.33e-01)}$ | | $\boldsymbol{(2.59e-02, 4.86e-01)}$ | | $(-7.26e-03, 1.57e-02)$ | | $\boldsymbol{(1.86e-02, 5.57e-01)}$ | |
| Escherichia | $-8.26e-02$ | $-2.87e-01$ | $0.00e+00$ | $-4.08e-01$ | $0.00e+00$ | $-3.97e-03$ | $-1.34e-01$ | $-3.60e-01$ |
| | $(-6.43e-01, 6.98e-02)$ | | $\boldsymbol{(-8.05e-01, -1.03e-02)}$ | | $(-1.65e-02, 8.60e-03)$ | | $(-7.35e-01, 1.49e-02)$ | |
| Sphingobium | $-6.05e-05$ | $1.41e+00$ | $0.00e+00$ | $1.01e+00$ | $0.00e+00$ | $3.52e-05$ | $0.00e+00$ | $6.89e-01$ |
| | $\boldsymbol{(2.41e-01, 2.58e+00)}$ | | $\boldsymbol{(1.11e-01, 1.90e+00)}$ | | $(-3.27e-03, 3.34e-03)$ | | $(-5.41e-02, 1.43e+00)$ | |
| Barnesiella | $-1.05e-01$ | $-4.82e-01$ | $0.00e+00$ | $-5.28e-01$ | $0.00e+00$ | $8.78e-05$ | $-4.88e-02$ | $-5.23e-01$ |
| | $\boldsymbol{(-8.99e-01, -6.42e-02)}$ | | $\boldsymbol{(-9.57e-01, -9.78e-02)}$ | | $(-8.20e-03, 8.37e-03)$ | | $\boldsymbol{(-9.35e-01, -1.11e-01)}$ | |
| Pseudobutyrivibrio | $-6.05e-05$ | $-1.77e+00$ | $0.00e+00$ | $-6.96e-01$ | $0.00e+00$ | $3.58e-05$ | $-5.51e-02$ | $-6.78e-01$ |
| | $(-3.98e+00, 4.47e-01)$ | | $(-2.08e+00, 6.89e-01)$ | | $(-3.37e-03, 3.45e-03)$ | | $\boldsymbol{(-1.23e+00, -1.23e-01)}$ | |
| Cellulosilyticum | $-6.05e-05$ | $-7.41e-01$ | $0.00e+00$ | $-8.28e-01$ | $0.00e+00$ | $3.19e-05$ | $-1.10e-01$ | $-6.94e-01$ |
| | $(-1.94e+00, 4.59e-01)$ | | $(-2.09e+00, 4.32e-01)$ | | $(-2.98e-03, 3.05e-03)$ | | $\boldsymbol{(-1.35e+00, -4.34e-02)}$ | |
| Thermoanaerobacterium | $-6.05e-05$ | $-2.59e-01$ | $0.00e+00$ | $-7.08e-01$ | $0.00e+00$ | $2.40e-05$ | $0.00e+00$ | $-7.10e-01$ |
| | $(-1.31e+00, 7.89e-01)$ | | $(-1.86e+00, 4.39e-01)$ | | $(-2.19e-03, 2.24e-03)$ | | $\boldsymbol{(-1.39e+00, -3.39e-02)}$ | |
| Nostoc | $-6.05e-05$ | $-1.38e+00$ | $0.00e+00$ | $-4.61e-01$ | $0.00e+00$ | $2.14e-05$ | $0.00e+00$ | $-1.07e+00$ |
| | $(-3.96e+00, 1.19e+00)$ | | $(-1.66e+00, 7.34e-01)$ | | $(-2.07e-03, 2.12e-03)$ | | $\boldsymbol{(-1.94e+00, -1.94e-01)}$ | |
| Serratia | $-6.05e-05$ | $-4.99e-01$ | $0.00e+00$ | $-5.70e-01$ | $0.00e+00$ | $1.79e-05$ | $0.00e+00$ | $-1.02e+00$ |
| | $(-1.93e+00, 9.34e-01)$ | | $(-1.37e+00, 2.29e-01)$ | | $(-1.84e-03, 1.88e-03)$ | | $\boldsymbol{(-1.96e+00, -6.65e-02)}$ | |
| Xanthomonas | $-6.05e-05$ | $-1.02e+00$ | $0.00e+00$ | $-4.66e-01$ | $0.00e+00$ | $2.43e-05$ | $0.00e+00$ | $-7.17e-01$ |
| | $(-2.50e+00, 4.52e-01)$ | | $(-1.20e+00, 2.71e-01)$ | | $(-2.25e-03, 2.30e-03)$ | | $\boldsymbol{(-1.43e+00, -8.04e-03)}$ | |

Table S31: Point estimate and confidence interval of microbial effects on GADA at age of 33 months. The debiased estimator is denoted as $\hat{b}$. Significant confidence intervals are in bold.

| Microbiome genera | Catl-GLM | | Trans-GLM | | Constrained-GLM | | Naive Lasso | |
|---|---|---|---|---|---|---|---|---|
| | $\hat{\beta}$ | $\hat{b}$ | $\hat{\beta}$ | $\hat{b}$ | $\hat{\beta}$ | $\hat{b}$ | $\hat{\beta}$ | $\hat{b}$ |
| Anaerobutyricum | $-8.25e-05$ | $4.29e-01$ | $0.00e+00$ | $1.19e+00$ | $0.00e+00$ | $-1.05e-05$ | $0.00e+00$ | $4.11e-01$ |
| | $(-1.93e-01, 1.05e+00)$ | | $\mathbf{(3.25e-01, 2.05e+00)}$ | | $(-4.41e-03, 4.39e-03)$ | | $(-2.05e-01, 1.03e+00)$ | |
| Hungatella | $-8.25e-05$ | $-4.76e-01$ | $0.00e+00$ | $-8.84e-01$ | $-1.45e-01$ | $-7.78e-06$ | $0.00e+00$ | $-7.38e-01$ |
| | $(-1.20e+00, 2.48e-01)$ | | $\mathbf{(-1.74e+00, -2.50e-02)}$ | | $(-2.97e-03, 2.95e-03)$ | | $(-1.52e+00, 4.42e-02)$ | |
| Dysosmobacter | $-8.25e-05$ | $-9.73e-01$ | $0.00e+00$ | $-1.54e+00$ | $0.00e+00$ | $-1.03e-05$ | $0.00e+00$ | $-7.06e-01$ |
| | $\mathbf{(-1.85e+00, -9.89e-02)}$ | | $\mathbf{(-2.42e+00, -6.54e-01)}$ | | $(-4.01e-03, 3.99e-03)$ | | $\mathbf{(-1.35e+00, -5.86e-02)}$ | |
| Leuconostoc | $-8.25e-05$ | $8.21e-01$ | $0.00e+00$ | $1.34e+00$ | $0.00e+00$ | $-8.75e-06$ | $0.00e+00$ | $5.51e-01$ |
| | $(-2.82e-01, 1.92e+00)$ | | $\mathbf{(2.27e-01, 2.45e+00)}$ | | $(-3.36e-03, 3.34e-03)$ | | $(-3.77e-01, 1.48e+00)$ | |
| Micromonospora | $-8.25e-05$ | $-1.53e+00$ | $0.00e+00$ | $-8.73e+00$ | $0.00e+00$ | $-5.89e-06$ | $0.00e+00$ | $-2.71e-01$ |
| | $(-3.47e+00, 4.17e-01)$ | | $\mathbf{(-1.43e+01, -3.13e+00)}$ | | $(-2.33e-03, 2.32e-03)$ | | $(-1.05e+00, 5.10e-01)$ | |
| Adlercreutzia | $-5.80e-03$ | $-1.42e-01$ | $0.00e+00$ | $-5.42e-01$ | $0.00e+00$ | $-1.94e-05$ | $0.00e+00$ | $-2.46e-01$ |
| | $(-5.12e-01, 2.28e-01)$ | | $\mathbf{(-1.06e+00, -2.11e-02)}$ | | $(-7.09e-03, 7.05e-03)$ | | $(-6.40e-01, 1.47e-01)$ | |
| Parolsenella | $-8.25e-05$ | $6.26e-01$ | $0.00e+00$ | $1.37e+00$ | $0.00e+00$ | $-1.37e-05$ | $0.00e+00$ | $6.21e-01$ |
| | $\mathbf{(5.45e-02, 1.20e+00)}$ | | $\mathbf{(5.28e-01, 2.20e+00)}$ | | $(-5.49e-03, 5.46e-03)$ | | $\mathbf{(3.03e-02, 1.21e+00)}$ | |
| Collinsella | $1.26e-01$ | $3.81e-01$ | $1.17e-01$ | $5.73e-01$ | $1.00e+00$ | $2.20e-03$ | $2.10e-01$ | $3.43e-01$ |
| | $\mathbf{(8.79e-02, 6.74e-01)}$ | | $\mathbf{(1.82e-01, 9.64e-01)}$ | | $(-8.11e-03, 1.25e-02)$ | | $\mathbf{(2.79e-02, 6.59e-01)}$ | |
| Escherichia | $-3.32e-02$ | $-3.64e-01$ | $-5.91e-03$ | $-1.25e+00$ | $0.00e+00$ | $-2.91e-05$ | $-1.00e-02$ | $-4.62e-01$ |
| | $(-8.16e-01, 8.87e-02)$ | | $\mathbf{(-2.09e+00, -4.12e-01)}$ | | $(-1.03e-02, 1.02e-02)$ | | $\mathbf{(-9.10e-01, -1.39e-02)}$ | |
| Shigella | $-8.25e-05$ | $3.03e-01$ | $0.00e+00$ | $9.94e-01$ | $0.00e+00$ | $-2.23e-05$ | $0.00e+00$ | $4.58e-01$ |
| | $(-1.22e-01, 7.28e-01)$ | | $\mathbf{(1.73e-01, 1.81e+00)}$ | | $(-8.74e-03, 8.69e-03)$ | | $(-7.23e-02, 9.88e-01)$ | |
| Serratia | $-8.25e-05$ | $-9.96e-01$ | $0.00e+00$ | $-2.22e+00$ | $0.00e+00$ | $-3.56e-06$ | $0.00e+00$ | $-1.15e+00$ |
| | $(-2.43e+00, 4.36e-01)$ | | $\mathbf{(-3.92e+00, -5.27e-01)}$ | | $(-1.71e-03, 1.70e-03)$ | | $\mathbf{(-2.17e+00, -1.21e-01)}$ | |
| Shewanella | $-8.25e-05$ | $-6.44e-01$ | $0.00e+00$ | $-2.31e+00$ | $0.00e+00$ | $-2.32e-06$ | $0.00e+00$ | $-6.30e-01$ |
| | $(-2.38e+00, 1.09e+00)$ | | $\mathbf{(-4.45e+00, -1.80e-01)}$ | | $(-9.57e-04, 9.52e-04)$ | | $(-1.55e+00, 2.88e-01)$ | |
| Sphingobium | $-8.25e-05$ | $1.25e+00$ | $0.00e+00$ | $3.15e+00$ | $0.00e+00$ | $-7.16e-06$ | $0.00e+00$ | $8.46e-01$ |
| | $\mathbf{(1.20e-01, 2.39e+00)}$ | | $\mathbf{(1.22e+00, 5.08e+00)}$ | | $(-2.95e-03, 2.93e-03)$ | | $(-8.06e-03, 1.70e+00)$ | |
| Barnesiella | $-5.87e-02$ | $-4.16e-01$ | $0.00e+00$ | $-1.53e+00$ | $0.00e+00$ | $-1.87e-05$ | $0.00e+00$ | $-5.81e-01$ |
| | $\mathbf{(-8.28e-01, -3.94e-03)}$ | | $\mathbf{(-2.36e+00, -6.89e-01)}$ | | $(-7.43e-03, 7.40e-03)$ | | $\mathbf{(-1.07e+00, -9.67e-02)}$ | |
| Skunavirus | $3.92e-03$ | $2.05e-01$ | $1.90e-02$ | $3.98e-01$ | $0.00e+00$ | $-4.13e-05$ | $4.98e-02$ | $1.29e-01$ |
| | $(-3.81e-02, 4.48e-01)$ | | $\mathbf{(8.34e-02, 7.12e-01)}$ | | $(-1.35e-02, 1.34e-02)$ | | $(-1.02e-01, 3.61e-01)$ | |
| Herbinix | $-8.25e-05$ | $-1.24e+00$ | $0.00e+00$ | $-3.49e+00$ | $0.00e+00$ | $-6.17e-06$ | $0.00e+00$ | $-7.41e-01$ |
| | $(-3.15e+00, 6.78e-01)$ | | $(-7.04e+00, 5.32e-02)$ | | $(-2.45e-03, 2.44e-03)$ | | $\mathbf{(-1.48e+00, -4.84e-03)}$ | |
| Mucilaginibacter | $-8.25e-05$ | $-3.98e-01$ | $0.00e+00$ | $-2.22e+00$ | $0.00e+00$ | $-3.66e-06$ | $0.00e+00$ | $-9.10e-01$ |
| | $(-1.58e+00, 7.81e-01)$ | | $(-4.76e+00, 3.17e-01)$ | | $(-1.45e-03, 1.44e-03)$ | | $\mathbf{(-1.78e+00, -4.52e-02)}$ | |

Table S32: Point estimate and confidence interval of microbial effects on GADA at age of 34 months. The debiased estimator is denoted as $\hat{b}$. Significant confidence intervals are in bold.

| Microbiome genera | Catl-GLM | | Trans-GLM | | Constrained-GLM | | Naive Lasso | |
|---|---|---|---|---|---|---|---|---|
| | $\hat{\beta}$ | $\hat{b}$ | $\hat{\beta}$ | $\hat{b}$ | $\hat{\beta}$ | $\hat{b}$ | $\hat{\beta}$ | $\hat{b}$ |
| Intestinimonas | $-3.62e-02$ | $-6.02e-01$ | $-8.41e-02$ | $-6.53e-01$ | $-3.38e-01$ | $3.05e-02$ | $-2.00e-01$ | $-3.86e-01$ |
| | $(-1.27e+00, 6.15e-02)$ | | $\mathbf{(-1.25e+00, -5.28e-02)}$ | | $(-4.40e-02, 1.05e-01)$ | | $(-8.11e-01, 3.83e-02)$ | |
| Phascolarctobacterium | $-6.77e-02$ | $-3.72e-01$ | $-1.21e-01$ | $-4.69e-01$ | $-3.35e-01$ | $4.70e-02$ | $-1.11e-01$ | $-3.36e-01$ |
| | $(-8.17e-01, 7.26e-02)$ | | $\mathbf{(-9.21e-01, -1.61e-02)}$ | | $(-5.07e-02, 1.45e-01)$ | | $(-6.94e-01, 2.11e-02)$ | |
| Collinsella | $2.19e-01$ | $3.22e-01$ | $2.12e-01$ | $3.17e-01$ | $7.19e-01$ | $9.01e-02$ | $3.64e-01$ | $2.95e-01$ |
| | $(-4.20e-03, 6.47e-01)$ | | $\mathbf{(1.24e-02, 6.22e-01)}$ | | $(-5.82e-02, 2.38e-01)$ | | $\mathbf{(1.50e-02, 5.75e-01)}$ | |
| Escherichia | $-6.27e-02$ | $-2.79e-01$ | $-3.77e-02$ | $-3.34e-01$ | $-4.64e-02$ | $7.51e-02$ | $-2.15e-01$ | $-2.75e-01$ |
| | $(-6.21e-01, 6.26e-02)$ | | $\mathbf{(-6.58e-01, -1.02e-02)}$ | | $(-6.84e-02, 2.19e-01)$ | | $(-5.71e-01, 2.10e-02)$ | |
| Paracoccus | $-3.59e-05$ | $-1.28e+00$ | $0.00e+00$ | $-1.45e+00$ | $0.00e+00$ | $1.45e-02$ | $0.00e+00$ | $-4.29e-01$ |
| | $(-3.05e+00, 4.88e-01)$ | | $\mathbf{(-2.90e+00, -6.14e-04)}$ | | $(-1.65e-02, 4.55e-02)$ | | $(-9.96e-01, 1.37e-01)$ | |
| Parolsenella | $-3.59e-05$ | $1.87e-01$ | $0.00e+00$ | $4.73e-01$ | $2.81e-01$ | $4.88e-02$ | $0.00e+00$ | $5.64e-01$ |
| | $(-8.12e-01, 1.19e+00)$ | | $(-8.94e-02, 1.04e+00)$ | | $(-2.06e-02, 1.18e-01)$ | | $\mathbf{(6.06e-02, 1.07e+00)}$ | |
| Barnesiella | $-5.45e-02$ | $-4.56e-01$ | $0.00e+00$ | $-1.04e+00$ | $0.00e+00$ | $5.37e-02$ | $-8.76e-02$ | $-3.86e-01$ |
| | $(-9.27e-01, 1.54e-02)$ | | $(-2.11e+00, 2.70e-02)$ | | $(-5.53e-02, 1.63e-01)$ | | $\mathbf{(-7.60e-01, -1.11e-02)}$ | |
| Mucilaginibacter | $-3.59e-05$ | $-3.08e-01$ | $0.00e+00$ | $-5.73e-01$ | $0.00e+00$ | $1.08e-02$ | $0.00e+00$ | $-7.40e-01$ |
| | $(-1.52e+00, 9.01e-01)$ | | $(-1.91e+00, 7.61e-01)$ | | $(-8.80e-03, 3.04e-02)$ | | $\mathbf{(-1.45e+00, -2.71e-02)}$ | |

Table S33: Point estimate and confidence interval of microbial effects on GADA at age of 35 months. The debiased estimator is denoted as $\hat{b}$. Significant confidence intervals are in bold.

| Microbiome genera | Catl-GLM | | Trans-GLM | | Constrained-GLM | | Naive Lasso | |
|---|---|---|---|---|---|---|---|---|
| | $\hat{\beta}$ | $\hat{b}$ | $\hat{\beta}$ | $\hat{b}$ | $\hat{\beta}$ | $\hat{b}$ | $\hat{\beta}$ | $\hat{b}$ |
| Collinsella | $1.52e-01$ | $4.01e-01$ | $2.13e-01$ | $3.58e-01$ | $0.00e+00$ | $3.03e+00$ | $4.65e-01$ | $4.10e-01$ |
| | $\mathbf{(7.84e-02, 7.24e-01)}$ | | $\mathbf{(4.73e-02, 6.69e-01)}$ | | $(-5.26e+00, 1.13e+01)$ | | $\mathbf{(7.59e-02, 7.44e-01)}$ | |
| Rhodococcus | $-1.05e-04$ | $2.36e+00$ | $0.00e+00$ | $1.61e+00$ | $0.00e+00$ | $7.61e-01$ | $0.00e+00$ | $8.45e-01$ |
| | $\mathbf{(6.73e-02, 4.66e+00)}$ | | $(-6.24e-01, 3.84e+00)$ | | $(-9.77e-01, 2.50e+00)$ | | $\mathbf{(1.59e-02, 1.67e+00)}$ | |
| Sphingobium | $-1.05e-04$ | $1.23e+00$ | $0.00e+00$ | $6.98e-01$ | $0.00e+00$ | $1.08e+00$ | $0.00e+00$ | $9.19e-01$ |
| | $\mathbf{(1.41e-01, 2.33e+00)}$ | | $(-4.26e-02, 1.44e+00)$ | | $(-1.65e+00, 3.81e+00)$ | | $\mathbf{(3.20e-02, 1.81e+00)}$ | |
| Hungatella | $-1.05e-04$ | $-5.90e-01$ | $-3.51e-01$ | $-7.80e-01$ | $0.00e+00$ | $6.93e-01$ | $-1.78e-01$ | $-9.09e-01$ |
| | $(-1.49e+00, 3.13e-01)$ | | $(-1.59e+00, 3.40e-02)$ | | $(-1.73e+00, 3.12e+00)$ | | $\mathbf{(-1.69e+00, -1.25e-01)}$ | |
| Mogibacterium | $-1.05e-04$ | $-3.99e-01$ | $0.00e+00$ | $-9.26e-01$ | $0.00e+00$ | $7.11e-01$ | $0.00e+00$ | $-7.54e-01$ |
| | $(-1.45e+00, 6.48e-01)$ | | $(-3.11e+00, 1.26e+00)$ | | $(-1.54e+00, 2.96e+00)$ | | $\mathbf{(-1.48e+00, -2.81e-02)}$ | |
| Erysipelothrix | $-1.05e-04$ | $-1.38e+00$ | $0.00e+00$ | $-3.43e-01$ | $0.00e+00$ | $6.33e-01$ | $0.00e+00$ | $-1.06e+00$ |
| | $(-3.69e+00, 9.27e-01)$ | | $(-4.74e+00, 4.05e+00)$ | | $(-1.34e+00, 2.61e+00)$ | | $\mathbf{(-1.98e+00, -1.37e-01)}$ | |
| Planococcus | $-1.05e-04$ | $-6.37e-01$ | $0.00e+00$ | $-2.12e-01$ | $0.00e+00$ | $3.84e-01$ | $0.00e+00$ | $-1.04e+00$ |
| | $(-3.43e+00, 2.16e+00)$ | | $(-1.33e+00, 9.11e-01)$ | | $(-7.71e-01, 1.54e+00)$ | | $\mathbf{(-1.94e+00, -1.36e-01)}$ | |
| Parolsenella | $-1.05e-04$ | $1.99e-01$ | $1.19e-01$ | $4.71e-01$ | $0.00e+00$ | $1.52e+00$ | $3.24e-02$ | $7.02e-01$ |
| | $(-6.15e-01, 1.01e+00)$ | | $(-1.33e-01, 1.08e+00)$ | | $(-2.54e+00, 5.59e+00)$ | | $\mathbf{(2.74e-02, 1.38e+00)}$ | |
| Morganella | $-1.05e-04$ | $-4.73e-01$ | $-7.31e-02$ | $-5.38e-01$ | $0.00e+00$ | $1.34e+00$ | $0.00e+00$ | $-6.67e-01$ |
| | $(-1.09e+00, 1.44e-01)$ | | $(-1.13e+00, 5.89e-02)$ | | $(-2.65e+00, 5.33e+00)$ | | $\mathbf{(-1.31e+00, -2.96e-02)}$ | |
